# A novel quadruplex-triplex hybrid structure in a codeine aptamer defines an uncharted pseudo-G-quadruplex scaffold

**DOI:** 10.64898/2026.12.08.772168

**Authors:** Yoanes Maria Vianney, Emily Hoi Pui Chao, Philip E. Johnson, José C. Martins

## Abstract

DNA can adopt diverse folds beyond the canonical double helix, yet nucleic-acid structures are often described using simplified structural categories. Aptamers provide an opportunity to explore this diversity, although their optimization commonly relies on secondary-structure prediction, while three-dimensional structures remain rare. Here, we combine NMR-guided sequence optimization with structural and thermodynamic characterization to investigate the non-canonical folding of the codeine aptamer CBA1 and uncover a previously unrecognized DNA architecture. NMR fingerprinting distinguished binding-competent from non-competent structural states and revealed cation-dependent structural organization. Characterization of aptamer derivatives reveals how sequence modifications alter binding energetics, and comparison of codeine with the closely related ligand morphine provides insight into selectivity. The optimized aptamer forms a quadruplex-triplex hybrid architecture that binds codeine at the interface of the two domains. The tetrahelical domain adopts a (3+1) hybrid-like topology. Unlike G-quadruplexes with three stacked G-tetrads, the tetrad core consists of two G-tetrads and a lower ‘direct’ G⋅C⋅G⋅C quartet, defining a pseudo-three-layered tetrad core, termed a pseudo-G-quadruplex. Independent characterization of a minimal engineered sequence demonstrates that the pseudo-G-quadruplex can form as an autonomous fold. These findings expand the structural diversity of DNA and highlight the need to look beyond established frameworks for classifying DNA secondary structures.

**Graphical abstract:** 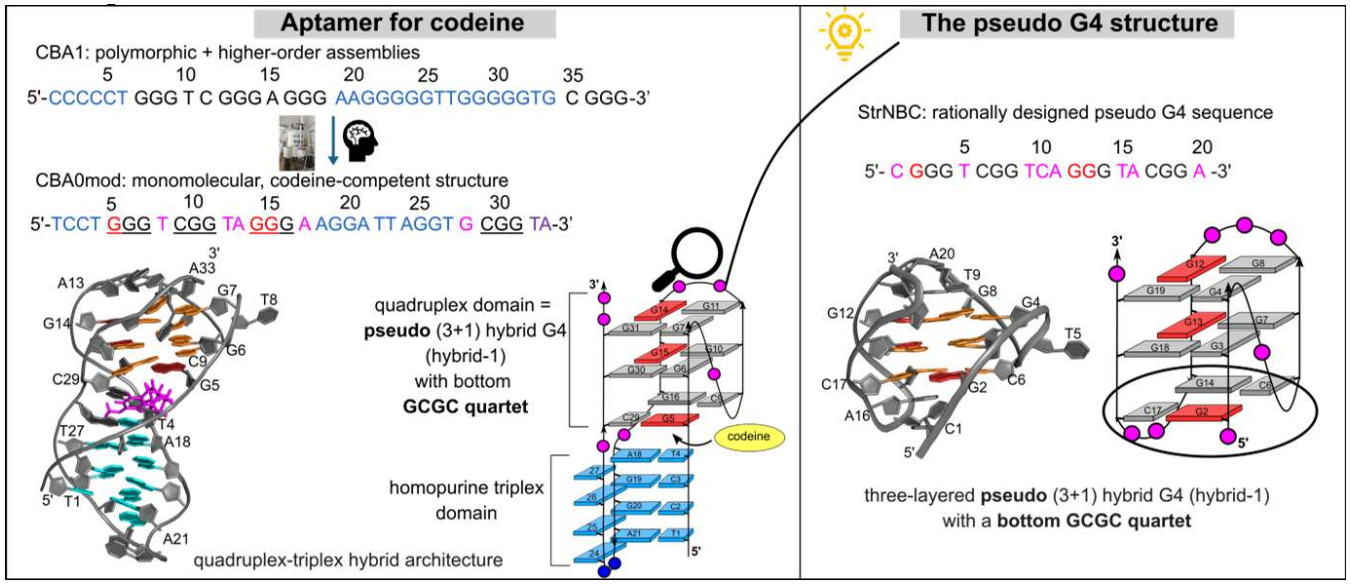

## Introduction

Over the past decades, DNA has been shown to display a remarkable diversity of three-dimensional structures beyond the double-helical Watson-Crick B-DNA (1). Depending on the sequence and environmental conditions, DNA can fold into alternative double-helical structures (A-DNA, Z-DNA), triple helices, and tetrahelices (G-quadruplex (G4) and i-motifs) (2, 3). Several structural subclasses have also been described. In G4s, for instance, different basic topologies can be derived based on the relative orientation of the four G-columns: parallel, (3+1) hybrid, and (2+2) antiparallel (4). This diverse portfolio of structural motifs illustrates the structural and functional repertoire of DNA, enabling various roles ranging from cellular biology to technological applications (5–8).

While useful to categorize this structural diversity, the non-canonical DNA motifs used to define the various categories often represent idealized structural landmarks within a vaster structural landscape. As such, their use may lead to underestimation of the folding landscape available to DNA. In practice, DNA structures can exhibit substantial structural plasticity, blurring the boundaries between canonical and non-canonical motifs and giving rise to hybrid architectures such as quadruplex-duplex (QD) hybrid and i-motif-duplex hybrid structures (9, 10). In QD systems, the interface created between the duplex and quadruplex moieties introduces unique ligand-binding modes, in contrast to the typical end-stacking interactions associated with canonical G4 structures (11–13), pointing to the structural and functional heterogeneity within what is often just treated as a single motif class.

The inherent capacity for structural heterogeneity is particularly relevant in nucleic acid aptamers. Aptamers are single-stranded nucleic acids that fold into a distinct 3D structure upon binding a specific molecular target. They are typically generated through the *in vitro* systematic evolution of ligands by exponential enrichment (SELEX), where nucleic acid sequences are enriched from a large library of sequences (∼10^15^) based on their capacity to bind a specific molecular target. The lack of predefined structural constraints implicit in this approach allows DNA aptamers to access a diverse range of non-canonical structures and hybrids (14, 15). Despite the large number of reported aptamer sequences (16), few have progressed beyond proof-of-concept applications, partly due to the limited structural understanding of their folding architectures. Among small-molecule-binding DNA aptamers, only a handful have had their structures properly solved using high-resolution structural techniques (17–25). Yet, their structures illustrate the remarkable diversity, including the unprecedented organization of a truncated dopamine aptamer which shows virtually no duplex or G-tetrad formation (25) .On the other hand, although some aptamers, like ochratoxin and aflatoxin aptamers, retain an overall hairpin-like scaffold, the loop and adjoining regions adopt complex non-canonical folds, incorporating G-tetrads, base triplets, and non-planar networks of paired bases to form highly specialized binding pockets (22, 23). These observations suggest that binding-competent aptamers frequently arise from hybrid folding architectures, where multiple non-canonical structural motifs are simultaneously integrated within a single nucleic acid fold.

**Figure 1.**
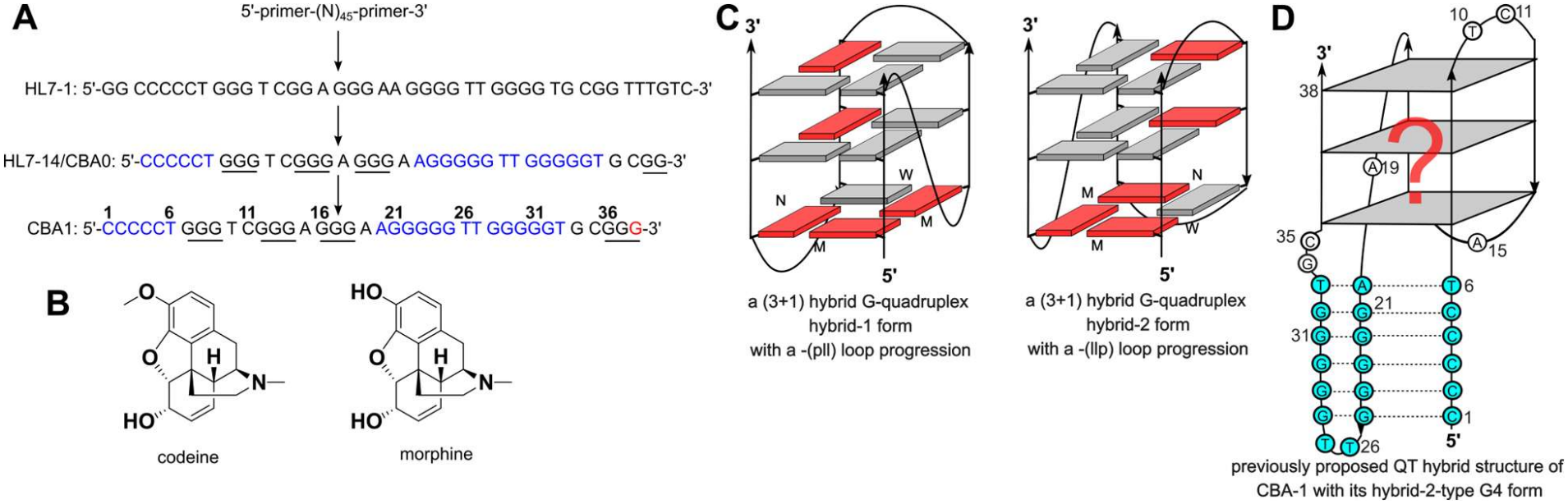
(A) Evolution of the codeine aptamer sequence from previous studies, starting with HL7-1 as obtained from SELEX, the CBA0 and the CBA1 aptamers. (B) Ligands used in this study. (C) Schematic picture of the two types of (3+1) hybrid G4 structures, the hybrid-1 topology with a propeller, lateral, and lateral loop progression, as well as the hybrid-2 topology with a lateral, lateral, propeller loop progression. The minus (-) symbol denotes counterclockwise progression of the loop, based on the nomenclature developed by Webba Da Silva (26). N, M, and W signify narrow, medium, and wide grooves, respectively. Grey and red blocks indicate *anti-* and *syn-*dG residues. (D) Previously proposed structure of the codeine aptamer CBA-1.

The CBA0 aptamer developed against the opioid codeine represents another such system of interest. Originally identified through SELEX using a system comprising 45-mer hypervariable regions, the original sequence (HL7-1) has been optimized to a 37-nt length (CBA0, **Figure 1**) (27). The sequence features a mix of C- and G-rich sequences (5C -T – 3G – TC – 3G – A – 3G – AA – 5G – TT – 5G – TGC – GG) and was proposed to fold into a quadruplex-triplex hybrid structure based on the presence of one 5C stretch, two 5G stretches, and the presence of several shorter G-containing stretches. As the CBA0 sequence ends with only two G’s at the 3’-end, the original authors argued that such a motif may form an imperfect G4. They subsequently introduced an additional guanine to generate CBA1, wherein the now completed GGG-end was proposed to form a three-layered hybrid-2-type G4 topology with lateral, lateral, and propeller loop progression (**Figure 1**) (28). However, their reported NMR spectra CBA0 vs CBA1 display highly similar imino proton patterns in the Hoogsteen imino region despite the addition of terminal guanine, raising questions about the structural contribution of this 3’G addition. Additionally, in the original HL-7 sequence, a thymine rather than a guanine features at this position, giving the possibility that the additional 3’G may not reflect the folding selected by SELEX. Instead, these observations suggest that alternative folding architectures may be involved in the structural organization of the aptamer.

Using NMR spectroscopy as the primary structural tool, we refined the sequence of the codeine aptamer while preserving its binding activity and overall folding behavior. Structural analysis reveals that the aptamer fold does not adopt the structure proposed by the original authors but features a so far undescribed and novel fold that mimics a quadruplex–triplex hybrid within a single structural scaffold, where the codeine is located at the interface between these two domains. Within this framework, the quadruplex, or in more general terms, the tetrahelical domain, forms a three-layered pseudo-G4 core (pseudo-G4), rather than a canonical G4 arrangement. Notably, this pseudo-G4 structure is not an isolated case in this aptamer system, as a similar sequence pattern identified in genomic DNA was also found to fold into the same topology. Despite the limited genetic alphabet of only four nucleobases in DNA, these findings suggest that the structural repertoire accessible to DNA is richer than its chemical alphabet might imply, with the pseudo-G4 architecture described here may represent a broader and previously underappreciated structural class in nucleic acid folding.

## Materials and Methods

### Sample preparation

DNA oligonucleotides (ODNs) were purchased from IDTDNA (Leuven, Belgium) and further desalted and purified with sodium acetate (Sigma-Aldrich, Cat. No. S2889)-ethanol (Fisher, Cat. No. 12478740) precipitation. For codeine aptamer derivatives, samples were further dialyzed against 1 M NaCl (Sigma-Aldrich, Cat. No. S9888) and water (milliQ, from Sartorius Arium 611DI with an Arium Elemental Kit’ H_2_O-E-Pack’ filter). The DNA concentration was measured by checking its A_260_ in water at room temperature with a Thermo Scientific NanoDrop One, using the manufacturer’s provided extinction coefficient and a nearest-neighbor method (29, 30). Codeine and morphine-HCl were given by Prof. Karolien De Wael, courtesy of the NICC (Nationaal Instituut voor Criminalistiek en Criminologie, Belgium). The concentration of the codeine and morphine stock solution was determined using digital ERETIC in 100% D_2_O (Eurisotop, D214H) from a *zg* or *zg30* experiment with a relaxation delay of 30 s (31). Prior to every experiment, DNA samples were annealed at 95 °C for 5 minutes, followed by, in most cases, direct cooling in an ice bath for 10 min for the fast-annealing method or kept at room temperature overnight for the slow-annealing procedure (when mentioned in the text).

Several buffer systems were used in this study, as listed below:

1. PBS+Mg =PBS buffer (140 mM NaCl + 2.5 mM KCl (Aldrich, Cat. No. 20,800-0) + 1.6 mM KH_2_PO_4_ (Acros Organics, Cat. No. 205925000)+ 15 mM Na_2_HPO_4_ (Sigma, S5136) pH 7.4 + 2.5 mM MgCl_2_ (Aldrich, Cat. No. 24.413-9) as used by previous study;(28)
2. 110Na = 20 mM sodium phosphate buffer (NaH_2_PO_4_ from Sigma, Cat. No. S3139) + 90 mM NaCl, pH 7.0;
3. 10K = 10 mM potassium phosphate buffer pH 7.0 (K_2_HPO_4_ Cat. No. 205935000);
4. 110K = 20 mM potassium phosphate buffer + 90 mM KCl, pH 7.0;
5. 110Na+10Mg = 20 mM sodium phosphate buffer + 90 mM NaCl + 10 mM MgCl_2_ , pH 7.0 (and also pH 6.6 for ITC measurements).

pH was adjusted with 1 M HCl (made from Roth, Cat. No. 1LX0.2), NaOH (Aldrich, 31,951-1), or KOH (1.013 N solution in water, volumetric, Aldrich, Cat. No. 31,937-6). After preparation, all buffer solutions are filtered and degassed through sonication.

### UV spectroscopy

All UV spectroscopy experiments were done on a Varian Cary 300 Bio Instrument (Agilent Technologies, Santa Clara, CA, USA) with a six-cell Peltier holder. All experiments here involved DNA (StrNBC) prepared in a 110Na buffer system, using the fast-annealing method. Thermal difference spectra were recorded at two different temperatures (25 °C and 90 °C) with a wavelength range of 200-400 nm, a scan rate of 60 nm/min, a data pitch of 1 nm, an average time of 1 ns, and a bandwidth of 2 nm using a DNA strand concentration of 5 μM. Spectra were blank-corrected.

UV melting experiments were done with a strand concentration of either 5 or 50 μM in a 1 cm or 1 mm quartz cuvette, respectively. Absorbance was recorded at λ=295 nm from 20 °C to 80 °C with a heating rate of 0.4 °C/min, a data interval of 0.2 °C/min, a bandwidth of 1 nm, and an average time of 25 s. A hold time of 2 min was used to ensure temperature equilibration. Melting temperatures were determined using Boltzmann-sigmoidal fitting in qtiplot 0.9.8.9. Of note, the first derivative technique is not used as the spacing between data points is not similar throughout different replications.

### CD spectroscopy

CD experiments were carried out on Aviv Biomedical Inc. (Lakewood, NJ, USA) Circular Dichroism Spectrometer 410 equipped with a Peltier thermostat in a 1 mm cuvette (350 μL sample volume) employing a concentration of 20 μM, a wavelength region of 220-330 nm, a bandwidth of 10 nm, a time constant of 100 ms, and an average time of 1 s. Each spectrum is an average of three scan accumulations. Experiments were done at 25 °C. DNA samples (20 μM) were prepared with a fast-annealing technique. Codeine stock solution was prepared at 1.45 mM in D_2_O. Codeine (1 eq.) was added to all codeine aptamer variants, followed by overnight incubation prior to experiments to ensure equilibration. All spectra were subtracted with a blank spectrum (buffer spectrum).

### Isothermal Titration Calorimetry (ITC) experiments

ITC experiments were done using Microcal PEAQ-ITC (Malvern, United Kingdom). An initial attempt was done with a DNA sample concentration of 15 μM and a codeine concentration of 250 μM in either 110Na or 110Na+10Mg (pH 7.0). Buffers, DNA, and ligand samples are filtered with 0.2 μm Corning^®^ syringe filters prior to experiments. Upon obtaining early values of the dissociation constant and realizing the importance of magnesium to enhance the kinetics of structural organization and the rate of equilibration upon the addition of codeine (see main text, **Figure S20 & S23**), further experiments were done at a DNA strand concentration of 25 μM with a ligand solution concentration of 400 μM in 110Na+10Mg buffer, pH 6.6. All DNA samples were prepared with the fast-annealing technique. Experimental parameters are as follows: a reference power of 5 μcal/sec, low feedback, a stirring speed of 750 rpm, and a temperature of 25 °C. The experiments were designed with an initial time of 60 s, a first injection of 0.4 μL titrant, and 3 min spacing, followed by 14 injections of either 1.3 or 2.7 μL titrant solution with a 6 min spacing (except as mentioned in the text, **Figure S20**). The first injection is omitted from the fitting. All data were blank-corrected from a ligand-to-buffer titration experiment. For CBA0mod vs morphine titration, a DNA strand concentration of 150 μM and morphine concentration of 2.2 mM were used to accommodate the weak *K*_D_. Accordingly, we increased the reference power to 10 μcal/sec. Data were fitted with the built-in Microcal PEAQ-ITC analysis software employing a one-binding-site model. Further ITC experimental validation methods can be followed in the **Supporting Information.**

### NMR spectroscopy

All experiments were performed on 5 mm Norell^TM^ or Hilgenberg NMR tubes. For experiments done in aqueous buffer systems (90% buffer in H_2_O/10% D_2_O (D_2_O from Eurisotop, D214H), samples were prepared in the buffer conditions and concentrations specified in the text and supplemented with 0.44 % (^v^/_v_) 5 mM DSS-d_6_ in water (2 μL) as an internal chemical shift reference. Codeine spectra in 100% D_2_O (Eurisotop, D214H) were recorded on a 400 MHz Bruker Avance Neo equipped with a 5 mm Prodigy^®^ BBO cryoprobe. All other experiments involving DNA were run on a Bruker Avance II or Avance Neo 700 MHz spectrometer equipped with a ^1^H/^19^F/^13^C/^15^N proton-optimized triple resonance Prodigy^®^ cryoprobehead with a z-gradient in aqueous buffer either in 90% H_2_O/10%D_2_O or 100% D_2_O solvent system. All spectra were referenced to DSS both directly (for ^1^H) and indirectly for ^13^C (DSS) with a multiplication factor of 0.25144953 (32). Spectra were processed in Topspin 4.5.0 and analyzed in CcpNMR V3.2.2 (33). Further details on the NMR experiments can be found in the **Supporting Information**.

### Structure calculations and restrained molecular dynamics

The structure of the CBA0mod aptamer-codeine complex and the pseudo-G4 StrNBC were calculated initially using a simulated annealing protocol using Xplor-NIH 3.11.1 (34). Further structural refinement in the Amber24 package with accelerated MD (35) was done using a simulated annealing protocol in implicit solvent and restrained molecular dynamics simulation in explicit solvent to give an ensemble of the 10 lowest-energy structures. Structures were visualized and analyzed in Pymol, ChimeraX, VMD, and Cpptraj (36–38). Details about the experimental restraints, structure calculations, refinement protocols, including cross-validation with unbiased MD simulations, can be followed in the **Supporting Information**.

## Results and Discussion

### Codeine aptamer sequence optimization reveals a structurally convergent folding landscape

We first used 1D ^1^H NMR to obtain a preliminary view of the folding behavior of the codeine aptamer CBA1 by analyzing its imino proton spectral pattern. To maximize similarity to the original conditions, a fast-annealing sample preparation step was done in PBS+Mg, as described in the original publication (28). However, we also further assess the influence of salt type and ionic conditions on the aptamer folding and codeine binding activity using a series of additional buffer systems as outlined in the Materials and Methods (**Figure 2**).

In both the apo (ligand-free, 0:1) and the codeine-bound (1:1) states, CBA1 displays similar imino proton signal patterns in the 11-14 ppm region in PBS and sodium-based buffer (110Na), indicating that sodium alone is enough to promote the formation of the codeine-competent fold (**Figure 2A, Figure S1)**. The spectra obtained here are also comparable to those reported previously for CBA1 (28). Notably, a broad hump from 11-12 ppm signals can still be observed. In contrast, in potassium-rich conditions (∼110 K^+^), CBA1 features only a hump centered around 10.5-12 ppm in both the apo and codeine-added samples (**Figure 2A**). Codeine does not seem to interact appreciably with its target aptamer in potassium-rich conditions, as sharp resonances of unbound codeine remain clearly observable under these conditions (**Figure S2**). CBA1 CD spectra exhibit a pattern resembling the G4-containing all-homopolar tetrad stacking (maximum + at 262 nm, maximum – at 240 nm, often simplified into a parallel G4 CD signature), in all tested buffer conditions and in both the apo and the ligand-added states (**Figure S3**) (39). These NMR and CD observations suggest that CBA1 has a propensity for higher-order assembly. Together with the known tendency of consecutive poly-G sequences to form higher-order assemblies (40–42), the two 5G tracts present in CBA1 may contribute to this propensity. Evidently, the formation of the well-defined, codeine-responsive structure is apparently favored under sodium-containing conditions, whereas potassium ions promote alternative conformations and disfavor the formation of the codeine-competent structure. Notably, magnesium is also not strictly required for CBA1 to fold and display the codeine binding property (**Figure S1)**.

Looking at the imino proton spectral region in more detail, 8 distinct signals are observed for both apo and bound-state CBA1 in the 11.0-12.2 ppm region, which are characteristic of non-Watson-Crick base pairing and include the G:G Hoogsteen iminos often associated with G4 formation (**Figure 2A**). Additionally, resonances observed in the 12-14 ppm region are indicative of Watson-Crick base pairing, likely arising here from the C:G-rich segments that may contribute to duplex or triplex formation. Notably, the addition of codeine led to new additional peaks in the Watson-Crick imino region, whereas the 8 signals in the 11-12.2 ppm region remained largely unchanged, suggesting that the non-canonical fold is already preformed prior to ligand addition. Peculiarly, the presence of only 8 signals suggests the formation of a structure with only a two-layer G-tetrad, assuming the formation of a G4. Indeed, CBA0, which contains only two consecutive guanines at the 3’-end, displays a comparable imino proton pattern to CBA1 (**Figure 2B)**. This further suggests that a continuous run of three guanines is not strictly required in all G-tracts, supporting the possibility of maintaining a shortened G-run at the 3’-end. Notably, the previously reported CBA1 and CBA0 spectra likewise display only 8 imino resonances in the Hoogsteen imino region, rather than 12 expected for the proposed three-layer G4 model (**Figure 1)** (28), suggesting that the earlier structural model may require revisiting in light of the experimental data.

**Table 1.**
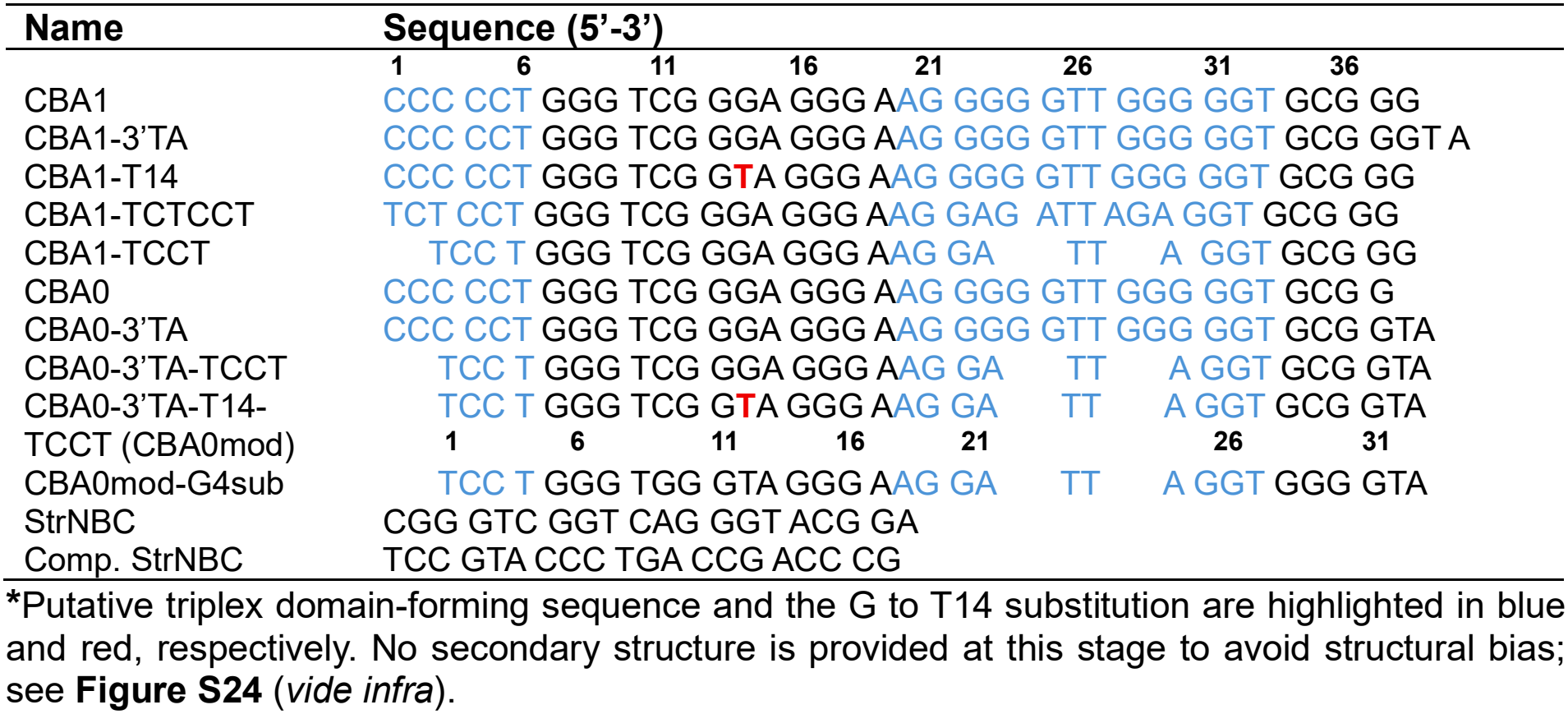
Main oligonucleotide sequences used in this study.

The higher-order structures observed for CBA1 posed an obstacle to straightforward NMR assignment of the codeine-competent structure. One obvious way to resolve this is to design sequence variants to reduce consecutive guanine runs and mitigate aggregation, while retaining the folding characteristics of the aptamer and the codeine binding activity, as assessed from the imino proton signatures. Guided by previous observations, together with the triplex-forming model proposed by the original authors (**Figure 1)** (28), modifications include alterations of the C and G-rich segments deduced to be involved in triplex formation while also maintaining the purine/pyrimidine composition (from CCCCCT into TCTCCT or TCCT in the truncated variant), G-to-T substitution within the second triple guanine run (CBA1-T14), and also the introduction of a 3’-TA overhang to reduce end-to-end stacking (CBA1-3’TA and CBA0-3’TA). The full set of derived sequences can be found in **Table 1**.

**Figure 2.**
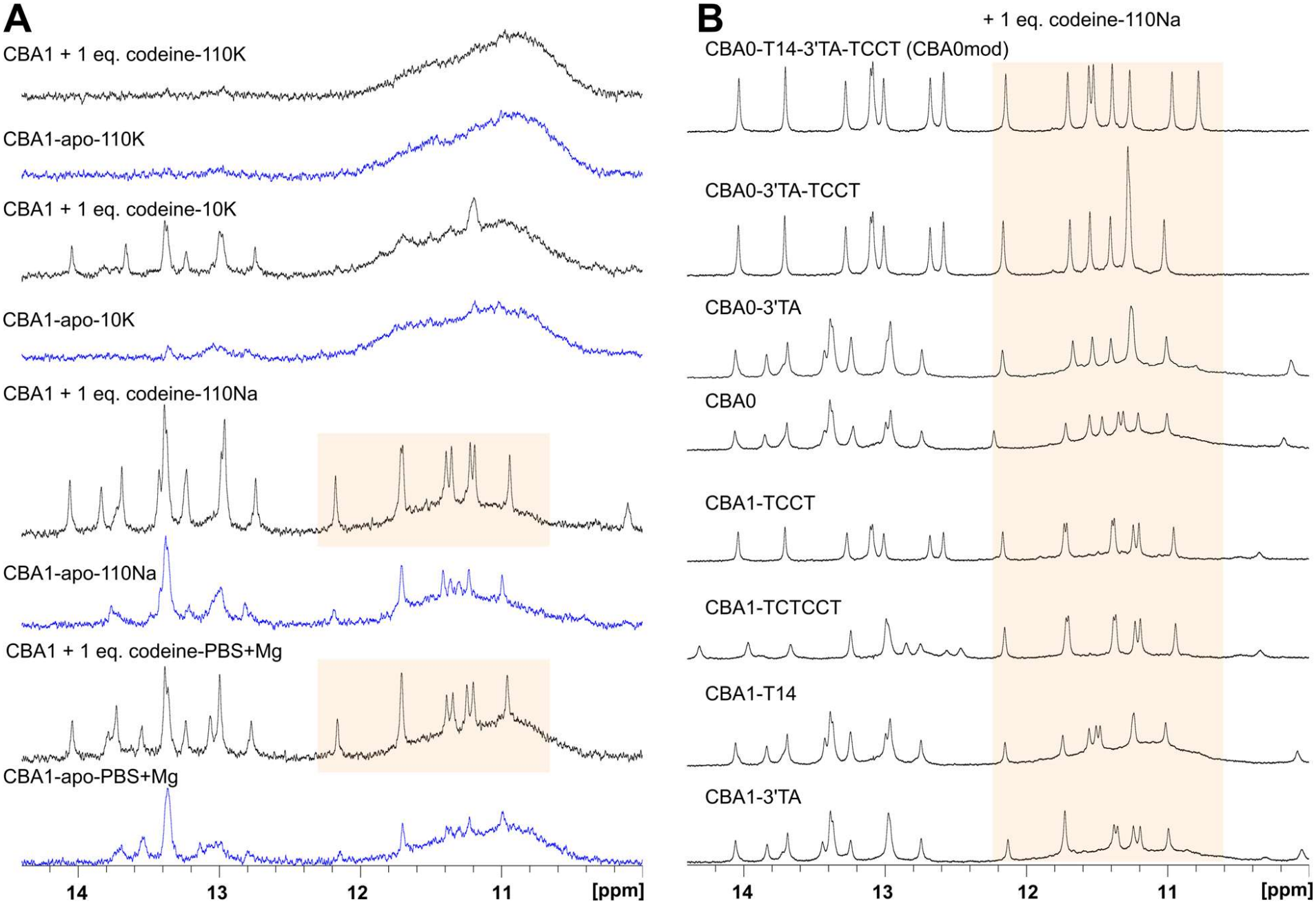
1D ^1^H NMR of codeine aptamers focusing on the imino proton spectral region for (A) CBA1, both apo (in blue) and codeine-added states in 4 different buffer systems (using 0.11 mM strand concentrations, as well as (B) the bound state of codeine aptamer derivatives (110 Na, 0.35-0.4 mM strand concentrations). All experiments were done at 298 K with 90% buffer in H2O + 10% D2O + 0.44 ^v^/v 5 mM DSS-d6 solvent system. Orange boxes highlight the presence of 8 signals around ∼11-12.2 ppm, suggesting the presence of only two G-tetrad layers.

Subsequent 1D NMR analyses for all codeine bound-state modified aptamers in the sodium buffer (110Na) yield similar imino proton patterns resembling those of CBA1, with eight distinct resonances between ∼11-12.2 ppm followed by additional signals in the Watson-Crick duplex region (**Figure 2, Figure S4 for apo aptamers**). Notably, not only the deletion of the terminal 3’G (CBA1 to CBA0) but also the G to T substitution (CBA1-T14) preserves the associated spectral pattern, indicating that runs of three guanines are indeed not strictly required in the modified G-tracts. Of note, the G14 to A14 substitution has in fact been tested by NMR in the original publication and was found to retain codeine binding activity, again suggesting that the structure is likely to comprise only two G-tetrad layers (**Figure 2B**). While the addition of a 3’-TA overhang does not perturb the overall folding topology of the codeine binding site, the introduced modification does not eliminate the broad hump, implying that the nature of the higher-order structures is not from end-stacking. Indeed, a similar CD pattern can also be observed in CBA1 and CBA0 variants containing 3’-TA addition and G14 to T14 substitution (**Figure S3).**

The broad hump observed in the 11-12 ppm region is diminished only in variants where the C:G-rich segment of the putative triplex region is changed (TCTCCT and TCCT), confirming that these broadened signals arise from higher-order structures associated with guanine-rich sequences. Building on these observations, subsequent modifications were combined to generate CBA0 variants (CBA0-3’TA-TCCT and CBA0-T14-3’TA-TCCT, hereafter CBA0mod). In both constructs, addition of codeine produces an imino proton pattern in line with what is observed for the original aptamer sequence (CBA0 and CBA1), with improved spectral quality, including sharper linewidths, reduced signal overlap, and elimination of the broad baseline hump. Finally, the addition of 10 mM MgCl_2_ to the 110Na sodium buffer does not significantly alter the imino proton fingerprint, again indicating that magnesium is not critical for structural organization (**Figure S1**). Similarly, slow annealing sample preparation of the CBA0mod aptamer also did not alter the ligand-responsive behavior of the CBA0mod aptamer, indicating that the adopted structure is robust and not strictly dependent on a certain folding pathway **(Figure S1)**. The persistence of the same functional state under different sample preparation conditions suggests that the observed conformation is both kinetically accessible and thermodynamically favored.

Notably, all variants comprising the TCTCCT or TCCT putative triplex region display less defined CD signatures, characterized by a positive but broad signal spanning from 260-290 nm and a negative maximum at 240 nm (**Figure S3**). These features remain unchanged upon the addition of codeine, despite clear structural rearrangements observed by NMR. The interpretation of CD spectra is limited due to the superposition of CD contributions from the likely existence of a hybrid structure involving multiple structural domains, including triple- and tetra-helical elements. These findings suggest that the absence of well-defined imino proton resonances in the NMR spectra does not necessarily reflect the absence of pre-existing structure. Rather, these variants appear to already populate substantially pre-folded conformations, such that codeine binding produces only minor perturbations to the overall CD signature (see *K*_D_ data below to exclude the possibility of no binding at this concentration). Nonetheless, the results agree with NMR analysis, where the CD features characteristics of the higher-order “parallel G4” assemblies are diminished upon the triplex region modification.

Overall, the combined evaluation of the imino spectral region of the 1D ^1^H NMR spectra and CD provided a simple means to follow the effect of sequence modification on the polymorphic CBA1 folding landscape. We also outlined the strategy for rational optimization of such an aptamer system while decisively showing the retention of the codeine-capturing activity by the modified aptamers. These results identify CBA0mod as the most well-behaved construct and motivate its selection for subsequent high-resolution NMR characterization.

### NMR characterization of the codeine-bound CBA0mod aptamer

To facilitate tracing the codeine proton resonances when bound to CBA0mod, initial resonance assignment of free codeine was performed in 100% D_2_O (**Figure S5 & S6, Table S1**) and transferred to the 110Na buffer solution conditions (90% H_2_O/10%D_2_O, 110Na, pH ∼7). Here, pronounced downfield shifts of all the protons α to nitrogen (e.g., the N-CH_3_ methyl proton resonance from 2.4 to 2.9 ppm) suggests protonation of the tertiary amine under these solvent conditions (**Figure S7 & S8 and Table S2** for codeine assignment in buffer pH 7). To facilitate assignment of the aptamer-bound form of codeine, a threefold excess was added to CBA0mod to generate a mixture of bound and unbound codeine in slow exchange on the frequency time scale. A 60 ms EASY-ROESY experiment was used to reveal characteristic exchange cross-peaks between ‘excess free’ and bound codeine resonances, allowing us to map the assignments of bound codeine using those from the free ligand. Additional confirmation for several aliphatic resonances was provided via a multiplicity-edited HSQC spectrum of the complex in 100% deuterated 110Na buffer) (**Figure S9**). Together with the assignment of the DQF-COSY and NOESY spectra of the complex, the bound codeine resonances can be established, including the confirmation of the N-methyl H17 orientation in the equatorial position **(Figure S10, Table S3)**.

Standard NMR assignment procedures were used to enable sequential resonance assignment of the CBA0mod:codeine complex and subsequently used to extract constraints on interproton distances, glycosidic torsion angles, and sugar puckering preference (**Figure 3, S11-S16,** see **Supporting Information** for details). In particular, the HSQC spectrum provided diagnostic chemical shift signatures for distinguishing *syn* and *anti* glycosidic conformations **(Figure 3F)**, based on the observation that the C8/C6 and the C1’ ^13^C chemical shifts in dA, dG, and dT are relatively more downfield when these adopt the *syn* form rather than the *anti* form (43). In the context of G4-related systems, HSQC, in combination with short-mixing-time NOESY (60 ms), can therefore be used to estimate the number of *syn*Gs that are associated with a certain G4 topology (44, 45). Independent verification of resonance assignments was provided by HMBC-type experiments that correlate the guanine imino proton signals to the aromatic proton resonances via long-range ^n^J_CH_ scalar couplings involving the common guanine C5, as well as to correlate the adenine H8 and H2 protons via the common C4 (**Figure 3**; codeine-bound CBA0mod chemical shift lists can be found in **Table S4**) (46, 47).

**Figure 3.**
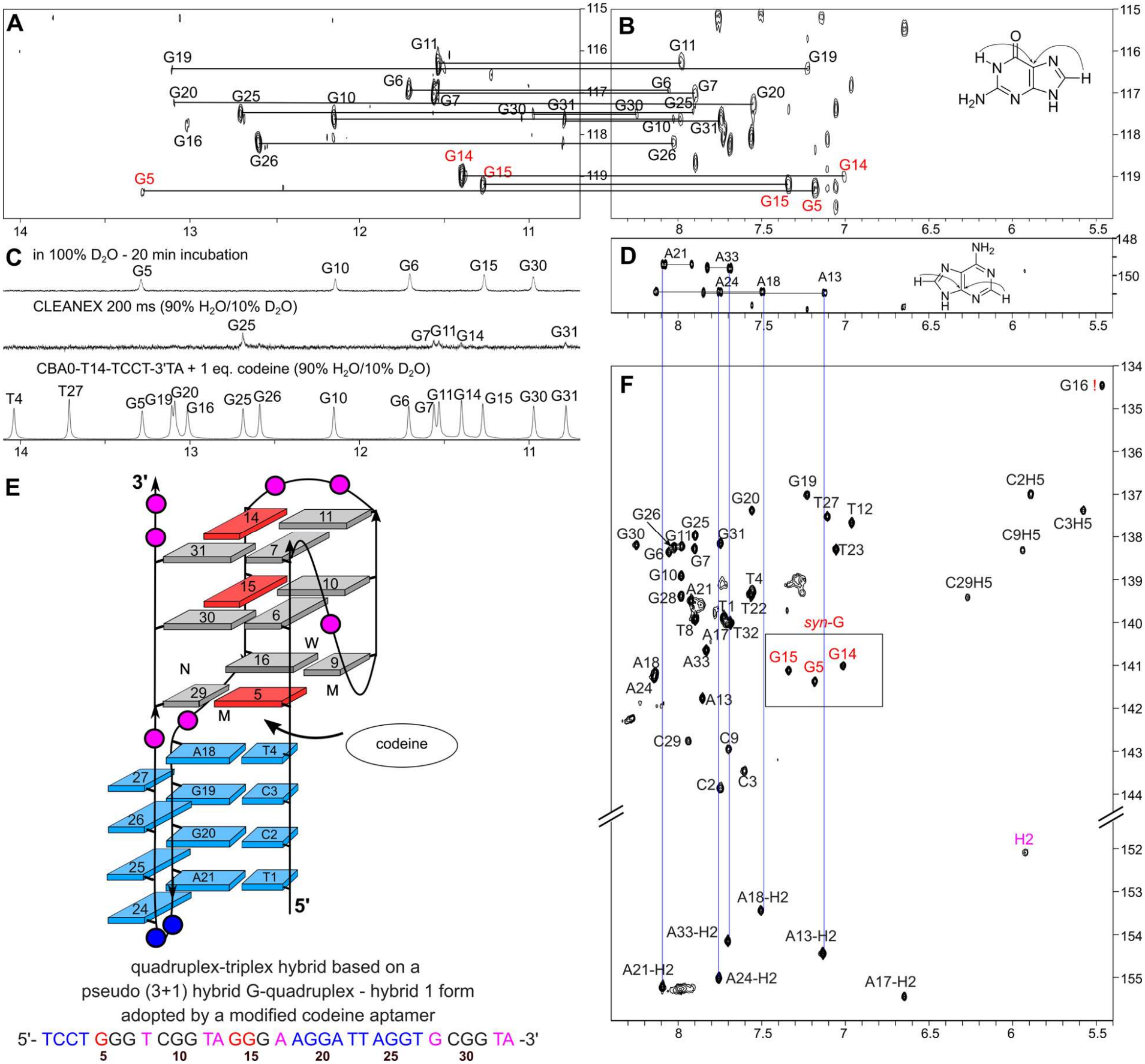
Spectral assignment of CBA0mod in complex with codeine. (A & B) HMBC spectrum of CBA0mod (3 mM, pH adjusted to 6.83) correlating guanine (A) H1-C5 (ω2-ω1) and (B) H8-C5 (ω2-ω1). (C) 1D ^1^H NMR of CBA0mod focusing on the imino proton spectral region, either recorded in 90%H2O/10%D2O, with a CLEANEX filter (200 ms), and in 100% D2O after 20 min incubation. (D) HMBC spectrum of CBA0mod correlating adenine H2 and H8 (ω2) via C4 (ω1). (E) Schematic structure of the CBA0mod aptamer. (F) HSQC spectrum of CBA0mod for the aromatic H8/H6-C8/C6 (ω2-ω1) correlation, in addition to adenine H2-C2 (ω2-ω1) and cytosine H5-C5 (ω2-ω1, aliased) correlations. A peak for G16 H8-C8 correlation is annotated with a (!) mark to indicate the very upfield-shifted G16-H8. Except as mentioned, all experiments were done at 298 K with 90% 110Na in H2O + 10% D2O + 0.44 ^v^/v 5 mM DSS-d6 solvent system with a strand concentration of 1.8 mM (pH adjusted to 6.96). In (A), (B), and (F), black and red annotations are used to label residues in *anti* and *syn*, respectively. In (E), Grey and red boxes for the G residues in the tetrad core indicate *anti-* and *syn-*dG, including *anti*-dC9 and dC29. The triplex domain and the intervening sequences are labeled in blue boxes and violet circles, respectively.

Spectral assignment suggests the presence of a three-layered tetrad core. However, only three *syn* dG residues are identified, which deviates from the five *syn* dGs expected for a canonical (3+1) hybrid G4 topology. Analysis of NOESY spectra, including the imino-imino NOE walk, further reveals the involvement of two G:C Watson-Crick pairs within the tetrad core, indicating the formation of a GCGC tetrad. An uninterrupted NOE walk from G14 to G28 supports the assignment of the third ‘lateral’ loop and its continuity with the tetrad core. The third lateral loop seems to associate with the 5’-overhang (TCCT), thereby forming a triplex domain. However, a NOE walk interruption is observed between the 5’-overhang (T4) and the first G-column (G5). Together with the information extracted from ligand-NOE contacts, these features place codeine at the interface between the GCGC tetrad and triplex domain, likely intercalated between T4 and G5 (**Figure 3E**). The well-defined NOE correlations and the extensive structural information extracted from various spectra provided a robust basis for 3D structure determination.

### A quadruplex-triplex hybrid with a pseudo G4 core domain adopted by the codeine aptamer

Structure calculations followed by restrained molecular dynamics simulations yield a structural ensemble with good convergence and consistent with the NMR data (**Table S5**). In general, the aptamer adopts a quadruplex-triplex hybrid scaffold. The triplex domain is formed by a homopurine segment that adopts an antiparallel orientation relative to the purine strand of the duplex (R⋅RY type), featuring T:A:A and C:G:G triplets with the A:A and G:G asymmetric or Hoogsteen base pair formation for the triplex strand. One terminal T:A:T triplet can be found at the triplex interface, featuring a reversed Hoogsteen A:T pair in the triplex strand (**Figure 4**). G5, G14, and G15 are found to adopt a *syn* glycosidic torsion angle. Following MD with only distance restraints (NOE- and H-bond-based), sugar puckering for all residues is mostly south-puckered, in line with the observation derived from the DQF-COSY experiment. Notably, the sugar of A21 from the triplex domain rather adopts an east puckering **(Figure S17**).

The resulting structures are also a match with the interpretation derived from a CLEANEX-filtered 1D ^1^H experiment and D_2_O exchange methods (**Figure 3C)**. CLEANEX experiment identifies imino protons undergoing exchange with water (48), while the D_2_O exchange experiment reports on the imino protons more protected from solvent. After 20 min of D_2_O solvent exchange, 4 Hoogsteen-bonded iminos, G6, G10, G15, and G30, remain observable and can be attributed to the Gs located in the central tetrad that is less accessible to water. An additional Watson-Crick imino proton signal from G5 is also retained, in line with protection from solvent by the codeine located just below this residue. From the CLEANEX experiment, six signals can be observed at the employed mixing time. All four signals correspond to the guanines of the upper tetrad (G7, G11, G14, and G31), indicating that this layer is more water-accessible than the lower GCGC tetrad, which forms the binding interface. Two additional peaks were found to be G25 and, more weakly, G26, the two residues located at the homopurine triplex strand. While the greater water accessibility of G25 relative to G26 may arise from increased local fraying toward the 5’-terminus, the detection of only the Hoogsteen imino protons (G25 and G26) in the CLEANEX experiment, but not the Watson-Crick imino protons, suggests greater structural breathing of the ‘third’ triplex strand than the duplex region.

**Figure 4.**
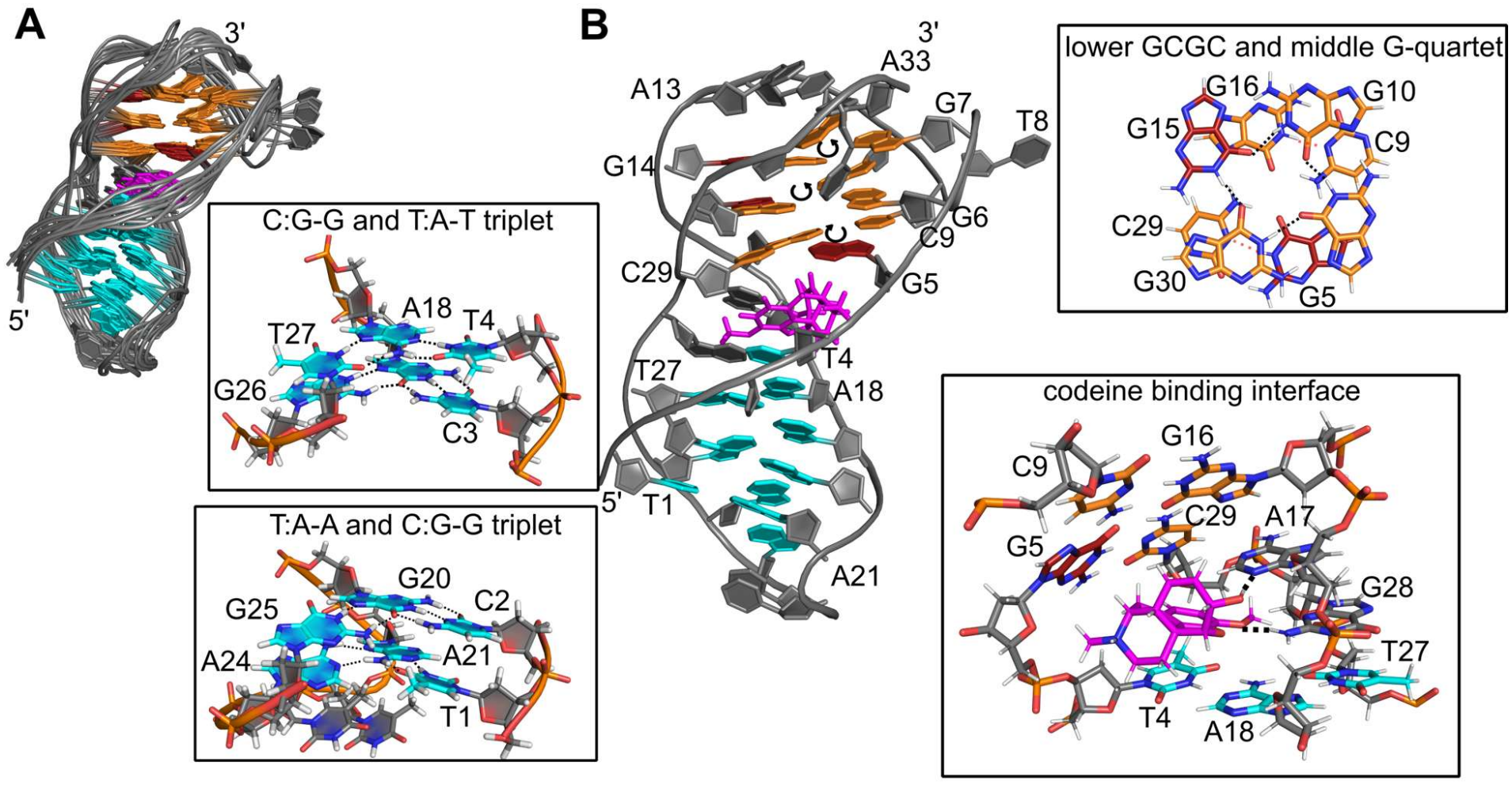
(A) Superposition of 10 calculated structures and the (B) lowest-energy structure of CBA0mod in complex with codeine, as well as the highlighted structural features and interactions within the triplex domain, the stacked GCGC and G quartets, and the codeine binding pocket. Red, orange, cyan, and magenta indicate the *syn* dG, *anti* dG/dC, the triplex domain, and codeine.

In addition, the pronounced upfield shifts of the G16 H8 and H2’ resonances, but not H1’ and H2”, can be rationalized by the relative orientation of G16 and A17. Unlike canonical base stacking, A17 is slightly displaced outward as a bulged nucleotide and adopts an offset stacking geometry relative to G16. In the lowest-energy structure, the G16 and A17 base planes exhibit an interplanar ‘tilt’ angle of about 42°, positioning H8 and H2’ directly beneath the aromatic ring of A17 and thus experiencing strong shielding. In contrast, G16 H1’ and H2” are on the other face of the sugar and are oriented away from the aromatic plane and therefore do not display comparable upfield shifts (**Figure S18)**.

The tetrahelical domain, however, seems to be composed of a three-layered tetrad level featuring a propeller and two lateral loops, all in the counterclockwise direction, a loop arrangement known as the –(pll) (26). This loop arrangement in a (3+1) hybrid G4 topology is also referred to as form 1 (hybrid-1) (49). While the upper and central tetrads feature the G-tetrads with homopolar tetrad stacking oriented in the counterclockwise direction, the lower tetrad instead features a G:C:G:C tetrad. The *syn* G2 and *anti* G14 make the lower G-tetrad appear as if it has a clockwise tetrad polarity if it were a G-tetrad, maintaining the overall look like the hybrid-1-form. Of note, it is not strictly a G4. In fact, a sequence modification designed to replace the G:C:G:C tetrad with a full G-tetrad and thereby expected to favor the formation of a “canonical” (3+1) hybrid G4 resulted in the loss of codeine recognition **(Figure S19)**. This observation highlights the unique structural and functional role of the GCGC tetrad as an integral component of the tetrahelical domain and the aptamer scaffold, as well as part of the binding interface. To distinguish this architecture from the canonical G4s, we will describe this tetrahelical domain as a pseudo-G4 (pG4) (*vide infra* for collective discussion on the G:C:G:C tetrad alignment and the pG4).

The identification of the pG4 architecture in the codeine aptamer reveals a novel structural arrangement that would not be readily anticipated from sequence-based predictions or conventional G4 topology classifications. The discrepancy between the previously proposed model (**Figure 1)** and our experimentally determined codeine aptamer structure (**Figure 3E & 4)** highlights the need to distinguish sequence-based structural hypotheses from experimentally established folds. It also illustrates how reliance on published structures can constrain structural hypotheses to only familiar structural classes and topologies, leaving novel alternative structures such as the current pG4 identified in the aptamer’s tetrahelical domain to be overlooked.

Codeine is found at the quadruplex-triplex interface. Featuring a T-shaped ligand, the aromatic ring moiety of codeine, which corresponds to the vertical stroke of the letter T, can be found to be sandwiched between T4 and C29. On the other hand, the horizontal part of codeine is exposed to the solvent. Here, the role of A17 and G28 is to be bridging nucleotides that provide a space between the quadruplex and triplex domains. Apparently, the triplex is not aligned coaxially with the quadruplex domain, but instead adopts an angle of approximately 22° relative to both helical axes **(Figure S18)**. Only two obvious hydrogen bonds between codeine and the DNA can be observed, from codeine OH to the A17-N3 (7 out of 10 structures) and from the methoxy O–CH_3_ to the NH_2_ of G28 (3 out of 10 structures).

### The impact of magnesium on the binding-induced aptamer structural organization and aptamer selectivity

Notably, the current structure containing a short homopurine triplex domain can be adopted in the absence of Mg^2+^, and sodium alone is sufficient to promote the formation of this structure. This contrasts with the common view that Mg^2+^ is crucial to promote the formation of triple helical DNA structures containing a homopurine triplex-forming strand (50). Surprisingly, the ITC thermogram showed a slow, gradual return to baseline after codeine injection into CBA0mod in 110Na buffer, suggesting slow kinetics of codeine-induced binding (**Figure S20)**. In 110Na+10Mg buffer, the return to baseline was faster, suggesting that Mg^2+^ seems to facilitate the binding-induced structural organization process. NMR does not capture this slow process because of the dead time after codeine addition before spectral acquisition.

The CLEANEX observation of G25 and G26 imino suggesting increased breathing of the “third” homopurine triplex strand (**Figure 3C)** provided a clue to the role of Mg^2+^. Interestingly, repeating the CLEANEX experiment on CBA0mod in 110Na+10Mg resulted in a pronounced attenuation of the G25 and the disappearance of the G26 imino signals (**Figure S21),** indicating reduced water accessibility of the triplex strand in the presence of Mg^2+^. This observation can be compared with previous NMR studies, albeit of a homopyridimine triplex architecture, showing that Mg^2+^ can reduce imino proton exchange by promoting the closed form of the triplex DNA (51). Taken together, Mg^2+^ suppresses local breathing of the triplex strand and provides an additional layer of stabilization to the triplex domain. Note that a similar effect was also observed for G31 imino of the 3’-terminal G-tetrad, suggesting that Mg^2+^ also reduces solvent accessibility and a similar modulation of local dynamics within the quadruplex domain.

The ligand-dependent 1D imino proton signals of CBA0mod further revealed a distinct response to Mg^2+^ for the codeine analogue, morphine. No significant difference in imino proton signal intensity was observed between the sodium (110Na) and sodium-magnesium (110Na+10Mg) buffer conditions for codeine (**Figure S1),** suggesting near-saturation under NMR concentration conditions. In contrast, the imino signal intensities of CBA0mod in complex with morphine in 110Na were lower than those titrated with codeine despite a comparable DNA concentration. This observation indicates a lower population of the morphine-bound state relative to codeine, implying weaker morphine binding affinity to CBA0mod in the sodium buffer (**Figure S22)**. Remeasurement after overnight storage at 4 °C did not change the signal intensity profile, suggesting the observed population difference was not due to slow equilibration (not shown). The use of 110Na+10Mg buffer resulted in a clear increase in the imino proton signal intensities of morphine-bound CBA0mod (**Figure S22)**. This may imply an Mg^2+^-induced increase in binding affinity. However, it does not necessarily indicate a loss of aptamer selectivity, since codeine binding to the aptamer was already approaching saturation at the used NMR concentration, even under sodium-only conditions. The quantitative contribution of magnesium ions to the morphine-aptamer apparent binding affinity is not evaluated to avoid inaccurate extraction of thermodynamic parameters from the slow kinetics observed in sodium buffer alone, as stated above.

### Thermodynamic studies of ligand recognition by the codeine aptamers

The structure of CBA0mod provides a framework for understanding the contribution of each structural domain and the effects of the sequence modifications introduced from CBA1, while also offering a basis for investigating its selectivity between codeine and morphine. We therefore used ITC to assess how these sequence modifications influence the binding affinity to codeine and the degree of selectivity against morphine. We always included Mg^2+^ in the buffer used for subsequent thermodynamic measurements despite the apparent lower degree of selectivity of this aptamer towards morphine (110Na+10Mg, pH 6.6). A slightly acidic pH is used to favor the protonated form of the ligand as the binding-competent species. The presence of higher-order structures in CBA1 is shown again here by the steep initial heat responses and premature saturation at ∼0.7 eq. ligand:DNA molar ratio (**Figure S20)**, which prevented a reliable thermodynamic analysis of this construct. Therefore, we only selected DNA systems where the triplex domain composition has been modified to not contain consecutive runs of cytosines and guanines **(Table 2)**. NMR experiments confirmed that slight acidification does not alter the structure adopted by CBA0mod (**Figure S22).**

**Table 2.**
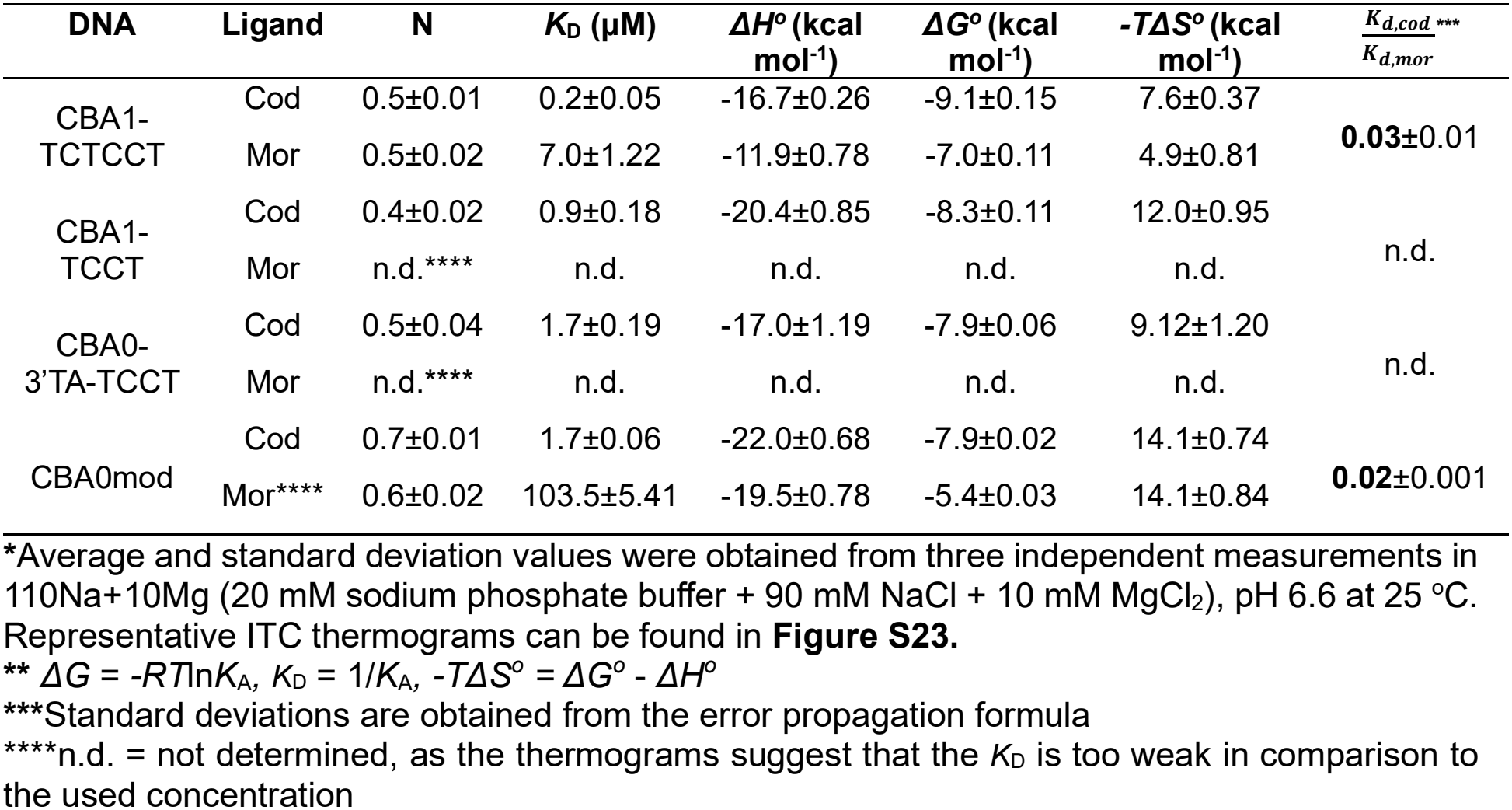
Thermodynamic parameters for the binding of codeine and morphine to CBA variants*.

| **DNA** | **Ligand** | **N** | ***K*<sub>D</sub> (µM)** | ***ΔH<sup>o</sup>* (kcal mol<sup>-1</sup>)** | ***ΔG<sup>o</sup>* (kcal mol<sup>-1</sup>)** | ***-TΔS<sup>o</sup>* (kcal mol<sup>-1</sup>)** | $\frac{K_{d,cod}}{K_{d,mor}}$ **\*\*\*** |
|---|---|---|---|---|---|---|---|
| CBA1-TCTCCT | Cod | 0.5±0.01 | 0.2±0.05 | -16.7±0.26 | -9.1±0.15 | 7.6±0.37 | **0.03**±0.01 |
|  | Mor | 0.5±0.02 | 7.0±1.22 | -11.9±0.78 | -7.0±0.11 | 4.9±0.81 |  |
| CBA1-TCCT | Cod | 0.4±0.02 | 0.9±0.18 | -20.4±0.85 | -8.3±0.11 | 12.0±0.95 | n.d. |
|  | Mor | n.d.**** | n.d. | n.d. | n.d. | n.d. |  |
| CBA0-3’TA-TCCT | Cod | 0.5±0.04 | 1.7±0.19 | -17.0±1.19 | -7.9±0.06 | 9.12±1.20 | n.d. |
|  | Mor | n.d.**** | n.d. | n.d. | n.d. | n.d. |  |
| CBA0mod | Cod | 0.7±0.01 | 1.7±0.06 | -22.0±0.68 | -7.9±0.02 | 14.1±0.74 | **0.02**±0.001 |
|  | Mor**** | 0.6±0.02 | 103.5±5.41 | -19.5±0.78 | -5.4±0.03 | 14.1±0.84 |  |

**\***Average and standard deviation values were obtained from three independent measurements in 110Na+10Mg (20 mM sodium phosphate buffer + 90 mM NaCl + 10 mM MgCl<sub>2</sub>), pH 6.6 at 25 <sup>o</sup>C. Representative ITC thermograms can be found in **Figure S23.**
**\*\*** *ΔG = -RT*ln*K*<sub>A</sub>*, K*<sub>D</sub> = 1/*K*<sub>A</sub>*, -TΔS<sup>o</sup> = ΔG<sup>o</sup> - ΔH<sup>o</sup>*
**\*\*\***Standard deviations are obtained from the error propagation formula
\*\*\*\*n.d. = not determined, as the thermograms suggest that the *K*<sub>D</sub> is too weak in comparison to the used concentration

Results from ITC experiments involving codeine and morphine titrated against various codeine aptamer variants are presented in **Table 2**. While the higher-order structures are not readily apparent from the NMR spectra of these apo aptamers, as their resonances are broadened (**Figure S4),** their contribution becomes evident in the ITC measurements by the deviation from the expected 1:1 stoichiometry. An improvement in stoichiometry from approximately 0.5 for the other tested variants to 0.7 for CBA0mod supports a reduction in higher-order species formation, providing an additional indication of the improved homogeneity observed for CBA0mod. Also, the resulting parameters and their relative trends can still be extracted and provide useful information. A combination of various codeine aptamer variants and two different ligands allowed us to dissect parameters as follows:

1. Modification of CBA1 (TCTCCT) into CBA0mod (see **Figure S24** for schematic structures), involving truncation of the triplex domain from 6 to 4 G-triplets, resulted in a fourfold decrease in binding affinity towards codeine. Further modification of the 3’-overhang from a 3’G (in CBA1) to the 3’TA (in CBA0-3’TA-TCCT) reduced affinity by another factor of two. No effect was observed for the G14 to T14 point mutation in the second lateral loop.
2. Looking at the structure, the modification introduced in the aptamer variants does not directly impact the binding site. Instead, their effects on the obtained *K*_D_ values between codeine and all tested codeine aptamer variants highlight the importance of the pre-binding structural ensemble in determining the affinity. For the truncation of the triplex domain particularly, it is hard to perceive that the reduced affinity arises from a simple loss of favorable interactions. Looking at the thermodynamic parameters, the favorable enthalpic contribution likely comes from enhanced structural organization of the overall aptamer structure upon the addition of codeine in shortened triplex variants. However, this enthalpic gain is offset by a more unfavorable entropic contribution due to increased conformational restriction, resulting in an overall decrease in the free energy of binding. The NMR data also support structural destabilization of the truncated apo-aptamer variants, as substantial broadening of imino signals suggests increased conformational exchange and a less well-defined pre-binding ensemble (**Figure S2).** The measured affinity values therefore reflect not only the direct interactions formed by ligand binding, but also the associated structural reorganization, as observed in the study of an argininamide aptamer (52). Indeed, enthalpy-entropy compensation is a phenomenon frequently encountered in aptamer optimization efforts. Although recent systematic analyses have shown that some aptamer optimization strategies can overcome this compensation to achieve improved affinity (53), the triplex truncation investigated here illustrates the opposite scenario. Similar affinity losses following truncation-induced destabilization has also been observed in the case of recently studied dopamine and AMP aptamers (54, 55).
3. The variants used show a degree of selectivity against morphine. The CBA0mod *K*_D_, for instance, is ∼60 x lower to codeine than for morphine after repeating the ITC experiments at higher receptor concentration (150 μM). The obtained binding enthalpies and entropies for morphine binding are not discussed as low *K*_D_ values (and Wiseman c-values below 10) preclude reliable extraction of these parameters.

A visual inspection of the codeine-CBA0mod complex shows no obvious detrimental steric effect associated with replacing the MeO–group with the HO–group as present in morphine. The hydroxyl group in morphine could potentially form a weak hydrogen bond with G28-O3’, toward which the methoxy group is oriented (∼4 Å in distance from the codeine methoxy-methyl carbon to G28-O3’). Moreover, replacement of the methoxy group by hydroxyl could strengthen the hydrogen-bonding interaction between G28-NH_2_ and the morphine oxygen, although the more polarized oxygen atom in the OH group may create repulsion with the spatially close G28-N3 (**Figure 4B)**. One potential argument for the reduced affinity toward morphine is likely due, at least in part, to the change in the hydration pattern of this functional group. The hydroxyl group of morphine is expected to engage in more extensive hydration than the methoxy group of codeine. Binding of morphine would likely require initial desolvation of the hydroxyl group and potentially incur an energetic penalty. This highlights the importance of precise ligand complementarity between ligand functionality and the preformed aptamer structure.

### Pseudo G4: an underrecognized structural motif beyond canonical monomolecular G4 architectures

By looking at the spectra of the apo codeine aptamers ranging from CBA0 and CBA1 derivatives, the persistence of the imino proton spectral fingerprint associated with the pG4 formation suggests that this tetrahelical motif constitutes an intrinsic folding element rather than a structure uniquely induced by codeine addition. This observation suggests that G-rich, or more precisely, GC-rich sequences may access a broader structural landscape beyond standard G4s. This encouraged us to investigate the pG4 architecture in isolation. Here, we restrict ourselves to exploring the sequence motif that can fold into a pG4 structure adopting a (3+1) hybrid G4 topology, form-1 (hybrid-1), bearing a –(pll) loop progression, shortened into **pG4-H1 topology**.

As a start, a rational design of pG4 is conceived by having a single-nt T in the first propeller loop, using a 3-nt TCA loop for the second lateral loop that bridges the wide groove, and a 2-nt TA for the third lateral loop that bridges the narrow groove. The choice of loop length and composition was guided by established design principles for stable G4 formation, with preference given to the desired loop types and folding topology (56). A simple BLAST search for a sequence motif of 5’-GGG T CGG TCA GGG TA CGG-3’ yields a perfect match with a genomic sequence found in a *Streptomyces* sp. NBC_00207. Adding 1 nt to both 5’- and 3’-overhangs, this 20-nt sequence, named StrNBC 5’-C GGG T CGG TCA GGG TA CGG A-3’ becomes our model system for biophysical characterization of this pG4-H1 folding (**Table 1)**. Minimal terminal overhangs were intentionally retained to minimize structural bias associated with blunt-ended G4- and potentially pG4-forming sequences, as a blunt 5’-terminus may preferentially stabilize topologies containing a terminal 5’-*syn* dG through the formation of 5’-OH⋅⋅⋅G1-N3 hydrogen bond (57, 58).

Initially, StrNBC folding was tested in different buffers and annealing protocols. In the sodium-rich buffer, NMR spectra revealed ten major imino proton peaks, including 2 signals in the region of Watson-Crick pairs and 8 peaks in the non-canonical regions (**Figure 5A**). The corresponding CD spectrum also displayed the typical CD pattern for G4 folding containing a combination of homopolar and heteropolar tetrad stacking often observed for the (3+1) hybrid topology (**Figure 5B**). Together, these observations already provide a strong indication that StrNBC adopts a pG4 scaffold. No difference was observed in the imino proton profile between fast and slow annealing protocols, suggesting that the obtained structure is kinetically accessible and thermodynamically controlled. The addition of magnesium seems to promote the formation of a competing species. However, the peaks indicative of this pG4 structure remain the most prevalent. In contrast, the spectrum obtained in the potassium-rich condition displayed poorly resolved peaks from 11.5-12.5 ppm, while the CD spectrum gives a profile typical for G4 with all heteropolar tetrad stacking often observed for the (2+2) antiparallel topology (**Figure 5**). The preferential formation of this particular pG4 structure under Na^+^ conditions highlights its distinct folding behavior, in contrast to the commonly observed K^+^ stabilization of canonical G4s.

**Figure 5.**
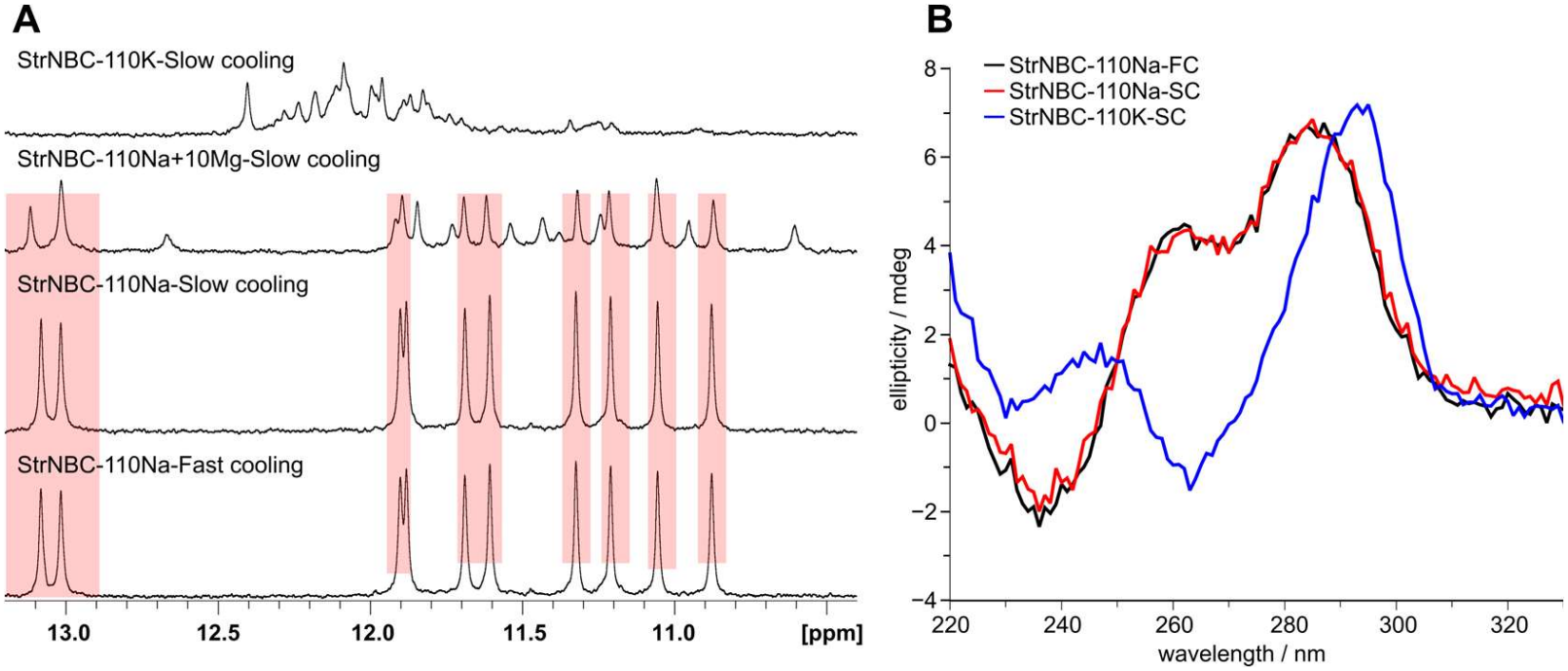
1D ^1^H NMR spectra (0.2 mM strand concentration) focusing on the imino proton spectral region and (B) CD spectra (20 μM strand concentration) of StrNBC at 25 °C prepared in three different buffers (see **Materials and Methods**).

Melting experiments were done by following the hypochromicity of A_295_, as thermal difference spectra (TDS) revealed the most pronounced temperature-dependent change at this wavelength (**Figure S25**), similar to what is commonly observed for the temperature-dependent A_295_ in G4 structure (59). Using the sodium-rich (110 Na) buffer, a melting temperature of about 48-49 °C was obtained in both low (5 μM) and high (50 μM) concentrations. Together with the limited hysteresis in the heating and cooling cycles, all these facts suggest that kinetic effects on folding are not significant and StrNBC reversibly forms a monomolecular assembly under these experimental conditions (**Figure S26**). Interestingly, the addition of the StrNBC complementary C-rich sequence resulted in the disappearance of the pseudo G4 imino proton fingerprint, followed by the appearance of imino proton signals characteristic of the canonical Watson-Crick duplex formation (**Figure S27**). Despite its intrinsic stability, the pG4 structure remains susceptible to duplex competition, implying that the pG4 fold may exist as transient or be a dynamically accessible state.

**Figure 6.**
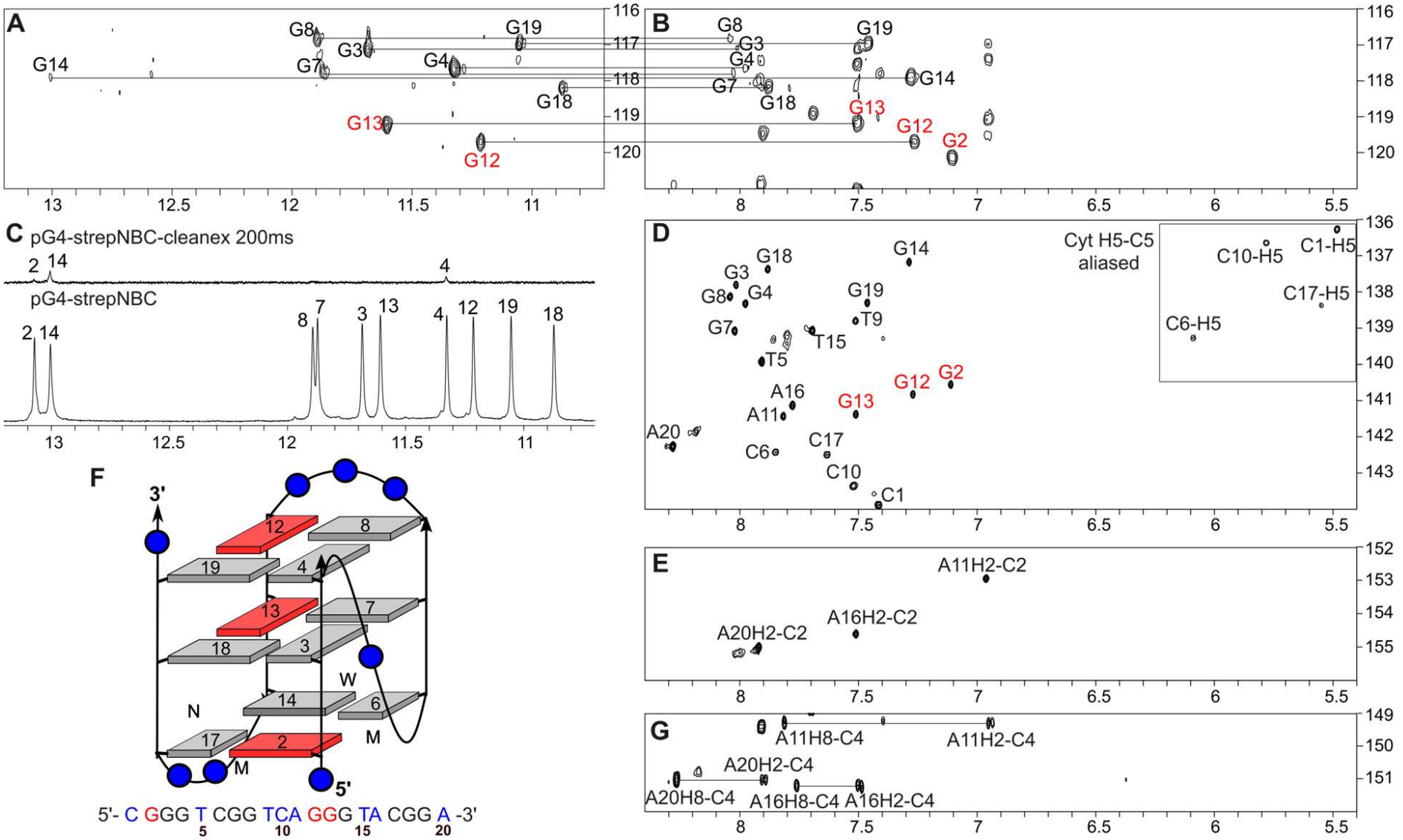
Spectral assignment of StrNBC (A&B) HMBC spectrum of StrNBC correlating guanine (A) H1-C5 (ω2-ω1) and (B) H8-C5 (ω2-ω1). (C) 1D ^1^H NMR of StrNBC focusing on the imino proton spectral region, either recorded in 90%H2O/10%D2O and with CLEANEX filter (200 ms). (D & E) HSQC spectrum of StrNBC for the (D) aromatic H8/H6-C8/C6 (ω2-ω1) correlation, in addition to (E) adenine H2-C2 (ω2-ω1) and (D) cytosine H5-C5 (ω2-ω1, aliased) correlations. (F) Schematic structure of the CBA0mod aptamer. (G) HMBC spectrum of StrNBC correlating adenine H2 and H8 (ω2) via C4 (ω1). All experiments were done at 303 K with a 90% 110Na in H2O + 10% D2O + 0.44 ^v^/v 5 mM DSS-d6 solvent system with a strand concentration of 2.3 mM (pH adjusted to 6.85). In (A), (B), and (D), black and red annotations are used to label residues in *anti* and *syn*, respectively. In (F), Grey and red boxes for the G residues in the tetrad core indicate *anti-* and *syn-*dG, including *anti*-dC6 and dC17, while the intervening and flanking residues are labeled with blue circles.

Although the 1D ^1^H NMR spectrum provided an initial indication of the pseudo-G4 formation, this fold apparently could not be distinguished from that of the ‘canonical’ G4 by TDS or CD. To confirm the adopted structure more conclusively, we therefore characterized StrNBC folding using NMR. Spectral assignment was performed using established NMR strategies for nucleic acids in natural abundance, analogous to the approach used for CBA0mod assignment. HMBC experiment enabled correlation of 9 out of 10 imino proton peaks to their corresponding H8 via C5 (**Figure 6A**). Accordingly, the presence of three *syn* dGs can be followed from the HSQC spectrum and further identified as G2, G12, and G13 upon NOESY spectra assignment (**Figure 6D, Figure S29-S30**). Complete resonance assignment again indicated the presence of a three-layered tetrad core containing two-layered G-tetrads arranged in a homopolar tetrad stacking, with an additional 2 G:C base pairs. NOE connectivity patterns are comparable to what has been observed in the pG4 core assignment of the CBA0mod, implying a similar folding topology and loop progression of the –(pll) type adopted by this StrNBC sequence, and thus a proposed schematic structure can already be given (**Figure 6F**; detailed assignments can be found in the supplementary information, **Figure S28-S31,** and chemical shift lists can be found in **Table S6**).

Structure calculations followed by restrained molecular dynamics simulation yielded a well-converged ensemble (**Table S5**) of a (3+1) hybrid pG4 structure (**Figure 7A**). The characteristic –(pll) loop progression typical for the hybrid-1 topology (pG4-H1) can also be seen, consisting of a 1-nt propeller loop followed by a 3-nt lateral loop bridging a wide groove and a final 2-nt lateral loop bridging a narrow groove (**Figure 7B**). The structure contains two layers of homopolar stacked G-tetrads forming the upper and middle tetrads, while the bottom layer is constituted by a G:C:G:C tetrad. Notably, a position that is typically occupied by a *syn* dG in the bottom tetrad of a canonical hybrid-1 G4 is replaced by cytosine in pG4-H1 (C6 and C17), demonstrating an alternative solution for maintaining the tetrahelical scaffold while altering the tetrad composition, similar to what is observed in the tetrahelical domain of the CBA0mod aptamer above.

**Figure 7.**
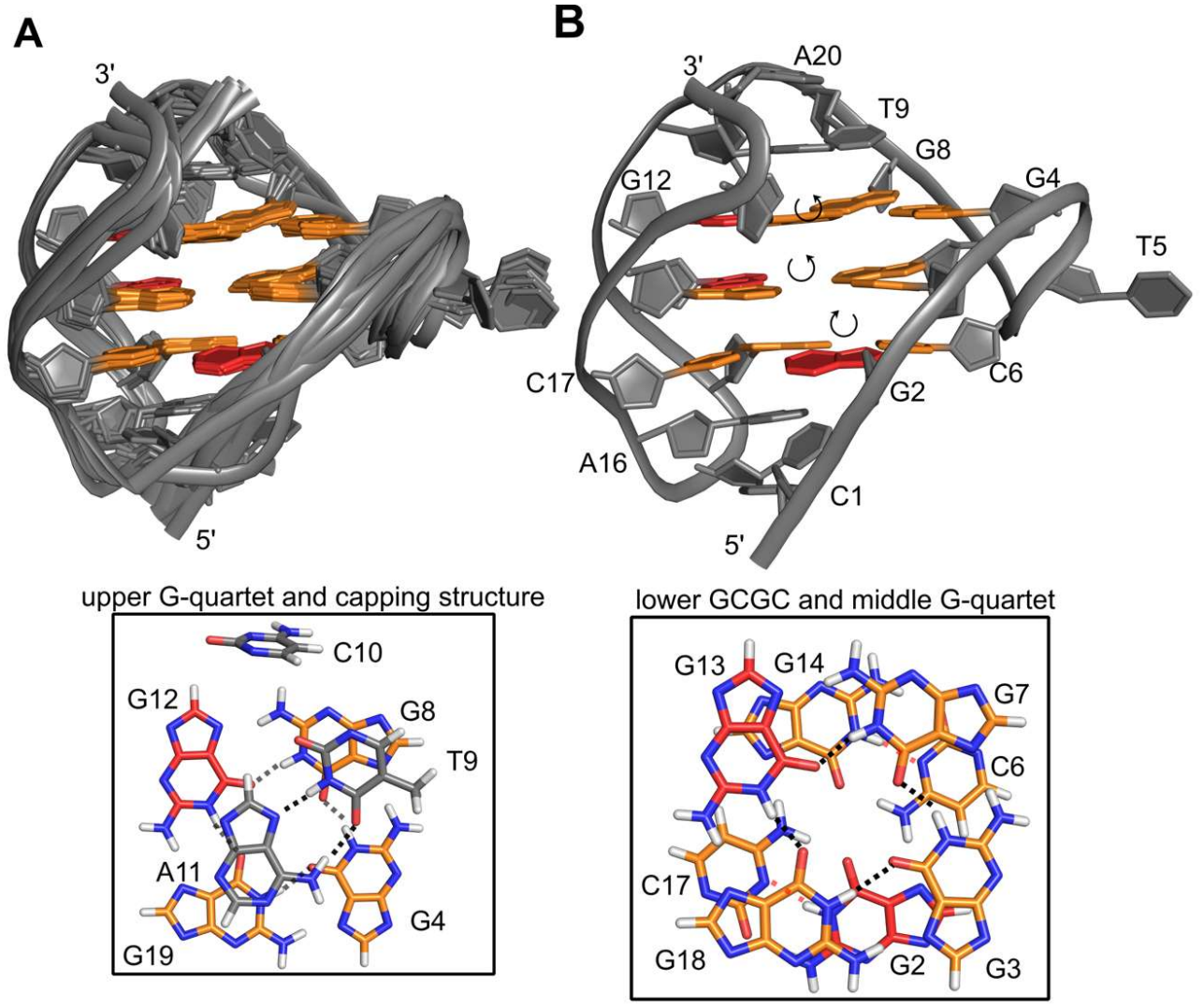
(A) Superposition of 10 calculated structures and (B) the lowest-energy structure of StrNBC and the inlets, showcasing the arrangement of the tetrads and the capping structure above the upper tetrad. Red and orange colors highlight *syn* and *anti* dG/dC residues within the tetrad core. Arrows for clockwise and counterclockwise tetrad polarity are given.

Additional stabilization is provided by capping structures from loop residues stacking on the tetrad. In particular, a T9:A11 Hoogsteen pair in the 2^nd^ loop can be observed in 10 out of 10 lowest-energy structures (**Figure 7B**). These capping structures, together with the 3’-overhang, are located above and cover G8, G12, and G19 residues, but not G4, explaining the results obtained from the CLEANEX experiment (**Figure 6C & 7B).** Similar T:A base pairing interactions involving lateral loop residues have been observed in human telomeric G4 structures (TTA loop) and also in structures containing a lateral ‘snapback loop’ that spans a G4-wide groove (49, 56). Finally, all nucleosides displayed a south sugar puckering preference, in line with the conformational preferences observed from the DQF-COSY analysis (**Figure S31 & S32**).

The relative alignment of the G:C:G:C tetrad provides a distinguishing feature. Related G:C:G:C tetrads comprising two Watson-Crick G:C pairs have been determined in a dimeric DNA quadruplex, providing a precedent for incorporating mixed base-pair tetrads into quadruplex structure (60). Borrowing the term developed by D.J. Patel, based on the relative major-groove alignment of the G:C pairs, the G:C:G:C tetrad in both the codeine aptamer and current StrNBC adopts a ‘direct alignment’. Indeed, the ‘direct’ G:C:G:C tetrad can be distinguished from the ‘slipped’ G:C:G:C tetrad due to the absence of an NOE cross-peak from, for instance, C6-H41 to G2-H8 in StrNBC (the non-Watson-Crick pair in the G:C:G:C tetrad) (**Figure S33**, including the comparison between ‘direct’ and ‘slipped’ G:C:G:C tetrad arrangements).

Beyond their relative alignment, the two G:C pairs occupy distinct grooves defined by the underlying G-tetrad arrangement. The G14:C6 Watson-Crick base pair bridges the wide groove formed by the second and third columns of the underlying two G-tetrads. The backbone separation across this wide groove provides a close match to the minor-groove width of a Watson-Crick base pair, allowing a smooth backbone helical progression within the second and third columns without local distortion. This geometric correspondence is reminiscent of the matching groove dimension between the duplex minor grooves and the G4 wide grooves observed in QD hybrid structures (9, 12). In contrast, the G2:C17 Watson-Crick base pair spans the medium groove of the quadruplex domain (**Figure 6F** for clarity in the schematic). Also, G2 adopts a *syn* glycosidic conformation, which accommodates the backbone geometry required for Watson-Crick pairing within the parallel-stranded arrangement, a solution reminiscent of the adoption of *syn* dGs in Z-DNA (61, 62). Such an arrangement is also found in the tetrahelical domain of the CBA0mod aptamer (**Figure 3E** for the schematic). Although *syn* dG participating in Watson-Crick pairing is not unprecedented, its role in spanning the medium groove of the G-tetrad for the G2:C17 pair, alongside the G14:C6 pair bridging the wide groove, illustrates how the pG4 scaffold accommodates G:C base pairs across distinct groove geometries. This structural adaptability suggests that pG4 formation may be compatible with a broader range of quadruplex topologies.

Finally, unrestrained MD simulations were performed to assess the structural persistence of the CBA0mod aptamer and StrNBC NMR structures. Despite observed loop and overhang/terminus dynamics, both systems retained overall pG4-H1 topology, including the quadruplex-triplex hybrid architecture and the codeine binding site in the CBA0mod aptamer. The final MD-derived conformations also remained in good agreement with the experimental NOE distance restraints. (Detailed analyses are provided in **Supporting Information, Figure S34-S44**).

### G:C:G:C tetrad integration defines the pseudo-G4 scaffold

Previously, three monomolecular structures comprising two G-tetrads stacked with a G:C:G:C tetrad have been reported in chair-type (2+2) antiparallel G4s derived from human telomeric (PDB 2KM3), PIM1 sequences (PDB 7CV4), and the intron of the *NOP56* oncogene (PDB 8XGP) (63–65). Although the latter was described as a non-canonical G4, these structures were not deemed a distinct structural class. As the two-layered G4s are energetically less favorable than the more commonly observed three-layered G4s, the formation of the G:C:G:C tetrad can be interpreted as an auxiliary capping structure element created from the two lateral loops that helps to stabilize the G4 (4). Our CBA0mod and StrNBC structures reveal a decisive role of the G:C:G:C tetrad. The first ‘propeller’ loop of the CBA0mod structure connects a 3’-G of the first column to the 5’-C of the adjacent column, indicating that the G:C:G:C tetrad is not a mere capping structure, but is integrated with the tetrad core itself in a fundamentally different structural class: **the pseudo-G4**.

Importantly, these previously reported (2+2) antiparallel pG4 structures are not topologically equivalent despite sharing a chair-type classification. In PDB 2KM3, the ‘slipped’ G:C:G:C tetrad occupies the upper tetrad, whereas in PDB 7CV4, it is located at the bottom tetrad. Both structures were solved in potassium solution. In 8XGP, though, the G:C:G:C tetrad is located at the upper tetrad but adopts a ‘direct’ G:C:G:C tetrad arrangement, the same alignment as in our current structures, while both were solved in sodium solution (**Figure S33 & S45)**. Indeed, cation identity has been shown to influence G:C:G:C tetrad alignment: direct and slipped G:C:G:C tetrad alignments have been observed in Na^+^ and K^+^, respectively (PDB 1A8N & 1A8W) (66, 67). Separately, the lateral-loop progression varies among these chair-type structures, with either clockwise +(lll) or counterclockwise –(lll) arrangements (**Figure S45)**. The polarity of the G:C:G:C tetrad is another distinguishing feature, with the minor groove of the Watson-Crick pairs aligning with the G4 wide groove. These comparisons highlight structural variability in tetrad placement and alignment, which can couple with loop progression in G:C:G:C-containing quadruplexes.

The cation-dependent alignment of G:C:G:C tetrad may help to rationalize why the codeine aptamer and StrNBC fold properly under Na^+^. However, these observations do not exclude pG4 formation under K^+^ conditions. Rather, competing non-pG4 structures may be preferentially stabilized, such as the G4 itself under K^+^ conditions, and limit the equilibrium population of pG4. The PIM1 QD hybrid provides a relevant example of such competition, where the conventional three-layered tetrad G4 (PDB 7CV3) predominates over the pG4 structure (PDB 7CV4) (64). Overall, the defining feature of this distinct pseudo-G4 is not simply the presence of a G:C:G:C tetrad, but also its integration into the quadruplex core through the specific arrangement of strand connectivity and loop progression, including the type of cation it uses.

### Occurrence of pG4-H1 compatible motifs in the human genome

Of note, StrNBC was not identified through a targeted motif search but emerged coincidentally from a bacterial genome. Its sequence displays a highly favorable arrangement of tetrad-forming residues and loop composition that collectively support the pG4-H1 formation. Motivated by previously characterized antiparallel quadruplex topology in human genomic sequences that are compatible with the pG4 concept, we further searched the GRCh38.p14 assembly for putative pG4-H1-forming sequences.

Motif search was done using regular expressions with constrained loop compositions designed to favor the pG4-H1 folding over canonical G4 formation of potentially other pG4 topologies (hybrid-2, for instance) as described in the **Supporting Information (Figure S46)**. We identified four genomic candidate sequences for experimental screening. Among these, 1D ^1^H NMR, supported by CD, showed that only one sequence (a predicted distal enhancer in chr14) displayed a characteristic pG4-H1 imino proton fingerprint, consisting of 8 imino proton resonances in the non-canonical region and two peaks at around ∼13 ppm corresponding to Watson-Crick base pairs (**Figure S46 & S47**).

The identification of a genomic candidate highly likely to form pG4-H1 topology provides another proof of principle that this architecture can arise beyond the codeine aptamer sequence. At the same time, this experimental screening of four genomic candidates suggests that satisfying the primary sequence motif alone is not sufficient to guarantee the pG4-H1 formation. Additional sequence determinants, particularly the precise loop composition and the impact of flanking sequences, can play important roles in directing this pG4 folding. Even for canonical G4s, where years of work have been devoted to understanding loop effects, the sequence-structure relationship is still not fully resolved (68–70). In the context of G4 folding, minimal substitutions outside the G-tracts can also redirect folding into completely different G4 topologies (71), demonstrating the current limits of reliable sequence-based prediction. Although long loops generally reduce the stability of canonical G4s (72), several G4 structures containing long, yet well-defined loop arrangements have been reported (73–75). Therefore, the stringent loop constraints applied in the present genomic search should not be interpreted as excluding the existence of pG4-H1 structures with longer or more elaborate loop architectures. Systematically defining pG4-forming sequence space requirements will require a broader structural investigation beyond the scope of the present study.

Finally, the four genomic candidates together with StrNBC were titrated with 1 eq. codeine. None of the sequences exhibited ligand-induced changes in the imino proton region. Instead, signals that seem to be from the aromatic protons of the free codeine resonance can be observed in all 5 sequences added with codeine (**Figure S48**), indicating that the pG4 architecture alone is insufficient to confer codeine recognition. While the pG4 and the triplex may act as a building block/structural scaffold necessary for aptamer formation, it is the aptamer’s highly specific, unique three-dimensional binding pocket that confers selective ligand recognition. This contrasts with a simple aptamer such as the thrombin-binding aptamer (TBA) that folds into a two-layered antiparallel G4. The G4 core of the TBA can accommodate structurally unrelated small molecules that prove to directly compete with thrombin binding (PDB 7V3T) (76). We emphasize that structural motifs alone should not be regarded as synonymous with aptamer function.

## Conclusion

In summary, we outlined a strategy for rational optimization of the codeine aptamer and established the structural and thermodynamic basis of codeine recognition through an integrated NMR and biophysical investigation. The aptamer adopts a quadruplex-triplex hybrid architecture in which the tetrahelical domain corresponds to a previously unrecognized pseudo-G4 (pG4) fold with a hybrid-1-like loop progression (pG4-H1). Codeine is captured in a unique binding pocket within the quadruplex-triplex interface.

Beyond the codeine aptamer itself, we identified the pG4-H1 topology as an independently accessible nucleic acid fold through structural characterization of the minimal StrNBC construct. These findings establish pseudo-G4 as a distinct structural motif. Given the structural diversity already known for canonical G4s, it is conceivable that pG4-H1 represents only one member of a broader family of pseudo-G4 structures. Whether analogous hybrid-2, parallel, antiparallel basket-type, or other known G4 topologies can likewise be accommodated by the pG4 scaffold remains an intriguing question for future investigation.

This case also highlights the importance of rigorous and critical evaluation of research in the aptamer field, where concerns over reproducibility have led to the development of dedicated guidelines for reporting and reviewing aptamer studies (77). While such guidelines provide an important framework for reporting (78, 79), compliance with a content checklist alone cannot substitute for critical assessment of the generated data. The original authors should be credited for identifying the codeine aptamer sequence through SELEX. However, beyond inadequate interpretation of the NMR data, molecular docking in their studies readily produced plausible ligand poses despite an inaccurate structural model, underscoring that docking cannot substitute for experimental validation (80). Similar caution is warranted for their thermodynamic analyses, where the reported *K*_D_ values are in conflict with the calculated free energies of binding. Taken together, these considerations underscore the responsibility of authors and reviewers alike to critically interrogate the data and not rely solely on completeness of reporting.

The present findings also have implications for structure-guided sequence design. Although structurally biased aptamer libraries can provide an effective framework for sequence generation (15), they remain inherently constrained by the structural repertoire already known *a priori*. Our identification of the pG4 structure demonstrates that previously unrecognized nucleic acid folds can also contribute to aptamer structure and function. Moreover, the cation-dependent G:C:G:C tetrad alignment highlights that sequence alone is insufficient to predict structural outcomes. More broadly across nucleic acid research, sequence-based structural hypotheses should not be conflated with experimentally established structures, and structural interpretations should not be limited to familiar structural classes. Continued experimental discovery of nucleic acid folding landscapes remains essential, benefiting not only future aptamer engineering but also our understanding of DNA structural diversity.

## Data Availability

Atomic coordinates, NMR restraints, and the NMR chemical shifts for the codeine aptamer CBA0mod (PDB ID 32XX, BMRB ID 35081) and the pseudo-G4 structure from the StrNBC sequence (PDB ID 32YA, BMRB ID 35082) have been deposited in the Protein Data Bank and the Biological Magnetic Resonance Bank. Raw data can be accessed in the EU repository Zenodo upon request (10.5281/zenodo.21930900).

## Supporting Information

Supporting Information is available at NAR Online. Additional citations are referred to in the Supporting Information (81–91).

## Author contribution statement

Conceptualization: YMV & JCM. Data curation: YMV. Supervision: JCM & PEJ. Funding acquisition: YMV, PEJ, & JCM. Investigation: YMV. Methodology: YMV & JCM. Validation: EHPC & PEJ. Writing: YMV & JCM. Review & editing: YMV, EHPC, PEJ, & JCM.

## Acknowledgments

This research was funded by UGent Special Research Fund (BOF.BAF.2024.0190.01) and Research Foundation Flanders (FWO 12A9Z26N, where YMV is a recipient). PEJ was supported by a grant from the Natural Sciences and Engineering Research Council (NSERC) of Canada. We are grateful for the access given to the UV and CD spectrometer by Prof. Annemieke Madder. We thank Prof. Savvas E. Savvides and Dr. Kenneth Verstraete for granting access to the ITC. Codeine and Morphine.HCl are courtesy of Prof. Karolien De Wael. NMR spectrometers are part of the NMR Expertise Centre (NMREC) at Ghent University. YMV personally thanks Dr. Jonathan Dickerhoff for providing the original scripts for structure calculation and refinement, which were adapted for this work.

