## Supporting Information for "A novel quadruplex-triplex hybrid structure in a codeine aptamer defines an uncharted pseudo-G-quadruplex scaffold"

*Corresponding author email: lie.vianney@ugent.be; jose.martins@ugent.be

### Table of Contents



| | |
|---|---|
| Table of contents | 2 |
| Additional details for materials and methods | 5 |
| **Figure S1.** 1D $^1H$ NMR spectra of CBA1 and CBA0mod in different sample conditions | 10 |
| **Figure S2.** 1D $^1H$ NMR spectra of CBA1, both apo and 1 eq. added codeine | 11 |
| **Figure S3.** CD spectra of codeine and codeine aptamer derivatives | 12 |
| **Figure S4.** 1D $^1H$ NMR spectra of codeine aptamer derivatives in the absence of codeine | 13 |
| Spectral assignment of codeine in $D_2O$ | 14 |
| **Table S1.** Chemical shift list of unprotonated codeine in $D_2O$ | 15 |
| **Figure S5.** NMR spectra for the proton assignment of codeine in $D_2O$ | 16 |
| **Figure S6.** NMR spectra for the $^{13}C$ assignment of codeine in $D_2O$ | 17 |
| Spectral assignment of codeine in aqueous buffer at neutral pH | 18 |
| **Table S2.** Chemical shift list of protonated codeine in aqueous buffer | 19 |
| **Figure S7.** NMR spectra for the proton assignment of codeine in aqueous buffer | 20 |
| **Figure S8.** 2D $^1H$-$^{13}C$ spectra of codeine in aqueous buffer at neutral and basic pH | 21 |
| Spectral assignment of CBA0mod-bound codeine | 22 |
| **Table S3.** Chemical shift list of CBA0mod-bound codeine | 23 |
| **Figure S9.** 2D $^1H$-$^1H$ EASY-ROESY spectrum of CBA0mod + 3 eq. codeine and multiplicity-edited HSQC spectrum of CBA0mod + 1 eq. codeine | 24 |
| **Figure S10.** Portions of 2D $^1H$-$^1H$ NOESY and DQF-COSY spectra for bound codeine assignment | 25 |
| Spectral assignment of codeine-bound CBA0mod | 26 |
| **Table S4.** Chemical shift list of codeine-bound CBA0mod | 29 |
| **Figure S11.** Superposition of 2D $^1H$-$^1H$ NOESY and DQF-COSY spectra to establish the codeine-bound CBA0mod assignment starting point | 30 |
| **Figure S12.** Portions of 2D $^1H$-$^1H$ NOESY spectrum for codeine-bound CBA0mod spectral assignment | 31 |
| **Figure S13.** Portions of 2D $^1H$-$^1H$ NOESY, DQF-COSY, Clean-TOCSY, and HSQC for A13 backbone assignments | 32 |
| **Figure S14.** Portions of 2D $^1H$-$^1H$ NOESY and DQF-COSY for codeine-bound CBA0mod sugar pucker analysis | 33 |
| **Figure S15.** Portions of 2D $^1H$-$^1H$ NOESY for codeine-bound CBA0mod imino proton spectral assignment | 34 |
| **Figure S16.** Portions of 2D $^1H$-$^1H$ NOESY to show codeine-CBA0mod imino proton NOE contacts | 35 |
| **Figure S17.** Conformational wheel for the 10 calculated structures CBA0mod backbone torsion angle | 36 |

**Figure S18.** Cartoon depiction of CBA0mod structure to relative orientation of G16 and A17, as well as the quadruplex and triplex domains 37

**Figure S19.** 1D $^1H$ NMR spectra of CBA0mod-G4sub variant 38

**Table S5.** NMR restraints and structural statistics for CBA0mod aptamer and StrNBC 39

**Figure S20.** Exemplary ITC thermogram of CBA0mod and CBA1 to show the impact of magnesium addition in the ITC 40

**Figure S21.** 1D $^1H$ and CLEANEX spectra of CBA0mod in 110Na and 110Na10Mg 41

**Figure S22.** 1D $^1H$ NMR spectra of CBA0mod titrated with codeine or morphine 42

**Figure S23.** Representative ITC thermogram of various codeine aptamer variants titrated with codeine or morphine 43

**Figure S24.** Schematic structures of CBA aptamer variants used in the ITC experiments 44

**Figure S25.** Thermal difference spectra of StrNBC 45

**Figure S26.** Representative UV melting curves of StrNBC 46

**Figure S27.** 1D $^1H$ NMR spectra of StrNBC titrated with its’ complementary strand 47

**Figure S28.** 1D $^1H$ NMR spectra of StrNBC at different temperatures 48

Spectral assignment of StrNBC 49

**Table S6.** Chemical shift list of StrNBC 51

**Figure S29.** Superposition of 2D $^1H$-$^1H$ NOESY, DQF-COSY, and TOCSY spectra to establish StrNBC starting point 52

**Figure S30.** Portions of 2D $^1H$-$^1H$ NOESY for StrNBC spectral assignment 53

**Figure S31.** Portion of 2D $^1H$-$^1H$ NOESY and DQF-COSY for StrNBC sugar pucker analysis 54

**Figure S32.** Conformational wheel for the 10 calculated structures StrNBC backbone torsion angle 55

**Figure S33.** Portions of CBA0mod and StrNBC NOESY spectrum to distinguish ‘direct’and ‘slipped’G:C:G:C tetrad 56

Unbiased MD analysis for CBA0mod lowest-energy structure 57

**Figure S34.** MD simulation of the lowest-energy structure of the CBA0mod:codeine complex 58

**Figure S35.** Positional RMSD of the sodium ions during CBA0mod:codeine complex MD simulation 59

**Figure S36.** Glycosidic torsion angle analysis from the MD trajectory of the CBA0mod:codeine complex 60

**Figure S37.** Sugar pucker analysis from the MD trajectory of the CBA0mod:codeine complex 61

**Figure S38.** Intramolecular hydrogen bond analysis from the MD trajectory of the CBA0mod:codeine complex structure 62

**Figure S39.** Codeine-DNA hydrogen bond analysis from the MD trajectory of the CBA0mod:codeine complex structure 63

Unbiased MD analysis for StrNBC lowest-energy structure 64

**Figure S40.** MD simulation of the lowest-energy structure of the StrNBC NMR structure 65

**Figure S41.** Positional RMSD of the sodium ions during StrNBC NMR structure MD simulation 66

**Figure S42.** Glycosidic torsion angle analysis from the MD trajectory of the StrNBC NMR structure 67

**Figure S43.** Sugar pucker analysis from the MD trajectory of the StrNBC NMR structure 68

**Figure S44.** Hydrogen bond analysis from the MD trajectory of the StrNBC NMR structure 69

**Figure S45.** Overview of existing pseudo-G4 structures 70

**Figure S46.** Sequence-motif search and 1D $^1H$ NMR screening of four pseudo-G4 candidates 71

**Figure S47.** CD spectra of four pseudo-G4 candidate sequences from the human genome 72

**Figure S48.** 1D $^1H$ NMR spectra of free and codeine-added StrNBC and the four putative pseudo-G-quadruplex forming sequences 73

**References** 74

### Additional details for the materials and methods

#### Isothermal titration calorimetry (ITC) from independent validation

All aptamers were obtained from Integrated DNA Technologies (IDT, Coralville, Iowa) as a lyophilized powder and used without further purification. Salts and buffer reagents were obtained from BioShop. All small molecule ligands were obtained from Supelco. Binding experiments were performed at 25 °C with the aptamer concentration set at 25 $\mu$M and the small molecule ligand concentration at 400 $\mu$M. The buffer condition is 20 mM sodium phosphate buffer, 90 mM NaCl, and 10 mM $MgCl_2$, at pH 6.6 for ITC measurements. DNA samples were dissolved in distilled deionized $H_2O$ ($ddH_2O$), exchanged three times using a 3k Da molecular weight cut-off concentrator with 1 M NaCl, and washed three times with distilled deionized $H_2O$. The concentrations of the aptamers were determined by measuring the $OD_{260}$ in a UV-Vis spectrometer using extinction coefficients provided by IDT.

ITC was performed using a MicroCal VP-ITC instrument. All aptamer samples were heated in a boiling water bath for 1 minute and cooled in an ice water bath for 5 minutes prior to use in a binding experiment as this allows the DNA aptamer to anneal in an intramolecular fashion. Samples were degassed to remove any bubbles before setting up the experiment with a MicroCal Thermo Vac unit. Titrations were performed with the aptamer samples in the cell and the ligand as the titrant was loaded in the syringe.

A typical binding experiment consisted of 19 successive injections spaced every 180 sec, where the injection was 2 μL, and the duration was 4 and 8 sec for codeine and 10 sec for morphine. Data analysis is performed with a software named MicroCal PEAQ-ITC Analysis Software, and it normalizes the heat of binding with respect to ligand concentration. The software automatically sets the baseline and integrates every peak from the baseline, but manual integration is needed, as sometimes the software integration is not performing optimally. The heat of dilution should then be subtracted to fit the data to the appropriate binding model. Afterwards, the integrated data can be used to analyze the value of n, $K_a$, and $\Delta H$ by least-squares minimization using software supplied by the manufacturer.

#### NMR spectroscopy

All experiments were performed on 5 mm Norell™ or Hilgenberg NMR tubes. For experiments done in aqueous buffer systems (90% buffer in $H_2O$/10% $D_2O$ ($D_2O$ from Eurisotop, D214H), samples were prepared in the buffer conditions and concentrations specified in the text and supplemented with 0.44 % ($^v/_v$) 5 mM DSS-$d_6$ in water (2 µL) as an internal chemical shift reference. Unless otherwise stated, DNA samples were annealed through the fast-annealing procedure.

Codeine (20 mM) spectra in 100% $D_2O$ (Eurisotop, D214H) were recorded on a 400 MHz Bruker Avance Neo equipped with a 5 mm Prodigy® BBO cryoprobe. 1D $^1H$ (*zg30*, 1 s relaxation delay) experiments and $^{13}C$ experiments (attached proton test *jmod*, optimized for $^1J_{CH}$ = 145 Hz, 2 s relaxation delay) were recorded using 60k data points, and the FID was processed with an exponential window function. 2D homonuclear experiments (COSY (*cosygpppqf*, 1 s recycle delay) and 600 ms mixing time NOESY *noesygpphpp*, 1.5 s recycle delay) were acquired with a 13 and 12 ppm spectral width in the F1 dimension, respectively, and recording 2K x 128 data points. The FIDs were further multiplied with a quadratic cosine window function and subsequently zero-filled to 2K x 2K data points. 2D $^{1}H$-$^{13}C$ multiplicity-edited HSQC (*hsqcedetgpsisp2.3,* optimized for $^{1}J_{CH}$ = 145 Hz) was acquired with a 165 ppm spectral width in the indirect dimension, a 2K x 128 data points, and a recycle delay of 1.5 s. HMBC (*hmbcetgpl3nd* optimized for $^{n}J_{CH}$ = 8 Hz while suppressing coupling constant evolution between 120-170 Hz) was done with a 220 ppm spectral width in the indirect dimension, 2K x 256 data points, and a 1 s recycle delay. FIDs from both HSQC and HMBC experiments were processed with a quadratic cosine window function and further zero-filled to 2K x 1K data points. Additional confirmation of the basic codeine state was obtained by recording 1D $^{31}P$ *zgpg30* experiment (2 s relaxation delay) on a 500 MHz Bruker Avance III equipped with a 5 mm dual-channel BBFO iProbe (data not shown). Similarly, morphine 1D $^{1}H$ spectra (*zg30)* were recorded at 400 MHz NMR (in $D_2O$) and on a 500 MHz Bruker Avance III equipped with 5 mm dual-channel BBI-type probeheads (*zgesgp*, 1 s relaxation delay, both in 100% $D_2O$ and in 110Na+10Mg buffer pH 6.6).

All other experiments involving DNA were run on a Bruker Avance II or Avance Neo 700 MHz spectrometer equipped with a $^{1}H$/$^{19}F$/$^{13}C$/$^{15}N$ proton-optimized triple resonance Prodigy® cryoprobehead with a z-gradient. For experiments in aqueous buffer (90% $H_2O$/10% $D_2O$ solvent system), 1D $^{1}H$ experiments were recorded using an excitation sculpting water suppression (1) scheme, 60k data points, a 1 s relaxation delay, and the FID was processed with an exponential window function. In addition, 1D CLEANEX experiments (*zgcxesgp*, 5-500 mixing times, 8K FID points, exponential apodization) were done to distinguish labile protons that are either solvent-accessible or protected in the bulk water (2).

A series of 2D homonuclear experiments in an aqueous buffer system were recorded, such as DQF-COSY (*cosydfesgpphpp*), TOCSY (*dipsi2esgpph*), NOESY (*noesyesgpph),* and ROESY (*roesyadesjsph*). DQF-COSY experiments were acquired with a 11.2(codeine)/11.7 ppm (CBA0mod and StrNBC) spectral width in the F1 dimension, 4K x 128/256/320 data points, 1 s (for StrNBC) or 1.2 s (for CBA0mod) relaxation delay. TOCSY experiments (60 and 120 ms mixing times for CBA0mod, 80 ms mixing time for StrNBC) were recorded with a spectral width of 11 ppm (for CBA0mod) or 10 ppm (for StrNBC), 2K x 256 data points, and 1 s relaxation delay. NOESY experiments (60, 150, 250 ms mixing times for DNA, and an additional 600 ms mixing time for codeine) were recorded with a 22.3 ppm (CBA0mod), 18.8 ppm (StrNBC), or 11.2 ppm (codeine) spectral width in the F1 dimension, 4K x 256/512/600 data points, 1 s (for codeine and StrNBC) or 1.2 s (for CBA0mod) recycle delay. EASY-ROESY(3) experiments employing 45 $^{o}$ tilt angle and either 60 or 200 ms mixing times were done with a 19.8 ppm in the F1 dimension, a 4K X 512 data points, and a 1 s relaxation delay. All FIDs were processed with an exponential window function and zero-filled to 4K x 2K (NOESY), 2K X 1K (TOCSY and EASY-ROESY), or 4K X 1K (DQF-COSY) prior to Fourier transformation. Of note, only the negative-phase peaks in the NOESY spectra involving DNA samples are shown to simplify representation (with a note that in Topspin, both diagonal and NOE cross peaks are directly processed with a positive sign).

2D $^{1}H$-$^{13}C$ HSQC (*hsqcetgpsisp2*) and multiplicity-edited HSQC (*hsqcedetgpsisp2.3)* were recorded for the DNA system and codeine, respectively. HSQC spectra were acquired with a 38 ppm spectral width in the indirect dimension, 4K X 256/400 data points, and either 1 s (for codeine and StrNBC) or 1.2 s (for CBA0mod) recycle delay. For codeine assignment in aqueous buffer, multiplicity-edited HSQC were recorded with a 2K x 128 (90 ppm spectral width in the F1 dimension) or 2K x 24 data points (60 ppm spectral width in the indirect dimension), a 1 s relaxation delay. FIDs were processed with a quadratic cosine window function and zero-filled to 4K X 512 points (HSQC) or 4K X 2K points (multiplicity-edited HSQC). Long-range $^{1}H$-$^{13}C$ correlations between guanine H8/H1 and C5 were obtained using a modified jump-return HMBC experiment derived from a *hmqcph11* experiment (4). The pulse sequence employed optimized long-range delays corresponding to $^{n}J_{CH}$ = 25 Hz (for CBA0mod) or 20 Hz (for StrNBC) and a single-bond suppression optimized for $^{1}J_{CH}$ = 220 Hz. The long-range evolution delay was shortened to account for transverse relaxation. HMBC experiment recorded 4K x 28/32 data points for a 10 ppm (StrNBC) or 12 ppm (CBA0mod) spectral width, a relaxation delay of 1.2 s, and the FIDs were further processed with a quadratic cosine window function and zero-filled to 4K X 1K data points.

To prepare samples at 100% $D_2O$ solvent system, NMR samples in aqueous buffer were lyophilized and reconstituted in $D_2O$ (Eurisotop, D124B). All experiments in D2O employed a 1 s relaxation delay. 1D 1H experiments were done either with presaturation (*zgpr*) or excitation sculpting (*zgesgp*) water suppression scheme with the identical acquisition and processing parameters as written above. Similarly, a series of 2D $^{1}H$-$^{1}H$ experiments was performed. DQF-COSY (*cosydfphpr*) spectrum was acquired with a 11.7 ppm spectral width in the F1 dimension, recording 4K x 256 data points. TOCSY (*dipsi2gpphpr*, 80 and 200 ms mixing times) and Clean-TOCSY (*clmlevphpr*, 40 loops, 153 ms mixing time) (5) were acquired by recording 2K X 256 data points for a 11.7 ppm spectral width in the indirect dimension. NOESY (*noesyphpr,* 200 ms mixing time) experiments were done on a 12.3 ppm spectral width in the F1 dimension and 4K x 480 FID points. FIDs were multiplied by a quadratic cosine window function and zero-filled to 4K x 2K (NOESY), 4K X 1K (DQF-COSY), and 1K X 1K (TOCSY and Clean TOCSY).

Additional $^{1}H$-$^{13}C$ HSQC and multiplicity-edited HSQC experiments were recorded after samples were transferred to 100% $D_2O$. HSQC experiments recorded 4K x 200 FID points for a 38 ppm spectral width in the F1 dimension, while the multiplicity-edited HSQC spectrum was acquired with an 85 ppm spectral width in the indirect dimension and 2K x 208 data points. FIDs were processed using the same procedures described above. Additionally, long-range $^{1}H$-$^{13}C$ correlations between H8/H2 to C4 of adenine (6) were obtained using an HMBC experiment (*hmbcetgpl2nd.2*) optimized for $^{n}J_{CH}$ = 9 Hz and a single bond suppression within $^{1}J_{CH}$ = 120 -180 Hz. HMBC spectra were acquired 4K x 64/72 data points for 20 ppm (StrNBC) or 25 ppm (CBA0mod) spectral width in the F1 dimension. FIDs were processed with a quadratic cosine window function and zero-filled to 4K X 1K before Fourier transformation.

All spectra were referenced to DSS both directly (for $^{1}H$) and indirectly for $^{13}C$ (DSS) with a multiplication factor of 0.25144953 (7). Spectra were processed in Topspin 4.5.0 and analyzed in CcpNMR V3.2.2 (8). Finally, the number of transient scans (NS) is not explicitly written in this NMR methodology, as it was adjusted empirically according to sample concentration, magnetic field strength, probe sensitivity, and the desired S/N ratio. In general, 16-64 NS were adequate for 2D $^1H$-$^1H$ measurements, about ~128 NS for the HSQC, > 256 scans for the multiplicity-edited HSQC with the DNA, 500-1K scans for the HMBC for adenine H8-H2 correlation with C4, and > 3K scans for HMBC targeting the weak long-range guanine H8/H1 correlation through C5.

#### Structure calculations and restrained molecular dynamics

Restraints were categorized as follows. For the DNA, distances for non-exchangeable protons were set to 2.9 ± 1.1 Å for strong cross-peaks, 4.0 ± 1.2 Å for medium intensity cross-peaks, 5.5 ± 1.5 Å for weak cross-peaks, and 6.0 ± 1.5 Å for very weak cross-peaks, while exchangeable protons, distances were fixed to 2.9 ± 1.1 Å for strong cross-peaks, 4.0 ± 1.2 Å for medium intensity cross-peaks, 5.0 ± 1.2 Å for weak cross-peaks, and 6.0 ± 1.2 Å for very weak cross-peaks. A distance of 5.0 ± 2.0 Å was used for overlapped peaks. Distance restraints involving intermolecular DNA-codeine are as follows: 2.9 ± 1.1 Å for strong cross-peaks, 4.0 ± 1.5 Å for medium-intensity cross-peaks, 5.5 ± 1.5 Å for weak cross-peaks, 6.0 ± 1.5 Å for very weak cross-peaks, and 5.0 ± 2.0 Å for ambiguous peaks. Torsion angles $\chi$ were set to anti (170º - 310º) or *syn* ($25^o$ - $95^o$). Sugar puckers that can be derived using a DQF-COSY experiment were fixed to a south conformation with a pseudorotation angle of 144º – 180º. Empirical hydrogen bond-based distances were employed for the two G-tetrads, all G:C and A:T Watson-Crick base pairs, and the triplex-forming sequence in Hoogsteen fashion (C:G-G and T:A-A). For the T27 that is involved in a T:A-T triplet, restraints were set only for N3-H3 to adenine N7 to not be biased first on whether it will be a Hoogsteen or reverse Hoogsteen bonding. Planarity restraints were added for the two G-tetrads and all of the Watson-Crick base pairs. Note that no planarity is imposed to deliberately create a planar GCGC tetrad. Also, no planarity restraint is given involving the triplex-forming strand.

300 starting structures were generated by Xplor-NIH 3.11.1 with a simulated annealing protocol employing distance, glycosidic torsion angle, hydrogen bond, and planarity restraints (9). 100 structures were selected based on ‘n’ number of NOE-based distance restraint violations above 0.5 Å. For refinement in Amber, a force field needs to be defined. DNA parametrization was done with the parmbsc0 force field with the OL21 modification (10). The protonated codeine input structure is taken from the Crystallography Open Database (COD ID 1517279) (11). For ligand parametrization, geometry optimization and partial atomic charges of codeine were calculated with the Hartree-Fock method and a 6-31G* basis set. The codeine force field is adapted from the GAFF2 force field. These ligand parametrization steps were done in the PyRed web server (12).

Structural refinement was done in the Amber24 package with GPU-accelerated conventional MD (13). Using 100 structures from the calculated structure as input, a 200 ps simulated annealing protocol was performed as follows. The temperature was held for 5 ps at 300 K, followed by heating to 1000 K for 45 ps. The temperature was held at 1000 K for 50 ps, followed by cooling down to 100 K during 90 ps. This was followed by another cooling step from 100 K to 0 K for 10 ps. Temperature was controlled with a Langevin thermostat. During the simulation, restraints were applied, i.e., NOE-based distance restraints (40 kcal/mol), hydrogen bond distance restraints (50 kcal $mol^{-1}$ $Å^{-2}$), dihedral angle restraints (200 kcal $mol^{-1}$ $rad^{-2}$), planarity restraints (50 kcal $mol^{-1}$ $Å^{-2}$), and chirality restraints for the DNA backbone (10 kcal $mol^{-1}$ $rad^{-2}$).

For refinement in water, two sodium ions were initially added at each center of the tetrad plane. This placement was used as a computational initialization strategy for G4 simulations to neutralize the negative electrostatic potential of the G-tetrads channel based on structural studies on G4s (PDB 352D & PDB 1JB7) (14, 15) and does not imply experimentally resolved ion occupancy. A truncated octahedron box of OPC water (16) with a thickness of 12 Å was added, followed by neutralization with sodium ions and the addition of $Na^+$ and $Cl^-$ ions to create a salt strength of ~90 mM (14 ion pairs for CBA0mod, 7 ion pairs for StrNBC). Here, only NOE-based distance and hydrogen bond restraints with restraint energies of 15 and 25 $kcal·mol^{-1}·Å^{-2}$, respectively, were applied. The simulation was done first by applying minimization with 500 steps of steepest descent and 500 steps of conjugate gradient methods. During minimization and subsequent equilibration steps, the DNA and PNA were held fixed with a force constant of 25 kcal $mol^{-1}$ $Å^{-2}$. The equilibration of the solvent, ions, and the PDC-PEG was done by first heating the system from 100 K to 300 K in 20 ps under constant volume, followed by equilibration under constant pressure of 1 atm with decreasing energy restraints of 5, 4, 3, 2, 1, and 0.5 $kcal·mol^{-1}·Å^{-2}$. A 5 ns final simulation was done at 1 atm and 300 K. After the simulation, the trajectory was stripped of water and ions, averaged for the last 500 ps, and further minimized with 500 steps of steepest descent and 500 steps of conjugate gradient algorithms in explicit solvent to yield the 10 lowest-energy structures.

#### Unbiased molecular dynamics simulation

Unrestrained all-atom molecular dynamics (MD) simulations were performed on the lowest-energy structures of both CBA0mod aptamer and StrNBC as starting models. Both systems were prepared using the same protocol as for the restrained MD simulations. These included the placement and addition of ions (2 $Na^+$ ions, one between each tetrad, neutralization, and the addition of 15 and 7 $Na^+$-$Cl^-$ for CBA0mod and StrNBC, respectively, to mimic ~90 mM NaCl), solvation in explicit OPC water, minimization, and equilibration. Indeed, aside from the observed behavior of sodium ions in G-quadruplex crystal structures mentioned above (PDB 352D & PDB 1JB7), $Na^+$ ions were also modelled within the internal cavities between adjacent tetrad planes of a bimolecular quadruplex containing the ‘direct’ G:C:G:C tetrad (PDB 1A8N) (17). Following this, we likewise modelled a $Na^+$ ion between each adjacent tetrad as a starting structure for our unrestrained MD simulations.

No NMR restraints were applied during the production simulations. A 1 µs trajectory was generated for each structure. The final frame of each trajectory was evaluated for NOE-distance violations by first applying minimization with 500 steps of steepest descent and 500 steps of conjugate gradient algorithms with the NMR restraints. RMSD and hydrogen-bond analysis were done in VMD (18). Extraction of torsion angle parameters were extracted in Cpptraj (19).

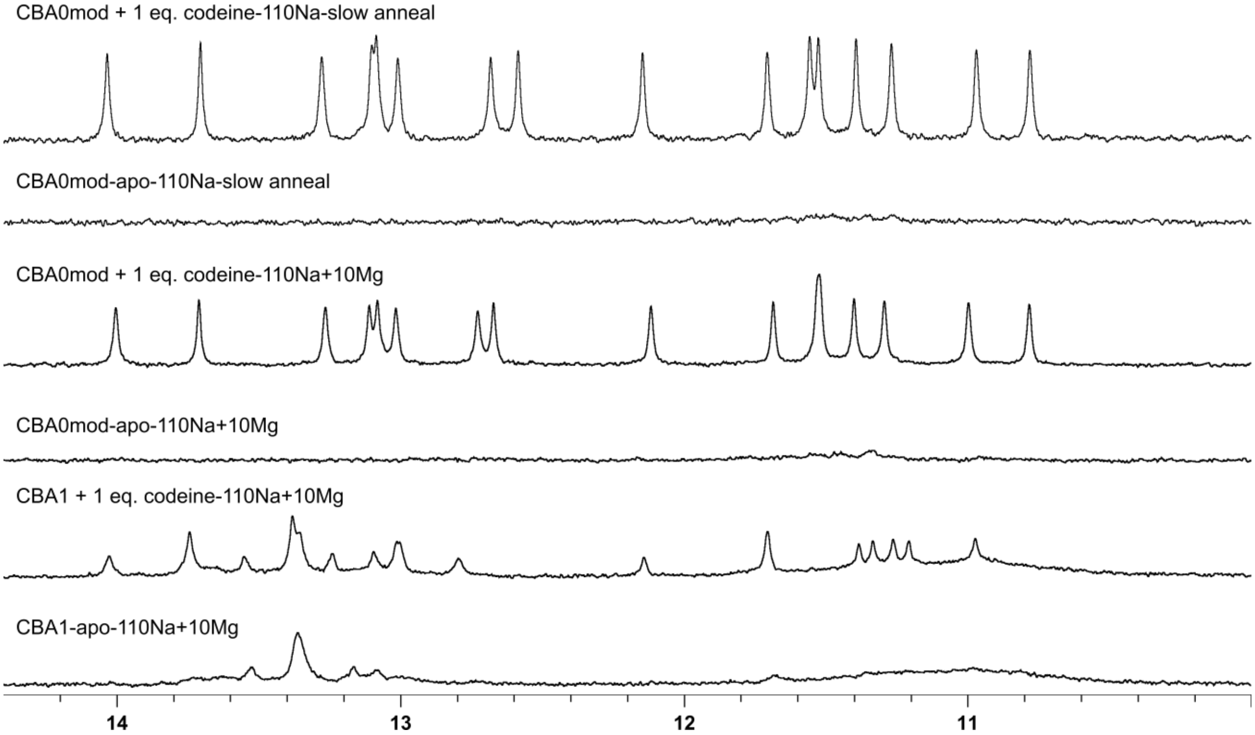


**Figure S1.** 1D $^1H$ NMR spectra of both apo and codeine-bound CBA1 and CBA0mod in different sample conditions showing the imino proton spectral region. Experiments were done employing a 0.15 mM strand concentration at 298 K in either 110Na+10Mg (20 mM sodium phosphate buffer + 90 mM NaCl + 10 mM $MgCl_2$, pH 7.0, 10% $D_2O$ with 0.44 % $^v/_v$ 5 mM DSS-$d_6$) buffer system or 110Na buffer system (20 mM sodium phosphate buffer + 90 mM NaCl, pH 7.0, 10% $D_2O$ with 0.44 % $^v/_v$ 5 mM DSS-$d_6$). Except as written in the figure, sample preparation follows the fast-annealing method.

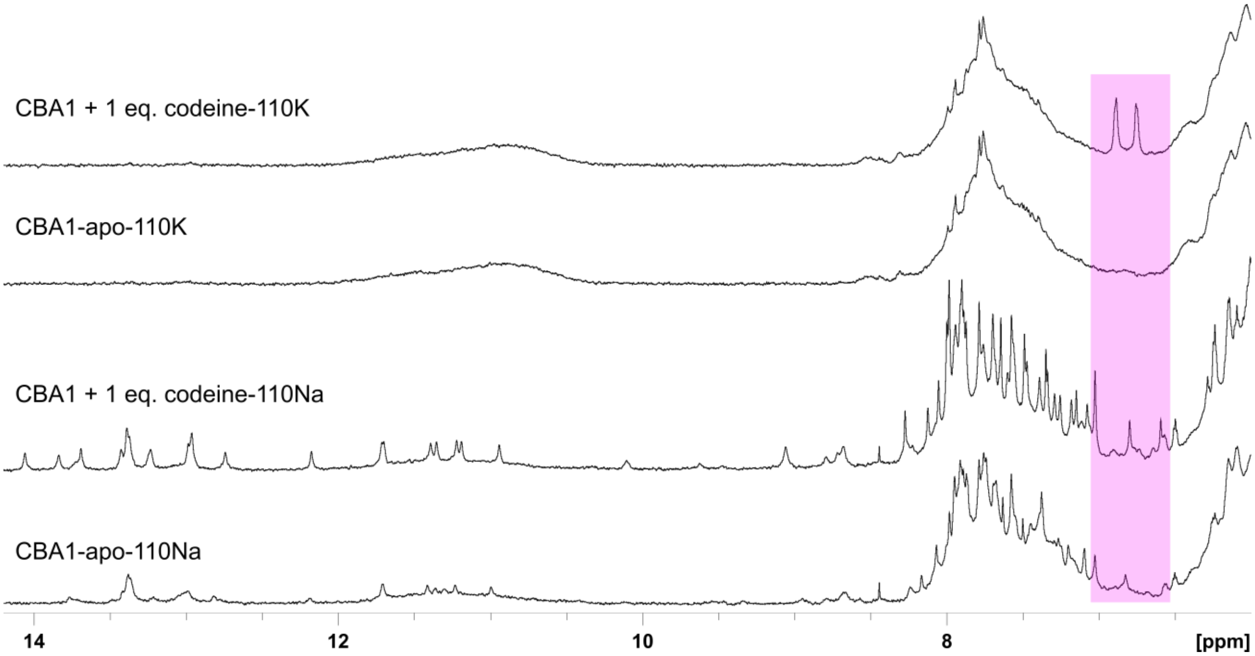


**Figure S2.** 1D $^1H$ NMR spectra of various codeine aptamer CBA1, both apo and 1 eq. added codeine (0.11 mM strand concentration), showing the imino and aromatic proton spectral regions. Spectra were recorded at 298 K in either a 110 K (20 mM potassium phosphate buffer + 90 mM KCl, pH 7.0) or 110Na (20 mM sodium phosphate buffer + 90 mM NaCl, pH 7.0) buffer system with a 90% $H_2O$/10%$D_2O$ solvent system (90% buffer in $H_2O$, 10% $D_2O$ with 0.44 % $^v/_v$ 5 mM DSS-$d_6$). The purple box highlights the spectral region where the two aromatic hydrogen atom resonances of unbound codeine can be observed. See below for unbound codeine resonance assignment.

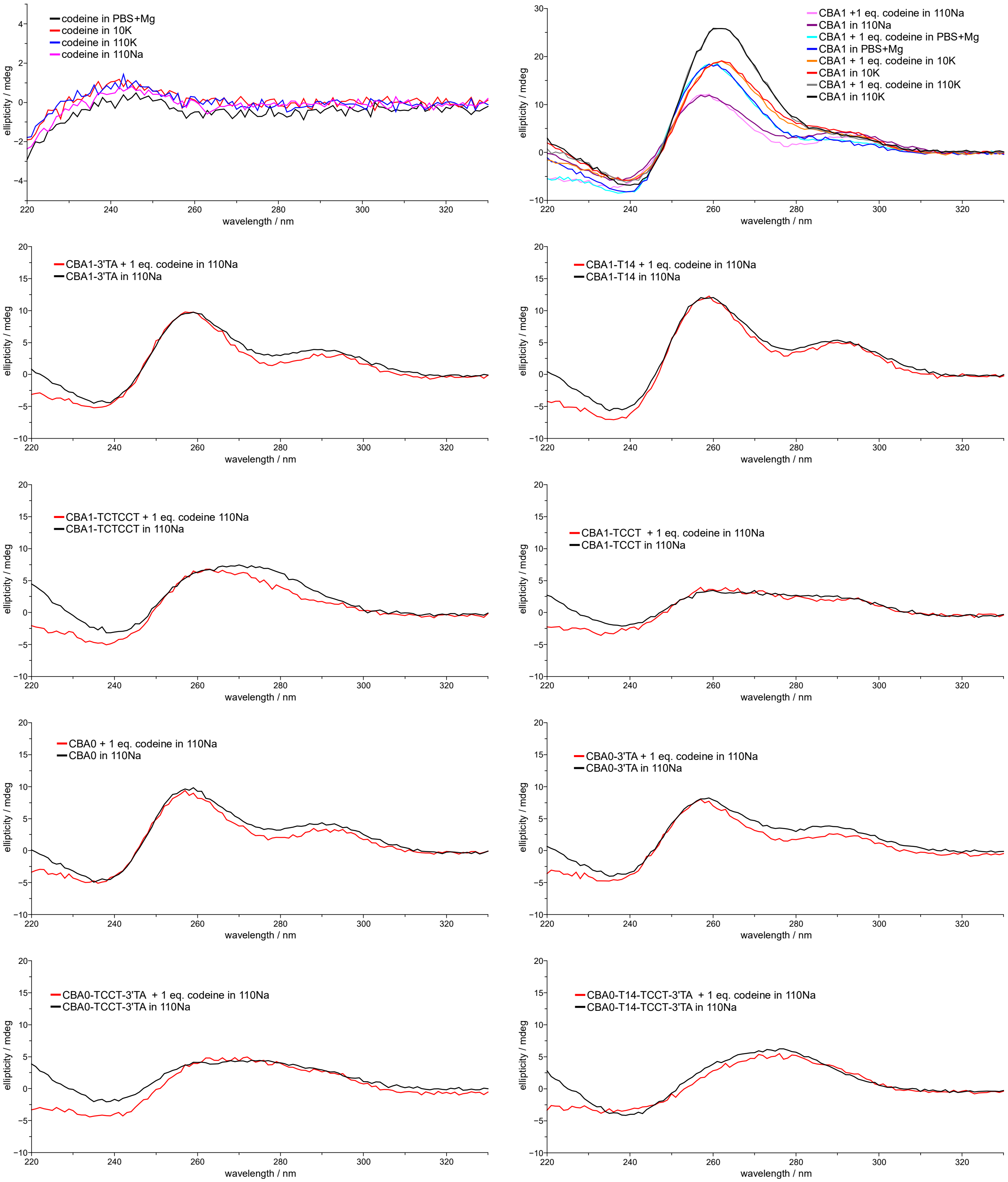


**Figure S3.** CD spectra of codeine and codeine aptamer variants derived from CBA0 and CBA1 (20 µM) in the absence of and with the addition of equimolar codeine at 25 $^{o}C$ in different buffer conditions. Buffer compositions are described in Materials and Methods.

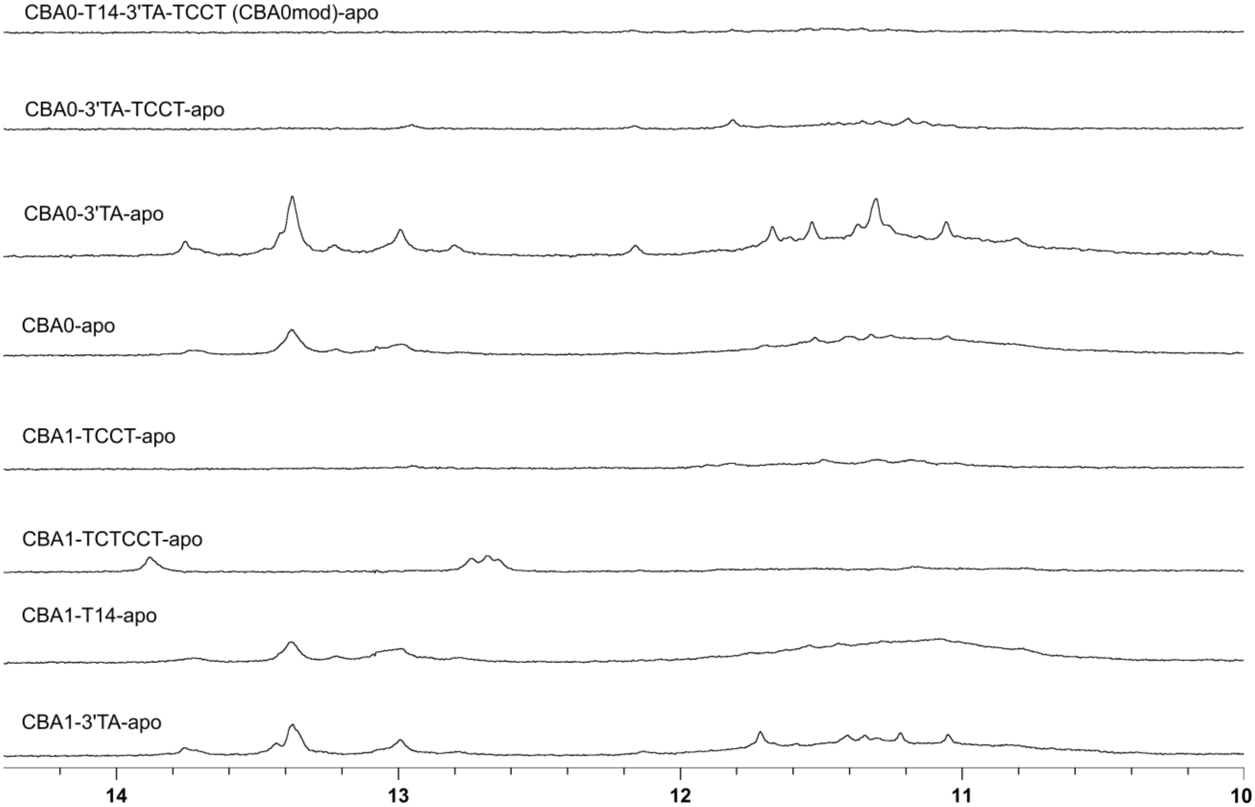


**Figure S4.** 1D $^1H$ NMR spectra of various codeine aptamer CBA1 and CBA0 (0.35-0.4 mM strand concentration) derivatives in the absence of codeine, highlighting the imino proton spectral region. Spectra were recorded at 298 K in a 110Na buffer system with a 90% $H_2O$/10%$D_2O$ solvent system (20 mM sodium phosphate buffer + 90 mM NaCl, pH 7.0, 10% $D_2O$ with 0.44 % $^v/_v$ 5 mM DSS-$d_6$).

#### Spectral assignment of the free codeine in $D_2O$

To ease the assignment, five rings of the codeine are named from ring A to ring E according to **Figure S5**; ring A being the aromatic ring, ring B being the 5-membered ring, ring C being the 6-membered ring that contains the double bond, ring D being the 6-membered ring adjacent to the aromatic ring, and ring E being the ring formed by the bridge. Of note, the pH of this solution is not checked. However, a solution of ~ 2 mM codeine gave a pD of 8.2, suggesting that this codeine solution is in basic conditions and the codeine is unprotonated (*vide infra*). Additional support comes from the absence of any signal in the 1D $^{31}P$ spectrum of codeine, suggesting that at least phosphate salt is not present (not shown).

The two methyl signals can be easily identified and display resonances at 3.9 and 2.43 ppm (**Figure S5A**). The former shows NOE cross-peaks to a proton at 6.89, identified as the aromatic proton H2, while establishing the methyl protons as part of the ether $O\text{-}CH_3$ group (**Figure S5C**). By the principle of exclusion, the latter resonance (2.43 ppm) can be identified as the $N\text{-}CH_3$ proton resonance. COSY cross-peak from H2 to H1 establishes the assignment of the protons at the aromatic ring system (**Figure S5B**). Apparently, proton H1 shows NOE contacts to both H10a and H10b at ring D (**Figure S5C**). Another starting point that can be used is proton H7 and H8 in ring C. COSY cross peak pattern rather shows a stronger correlation between H7to H14 and H8 to H6 (**Figure S5B**), both being $^4J_{HH,}$ which can happen due to the rigid nature of the double bond, but mostly also because the $^3J_{HH}$ values between H6 to H7 and H8 to H14 are expectedly small due to the expected dihedral angle values of close to $90^o$. COSY cross peak from H6 to H5 completes the assignment of both ring B and ring C. Here, a stronger NOESY cross peak from H8 to H10a (**Figure S5C**) suggests that H10a is the proton that faces ring C, thus making H10b stereospecifically assigned to be the proton that is rather facing ring E. Accordingly, the COSY cross peak can be observed from H14 to H9. From H9, a strong COSY cross peak can be observed towards H10a (diaxial- smaller torsion angle at about 25°) but not to H10b ($90^o$ torsion angle).

For the assignment of the protons at the bridge (ring E), H14 is located in the same plane as H15a, and accordingly, a NOESY cross peak can be observed from H14 to H15a and not to H15b at the displayed threshold (**Figure S5C**). From here, a stronger COSY cross peak from H15a to H16b due to axial-axial arrangement, in addition to a complete absence of the H15b to H16b COSY cross peak, completing the stereospecific proton assignment of codeine.

The proton assignment is also confirmed by a multiplicity-edited HSQC experiment, which also assigned the carbon atom that has proton(s) attached to it (**Figure S6B**). 5 quaternary carbons can also be assigned from an HMBC experiment. C13, a quaternary carbon at the junction of the bridge, can be identified from the principle of exclusion, as it is the only quaternary carbon with $sp^3$ hybridization and thus has a relatively upfield chemical shift, typically ranging from 0-100 ppm (**Figure S6A**). Also, cross peaks in the HMBC correlating both H15 protons, H16b, and H9 confirm the assignment of C13. The assignment of the quaternary carbon at ring A can be started from a strong cross-peak correlating H18 ($O\text{-}CH_3$) to C3. H10a and H10b show long-range cross-peaks towards both C11 and C12. C11 and C12 can be distinguished due to an observation of a lone cross-peak correlating H9 to C11 but not C12 at the displayed threshold. By the principle of exclusion, C4 can be determined to be the most downfield signal, which also shows correlation to H5. In addition, in $sp^2$-hybridized carbon, the $^2J_{CH}$ value is typically smaller than $^3J_{CH}$ due to a valence angle reaching $120^o$. This fact confirms the assignment, as H1 shows stronger HMBC cross peaks to both C3 and C12 rather than C11, while H2 displays stronger HMBC cross peaks to C4 and C11 rather than to C3. The chemical shift list of free codeine in $D_2O$ can be seen in **Table S1**.

**Table S1.** Chemical shift list of unprotonated codeine in $D_2O$ at $25^oC$.

| Atom name | Chemical shift (ppm) | Atom name | Chemical shift (ppm) |
| --- | --- | --- | --- |
| H1 | 6.75 | C1 | 122.59 |
| H2 | 6.90 | C2 | 116.28 |
| | | C3 | 144.11 |
| | | C4 | 149.03 |
| H5 | 5.03 | C5 | 94.52 |
| H6 | 4.38 | C6 | 69.0 |
| H7 | 5.68 | C7 | 134.3 |
| H8 | 5.46 | C8 | 132.0 |
| H9 | 3.52 | C9 | 60.63 |
| H10a;b | 2.48 ; 3.16 | C10 | 22.92 |
| | | C11 | 131 |
| | | C12 | 133.9 |
| | | C13 | 45.6 |
| H14 | 2.75 | C14 | 42.13 |
| H15a;b | 2.13 ; 1.89 | C15 | 36.91 |
| H16a;b | 2.43 ; 2.67 | C16 | 48.2 |
| H17-Me | 2.43 | C17 | 44.27 |
| H18-Me | 3.89 | C18 | 59.07 |

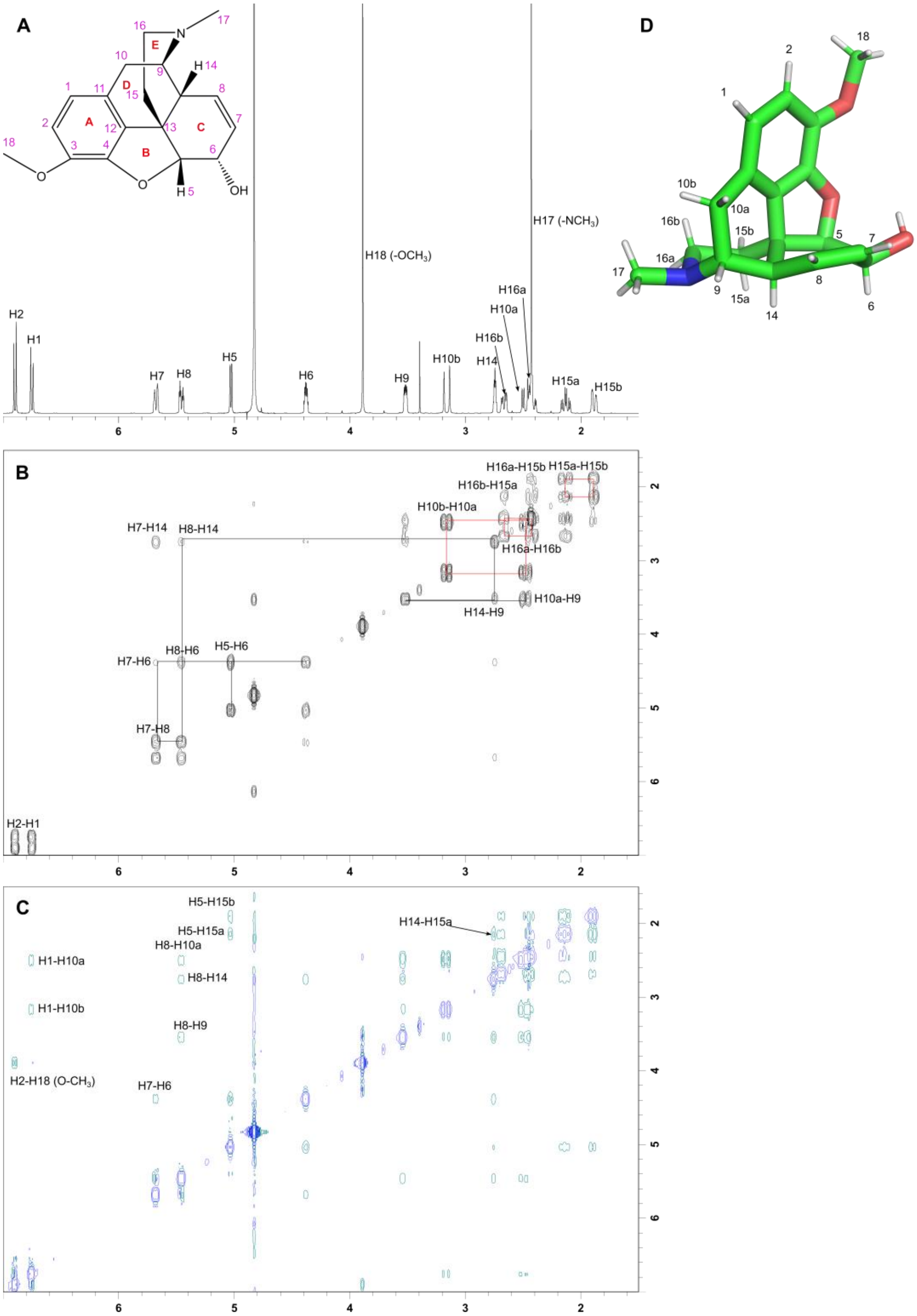



**Figure S5.** Proton assignment of free codeine solution (20 mM) in 100% $D_2O$. (A) Schematic picture of unprotonated codeine and its numbering. (B) 1D $^1H$ NMR spectrum above the COSY spectrum of codeine. Red lines indicate geminal coupling between two diastereotopic protons. (C) NOESY spectrum (600 ms mixing time, (+ phase = blue, - phase = green) of codeine. All experiments were done at 298 K. (D) 3D representation of free codeine taken from the CCDC database ID ZZZTSE03 (20).

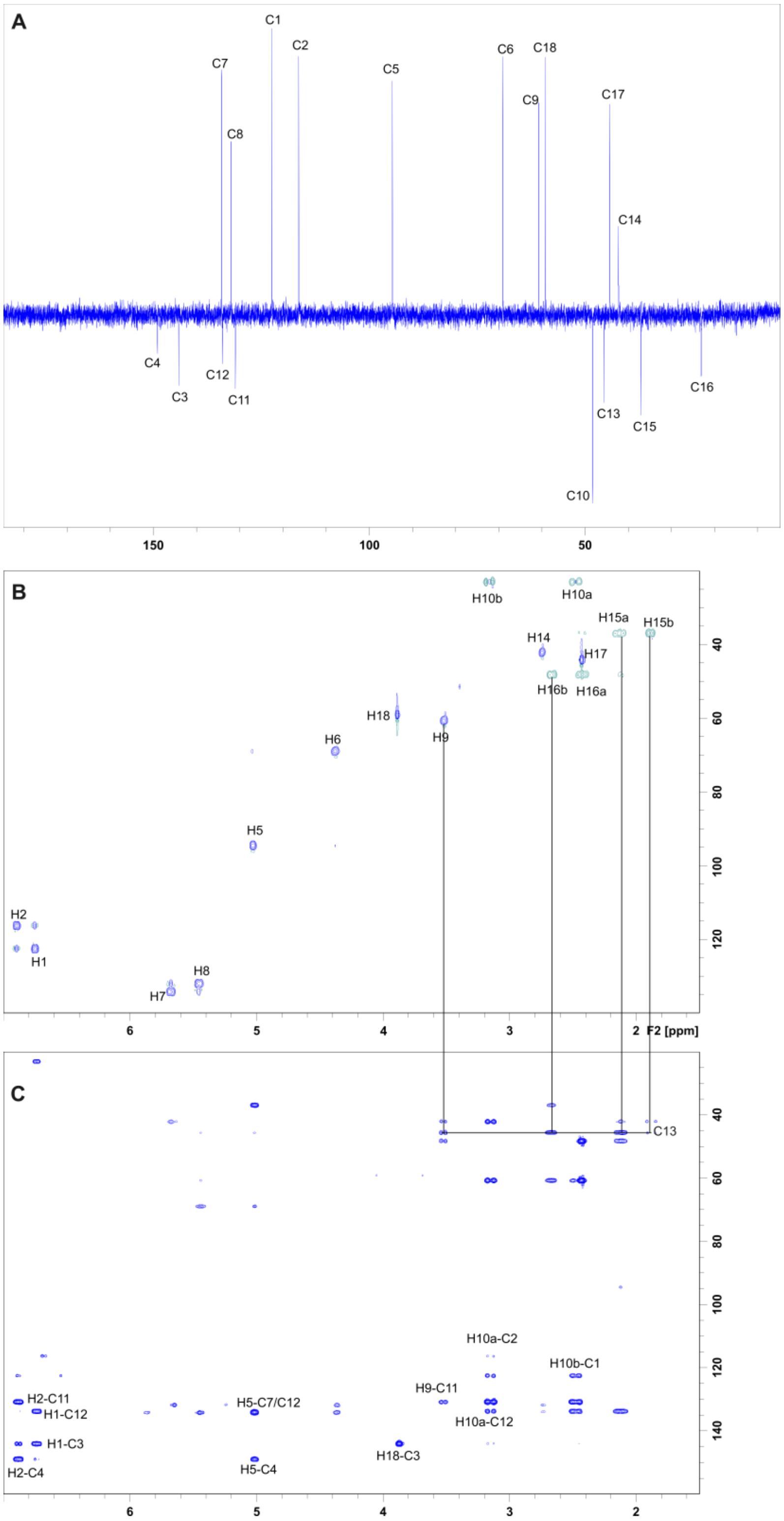


**Figure S6.** $^{13}C$ assignment of free codeine solution (20 mM) in 100% $D_2O$. (A) Attached proton test spectrum, (B) 2D $^{1}H$-$^{13}C$ HSQC (+ phase = blue, - phase = green) and (C) 2D $^{1}H$-$^{13}C$ HMBC (optimized for $^{n}J_{CH}$ = 8 Hz) spectra of codeine. All experiments were done at 298 K.

#### Spectral assignment of the free codeine aqueous buffer at neutral pH

Partial assignment of the free codeine in aqueous buffer was done by focusing on the hydrogen atoms and the non-quaternary carbon atoms, primarily by transferring the assignments established previously in $D_2O$. When comparing the spectra recorded in neutral and basic conditions, the two methyl proton resonances in the 1D $^1H$ spectrum can be followed. The resonance at 3.87 ppm can be compared to the previous codeine assignment and identified as the $O-CH_3$ (H18-Me) resonance attached to the aromatic ring of codeine (**Figure S7A**). In contrast, the N-methyl resonance (H17-Me) appeared at 2.98 ppm and 2.38 ppm at neutral and basic conditions, respectively. The latter closely matches the chemical shift observed in $D_2O$, indicating that the downfield shift under neutral conditions (pH 7.1) arises from protonation of this tertiary amine (N1). Of note, the carbon resonance of this methyl carbon (C17) is largely unaffected by the protonation (43.6 ppm in neutral pH vs 44.4 ppm in basic pH vs 44.3 ppm in $D_2O$, **Figure S8**)

In neutral pH, the aromatic protons H1 and H2 together with the vinylic protons H7 and H8 were readily assigned by comparison with the $D_2O$ data. COSY and NOESY spectra analyses confirmed these assignments, particularly through NOE correlation from H2 of the aromatic ring to the H18-Me (**Figure S7C**). Furthermore, a COSY cross peak is found between the peaks at 5.09 ppm and 4.4 ppm. The identity of these two protons can be compared with the previous codeine assignment to be the H5 and H6, respectively.

Vinylic protons H7 and H8 served as an anchor for the subsequent assignment of codeine protons. From H7, a long-range COSY cross-peak can be followed to H14 at 3.03 ppm. H8 shows spatial proximity to both H9 and H10a, as indicated by the observation of NOE cross-peaks to the respective peaks in the NOESY spectrum (**Figure S7C)**. These observations also established the stereospecific assignment of H10a to be the proton oriented toward the alkene group. In the DQF-COSY spectrum, H9 shows a strong COSY cross-peak to H10a but not H10b. H10b can first be inferred from the observation of NOESY cross-peaks from H9 to both H10a and H10b, where the latter can finally be confirmed from the strong COSY cross-peak to H10a due to the geminal $^2J_{HH}$ coupling. Of note, the H9 chemical shift in pH 7.1 is shifted about ~ 0.7 ppm downfield ~0.7, further supporting protonation of N1, as H9 is directly attached to the carbon adjacent to the tertiary amine (N1). A slight downfield shift of about 2.6 ppm is experienced by C9.

Assignment of the two diastereomeric protons H15 and H16 was initiated from the observation of weak NOE cross peaks from H5 to both H15a (axial) and H15b (**Figure S7C**). H15a and H15b assignment was confirmed from the observation of the strong COSY cross peak due to the geminal coupling (**Figure S7B**). Furthermore, stereospecific assignment was done clearly by the observation of a stronger COSY cross peak from H15a to H16b rather than to H16a, implying the axial-axial relationship in the 6-membered ring on the bridge (**Figure S7B**). This fact also implies that the crystal structure depicted in **Figure S7A** can be used as a reference, and the proton arrangement is supported by NMR data. As C16 is directly bonded to the protonated N1, H16a and H16b resonances are also substantially downfield-shifted (3.08 and 3.31 ppm) compared to those observed in $D_2O$ (2.43 and 2.67 ppm), further confirming that at pH 7.1, codeine is mostly in the protonated form. Again, the C16 resonance is only modestly affected by the protonation (49.6 ppm at neutral pH vs 48.3 ppm at basic pH, vs 48.2 ppm in $D_2O$) (**Figure S8**).

Finally, the multiplicity-edited HSQC spectrum recorded at neutral pH serves as further confirmation for the assignment of the protons and for the partial assignment of the carbon atoms **(Figure S7)**. Chemical shift list of free codeine in 110Na buffer system (pH 7.1) can be seen in **Table S2.**

**Table S2.** Chemical shift list of protonated codeine (pH 7.1) in 20 mM sodium phosphate pH 7.0 + 90 mM NaCl (90% buffer/10% $D_2O$) at 25$^{o}$C.

| Atom name | Chemical shift (ppm) | Atom name | Chemical shift (ppm) |
| --- | --- | --- | --- |
| H1 | 6.79 | C1 | 125.9 |
| H2 | 6.93 | C2 | 119.8 |
| | | C3 | n.d. |
| | | C4 | n.d. |
| H5 | 5.09 | C5 | n.d. |
| H6 | 4.39 | C6 | 68.6 |
| H7 | 5.76 | C7 | 138.7 |
| H8 | 5.41 | C8 | 131.5 |
| H9 | 4.18 | C9 | 63.2 |
| H10a;b | 2.95 ; 3.28 | C10 | n.d. |
| | | C11 | n.d. |
| | | C12 | n.d. |
| | | C13 | n.d. |
| H14 | 3.03 | C14 | n.d. |
| H15a;b | 2.37 ; 2.12 | C15 | n.d. |
| H16a;b | 3.08 ; 3.31 | C16 | 49.6 |
| H17-Me | 2.98 | C17 | 43.6 |
| H18-Me | 3.89 | C18 | 59.3 |

[a] n.d. = not determined

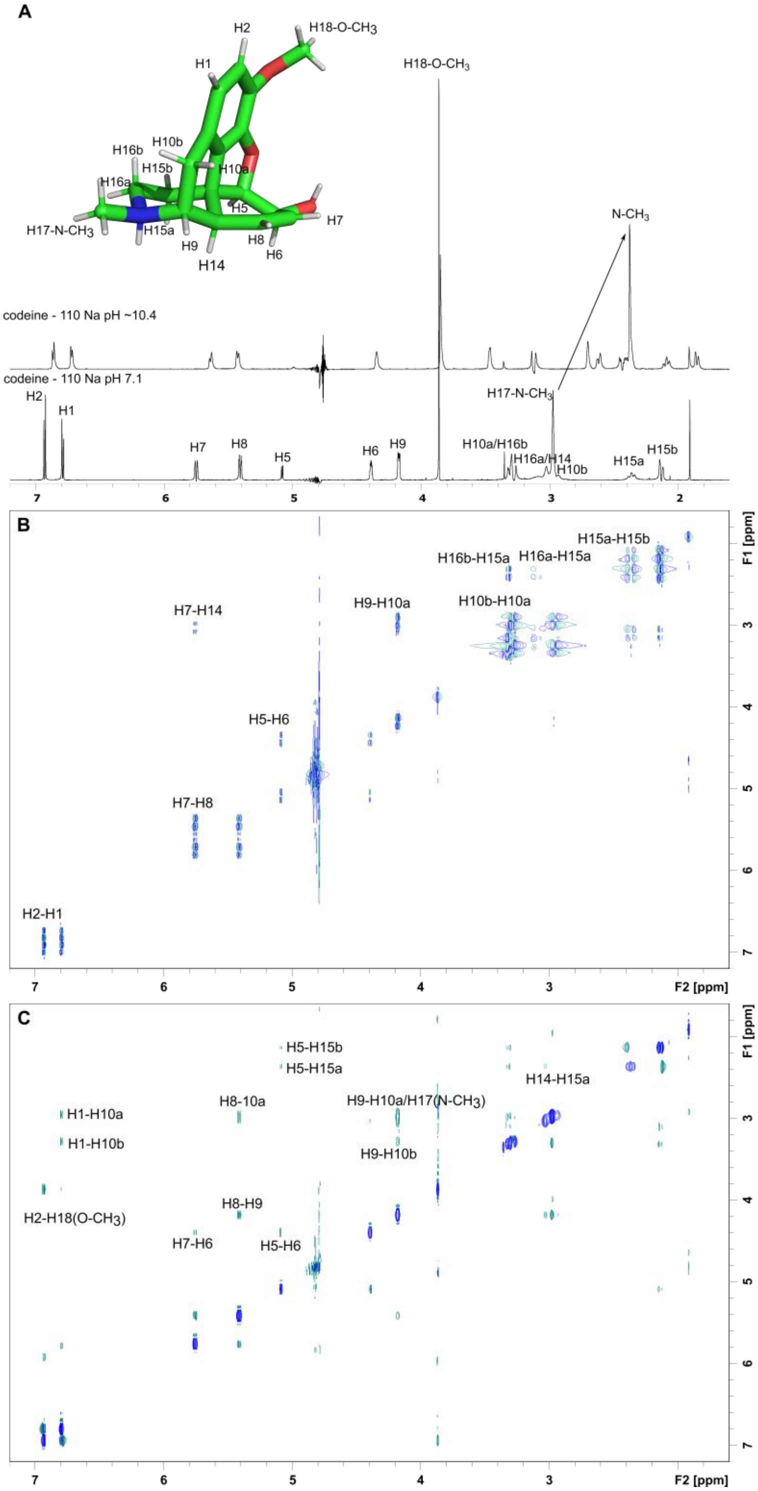


**Figure S7.** Proton assignment of free codeine solution (~3 mM) in 110Na with a 90% buffer/10% $D_2O$ solvent system + 0.44% ($^v/_v$) 5 mM DSS-$d_6$. (A) 3D representation of protonated codeine (11) and its numbering, as well as the 1D $^1H$ NMR spectrum of codeine recorded at pH 7.1 and pH 10.4. (B & C) 2D $^1H$-$^1H$ DQF-COSY and NOESY (600 ms mixing time) spectra of codeine at pH 7.1 (+ phase = blue, - phase = green). All experiments were done at 298 K.

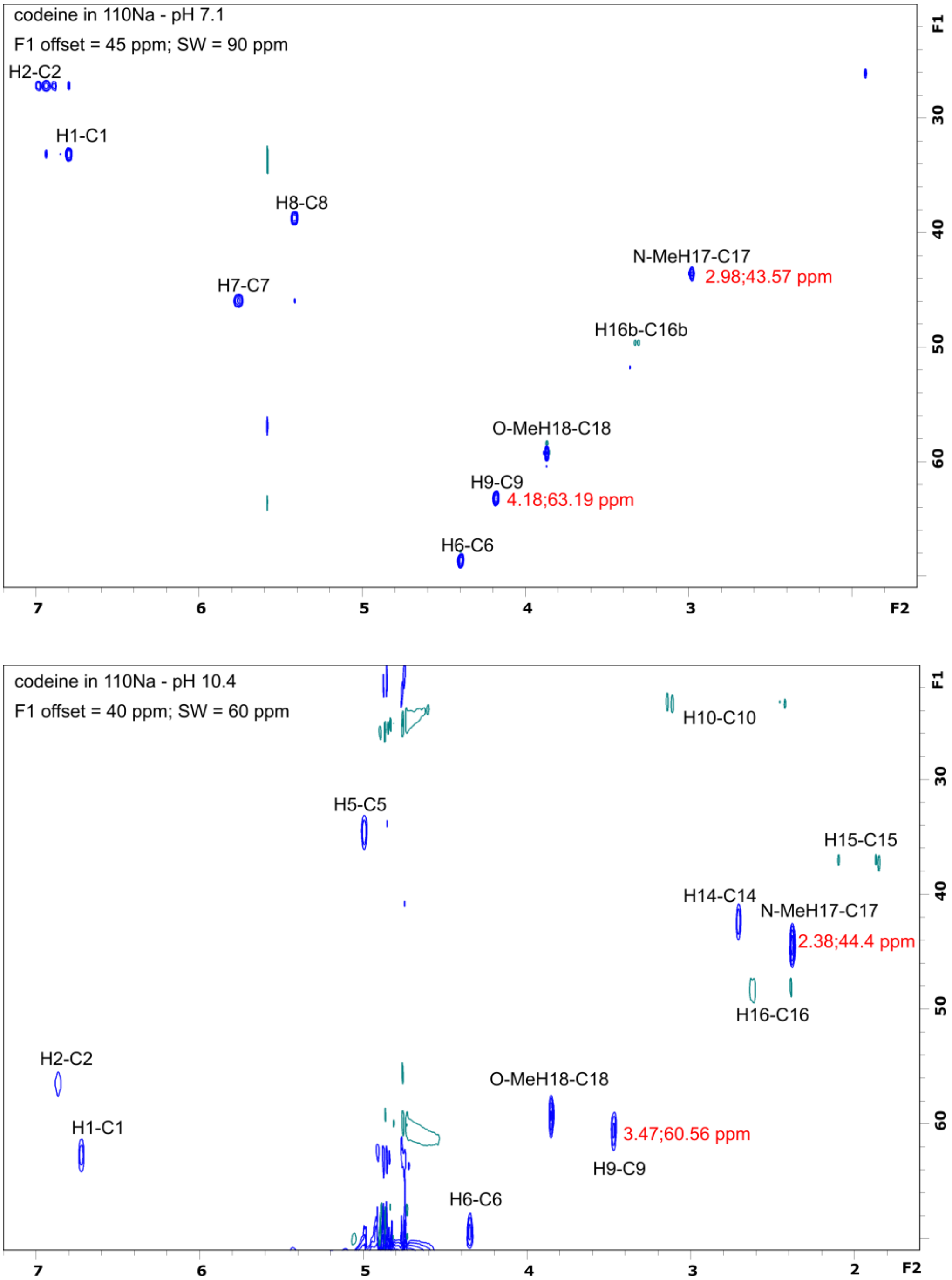


**Figure S8.** 2D $^1H$-$^{13}C$ spectra of codeine (~3 mM) at pH 7.1 (above) and pH ~10.4 (below) in 110Na with a 90% buffer/10% $D_2O$ solvent system + 0.44% ($^v/_v$) 5 mM DSS-$d_6$ at 298 K (positive phase = blue, negative phase = green). Water signals were further removed via *sfil* mode baseline processing with 0.2 ppm filter width.

#### Spectral assignment of codeine-bound CBA0mod

Assignment of the CBA0mod- bound codeine was initially established using an EASY-ROESY experiment with a threefold excess of codeine (3 eq.). Apparently, a second set of resonances corresponding to the excess codeine is visible. At first, these resonances could not be unambiguously characterized, as they might originate either from excess unbound codeine or from a second ligand-binding event. However, the ROESY spectrum revealed exchange cross-peaks between this second set of resonances and the bound codeine resonances, indicating chemical exchange between the two states on the slow NMR timescale. Furthermore, the chemical shifts of the second set match the values obtained from the codeine assignment at neutral pH, demonstrating that they correspond to the excess unbound protonated codeine rather than a secondary binding site. Consequently, the bound codeine was also assigned as predominantly protonated **(Figure S9A)**. Confirmation of the bound codeine proton assignment was done first by analyzing the multiplicity-edited HSQC spectrum while also establishing the carbon assignment. For instance, the nearly isochronous resonance of H10a and H10b can be confirmed in the HSQC from the negative phase of C10-H10a & H10b peaks. Similarly, missing H16b exchange cross peaks can now be explained as the H16b resonance is found to be at 3.25 ppm (C16= 49.85 ppm), close to that of the unbound codeine resonance at 3.31 ppm (**Figure S9B)**.

Upon completion of the bound codeine resonance assignment, these assignments were used to assign the intramolecular codeine resonances from NOESY and DQF-COSY spectra. Of note, the NOE peak phase of the bound codeine is the same as the DNA NOE cross-peaks (negative NOE cross-peaks), suggesting that the overall codeine tumbling motion is also governed by the DNA molecule. At the used mixing time (200 ms), weak peaks in the NOESY spectrum can indicate long-distance NOE contacts but may also come from spin diffusion. Of note, several DNA-codeine NOE contacts can already be observed in **Figure S10A**. However, thorough discussion of DNA-codeine interactions is given after the introduction of the codeine-bound CBA0mod spectral assignment.

Expectedly, aromatic protons H2-H1 COSY cross-peaks can be observed, and a stronger NOE cross-peak from H2 to the methoxy group (Me-H18) than from H1 can also be observed. From H1, NOE cross-peaks to both H10a and H10b and also weakly to H16b and ambiguously to H16a or H9 can be observed (**Figure S10A**). The COSY cross-peak for the H5-H6 proton correlation can be observed. NOE from H5 to H14, H15a, H15b, and H16b can be observed. Apparently, NOE from H6 to H16a but not to H16b can be followed, suggesting that H16a is on the same face as H6 (**Figure S10B)**. Unfortunately, the expected COSY cross-peak for the H15a-H16b axial-axial relationship is not observed in the spectrum, and stereospecific assignment simply relies on the ROESY spectrum exchange cross-peak assignment. Although the N-Me17 resonance (2.25 ppm) is isochronous with H14, a strong H17-H16b NOE contact is clearly resolved. As H14 is spatially distant from H16b, it cannot account for this NOE contact. This contact supports an equatorial assignment of the N-methyl group, as H16b is in the axial position directed toward the aromatic ring. An axial orientation of this N-methyl group, directed away from the aromatic ring, would place the methyl group farther from H16b, which is not in agreement with the observed NOE.

**Table S3.** Chemical shift list of CBA0mod-bound protonated codeine in 20 mM sodium phosphate pH 7.0 + 90 mM NaCl at $25^{o}C$.

| Atom name[a] | Chemical shift (ppm) | Atom name[a] | Chemical shift (ppm) |
| --- | --- | --- | --- |
| H1 | 5.49 | C1 | 120.37 |
| H2 | 5.93 | C2 | 114.16 |
| H5 | 4.15 | C5 | 93.8 |
| H6 | 3.54 | C6 | 69.88 |
| H7 | 4.75 | C7 | 135.26 |
| H8 | 4.87 | C8 | 128.81 |
| H9 | 2.61 | C9 | 63.26 |
| H10a;b | 2.19 ; 2.22 | C10 | 23.25 |
| H14 | 2.25 | C14 | 41.89 |
| H15a;b | 1.96 ; 1.82 | C15 | 35.62 |
| H16a;b | 2.61 ; 3.25 | C16 | 49.85 |
| H17-Me | 2.25 | C17 | 43.89 |
| H18-Me | 3.48 | C18 | 56.73 |

[a] The proton resonances were derived from the 110Na buffer system in 90% buffer/10% $D_2O$ solvent system, while carbon resonances were obtained from a multiplicity-edited HSQC done in the same buffer but in a 100% $D_2O$ solvent system.

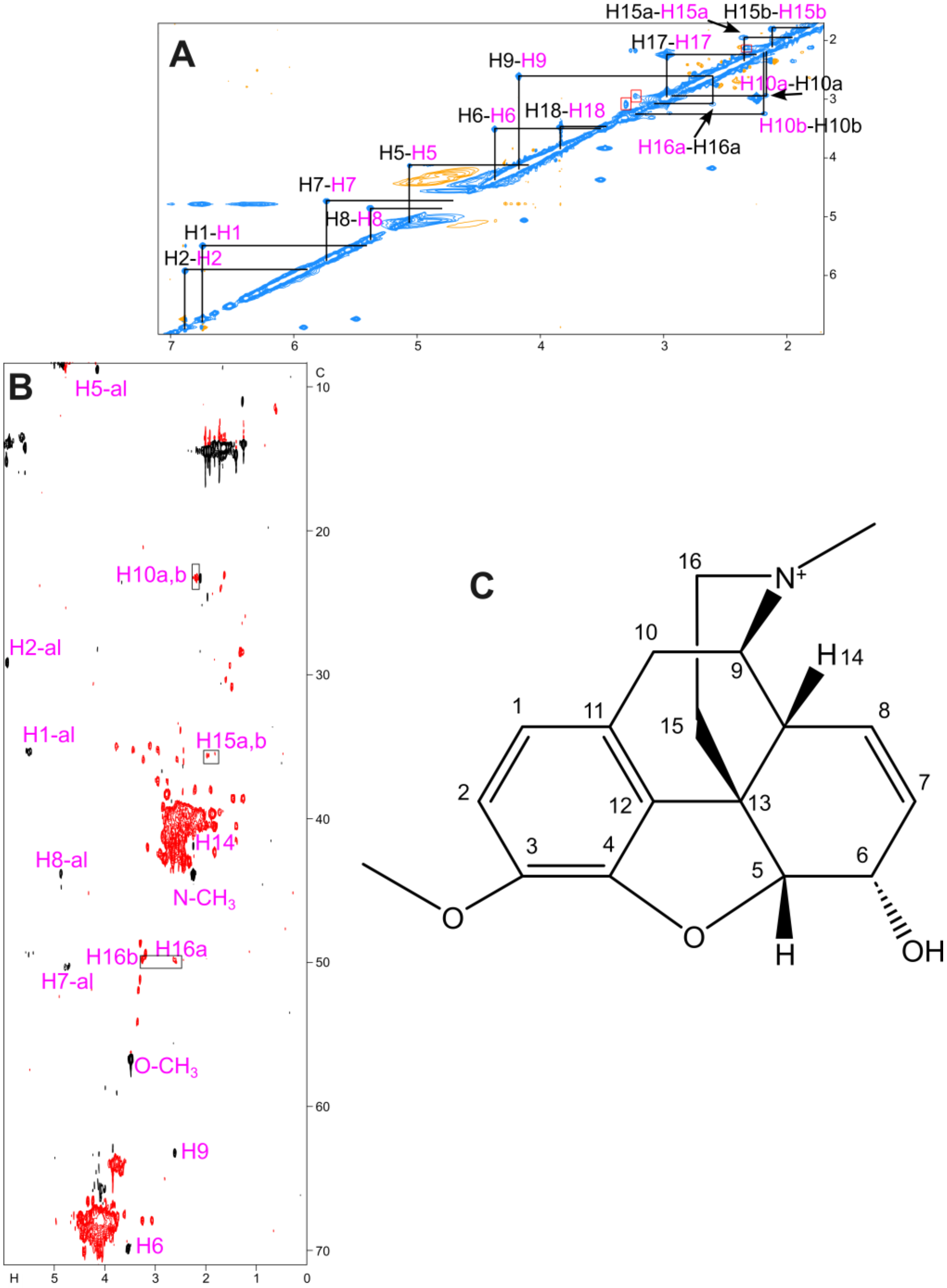


**Figure S9.** (A) EASY-ROESY (60 ms mixing time, positive phase = blue, negative phase = orange) spectrum of CBA0mod+ 3 eq. codeine (0.4 mM strand concentration) in 110Na with a 90% buffer/10% $D_2O$ solvent system (20 mM sodium phosphate buffer + 90 mM NaCl, pH 7.0, 10% $D_2O$ with 0.44 % $^v/_v$ 5 mM DSS-$d_6$). Resonances for the free and bound ligand are annotated with black and magenta, respectively. Red boxes denote TOCSY peaks breakthrough. (B) Multiplicity-edited HSQC spectrum (+ phase = black; - phase = red) of CBA0mod + 1 eq. codeine (1.8 mM strand concentration in 20 mM sodium phosphate buffer + 90 mM NaCl, pH 7.0 + 0.44 % $^v/_v$ 5 mM DSS-$d_6$, 100% $D_2O$ solvent system; pH was adjusted to 6.96). All experiments were done at 298 K. (C) Schematic picture of protonated codeine and its atom numbering.

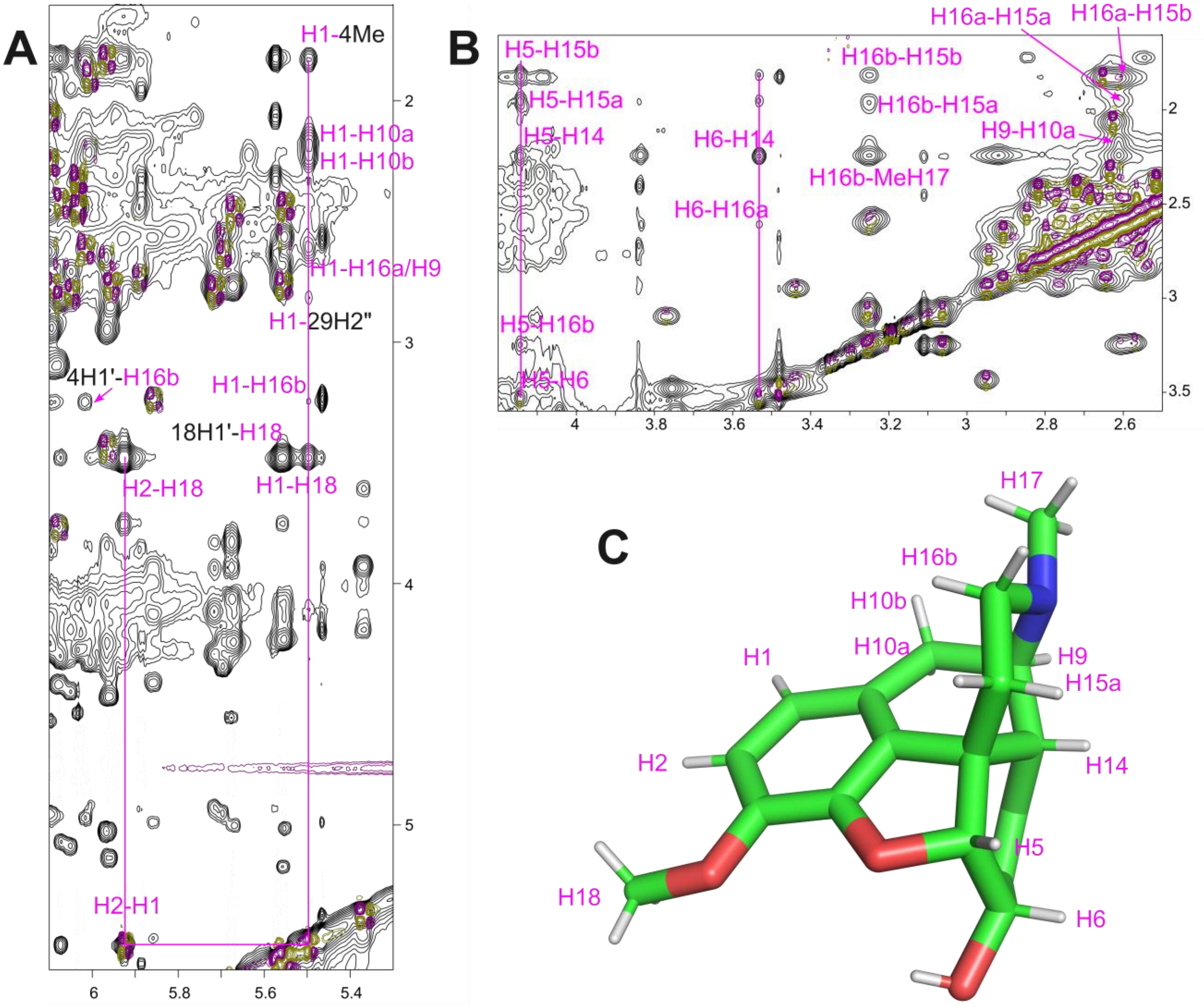


**Figure S10.** (A&B) Portion of superimposed NOESY (200 ms, only negative peaks in black are shown) and DQF-COSY (+ phase = purple, - phase = gold) spectra of CBA0mod + 1 eq. codeine (1.8 mM strand concentration) in a 100% $D_2O$ solvent system (20 mM sodium phosphate buffer + 90 mM NaCl, pH 7.0 + 0.44 % $^v/_v$ 5 mM DSS-$d_6$). DNA and bound codeine resonances are written in black and magenta, respectively. Experiments were performed at 298 K. (C) 3D structure of codeine and the stereospecific naming of the protons (11)

#### Spectral assignment of the codeine-bound CBA0mod aptamer

CBA0mod: 5’-TCCT GGG T CGG TA GGG A AGGA TT AGGT G CGG TA-3’

Resorting to non-labeled DNA as a sample, the initial assignment strategy heavily relies on NOESY and HSQC, supported by COSY mostly for the H2’/” assignment (in addition to TOCSY for H3’ assignment, not shown). Later, HMBC experiments were used to confirm the imino proton assignment by correlating H8 to the H1 of guanine via C5 (4).

To have a starting point, we used a combination of COSY and NOESY to distinguish T and C residues. Indeed, 7 COSY cross peaks for thymine H6-methyl and 4 COSY cross peaks for cytosine H6-H5 can be identified (**Figure S11**). Of note, several NOE cross peaks suggesting sequential contact between thymine methyl and the aromatic proton of the previous residue can be observed as well. Importantly, in the NOESY spectrum at low mixing time (60 ms), an additional three strong aromatic proton to H1’ cross peaks can be seen, suggesting that there are three residues adopting *syn* conformation. The presence of three *syn* residues can be detected via a relatively downfield-shifted C8 resonance compared to the *anti* counterparts (**Figure 3F**) (21). Further NOESY assignment as well as the result of the HMBC experiment correlating deoxyadenosines (dAs) H8 and H2 via C4 (6) (**Figure 3D & S12**) confirmed that those three *syn* residues belong to dGs (G5, G14, and G15) and not to dAs.

A continuous NOE walk coming from a run of TCCT pattern (from T1 to T4) can be observed and thus establishes the assignment of the 5’-overhang. Following A17, continuous contact up to G28 can also be followed, thereby establishing the assignment of the “third loop” of this structure (**Figure S12B & C**, labelled with blue lines). However, no NOE contact can be observed relating G28 to C29.

Two H8-H8 NOE contacts from two *syn* dGs (spectral region not shown), followed by a square NOE connectivity pattern (marked with red boxes due to the observation of *synd*$G_i$ H8 – *anti* $dG_{i+1}$ H1’ NOE contacts as well), correlating sequential *syn* $dG_i$-H8-H1’ (or other sugar protons) and the *anti* $dG_{i+1}$ H8-H1’. This *anti* dG showed a continuous NOE walk to A17, thus establishing the assignment of a G-column of G14, G15, and G16 with a *syn-syn-anti* step (**Figure S12B & C**). One interesting aspect to be mentioned is that the G16 H8 resonance is very upfield-shifted (5.46 ppm), reaching the statistically observed region for H1’. This value is beyond what is reported in the BMRB histogram. Similarly, the G16 C8 resonance (134.5 ppm) is relatively more upfield than the rest of the C6/C8 resonances.

The two CGGTA patterns in the sequence (C9 to A13 and C29 to A33) are quite hard to distinguish. Nonetheless, the NOE walk through the backbone of A13 (H5’) can be followed to *syn* G14 (**Figure S12A**). The identification of A13 H5’ was done with the help of NOESY, DQF-COSY, and Clean-TOCSY experiments correlating A13 H2’/” to H5’/” (**Figure S13)**. The Clean-TOCSY experiment is used to minimize ROE breakthrough, which carries the same peak sign as the TOCSY cross peaks (5). Tracing back, the continuous NOE walk can be followed from C9 to A13, thereby establishing the second column and the intervening sequence. Finally, the last CGGTA can be assigned via a continuous NOE walk from C29 to A33 (**Figure S12B & C**), establishing the assignment of the $4^{th}$ column and the 3’-overhang.

Using the principle of exclusion, only G5 to G7 were not yet assigned. There is no NOE walk connecting T4 to G5, as well as G7 to T8, making this G-run an isolated NOE walk system. Again, a square pattern was observed for the H8-H2’ connectivities (as H1’ resonances of G5 and G6 are isochronous) between a *syn* dG to *anti d*G, followed by continuous contact to another *anti* dG, suggesting the presence of a “first G-column” G5, G6, G7 having a *syn-anti-anti* step (**Figure S12A-C**).

Except for A24, as the H2’ and H2” resonances are isochronous, the remaining H2’ and H2” pairs can be stereospecifically assigned by relying on NOESY with low mixing time (60 ms), as the distance between H1’ to H2” is closer than to H2’ (in both south and north puckering). The puckering was found to be predominantly in south, as analyzed by the DQF-COSY experiment, where the COSY cross peak for H1’-H2’ is stronger in intensity than H1’-H2”. Due to the antiphase nature of the COSY cross peak, this intensity difference indicates a larger $^3J_{HH}$ value for H1’-H2’ than for H1’-H2”, which is characteristic of south puckering (**Figure S14**). Notably, one resonance was observed in the negative ppm region and assigned to G16-H2’ (-0.54 ppm).

As stated above, an HMBC experiment established 13 out of 14 dG residues for the assignment of H8 and H1 via their correlations with C5. G16 H8 was not observed due to the water suppression profile. But based on the principle of exclusion, all 14 imino peaks that belong to the dGs can be fully assigned (**Figure 3, Figure S15**). To confirm the assignment, aromatic-imino and imino-imino proton contact assignments were done. Watson-Crick base pairs can be identified from the chemical shift distribution of the imino protons as seen in the 1D $^1H$ spectrum. Assignments are based on the proximity of adenine H2 to paired thymine H3, as well as cytosine amino protons (especially H4a, having them established by NOE to H5, **Figure S12C**) to guanine H1. Indeed, G19-H1 and G20-H1 gave very strong NOE contacts to C3 and C2, respectively, suggesting the formation of an antiparallel duplex between the 5’-overhang T1 to T4 with A21 to A18. T4-H3 also shows a very strong contact to A18-H2 (**Figure S15B)**. On the other hand, T1-H3 resonance is not observed under these conditions, likely due to the fraying effect at the duplex terminal base pair. The observed H1-H1 walk from T4-H3 to G19-H1 also confirms the assignment of the duplex domain.

Additional NOE contacts from the Watson-Crick strand (A18-G20) H8 atom to various imino protons suggest the success of the antiparallel ‘homopurine’ triplex strand formation by the residue A24-T27, such as strong NOE cross-peaks from G19-H8 to G26-H1, G20-H8 to G25-H1, and T27-H3 and A19-H8 (**Figure S15B**). They are likely to be engaged in a reverse-Hoogsteen fashion, as reported in a structure with a pyrimidine-purine·purine triplex DNA (R·RY notation) (22).

At this stage, only 8 guanine imino proton signals with chemical shift values fall in the non-canonical region (including Hoogsteen-bonded Gs), and two additional guanine imino proton signals were still to be assigned in the NOESY spectra. Apparently, 8 G imino protons are indeed close to the H8 of guanines from the adjacent G-column, suggesting the formation of two-layered G-tetrads. The homopolarity nature of the two stacked G-tetrads can be observed. Three out of four NOE walks connecting H8-H1 for the two tetrads (upper and middle tetrads) can be seen. Taking one example, G6-H8 is spatially close to G30-H1, and they are deduced to be at the same level of the tetrad. However,

G6-H8 is also close to G31-H1 because of (1) the same tetrad polarity and (2) the right-handed helicity of the quadruplex. Finally, G7-H8 is also close to G31-H1 at the upper tetrad. Of note, the missing connection is the cross peak between G15 H8 to G11-H1, which can be observed at a lower threshold level. The homopolarity pattern of the two tetrads is also confirmed by looking at the imino-imino NOE walk. For example, the strong G6-G7, G10-G11, G14-G15, and G30-G31 H1-H1 NOE cross peaks (**Figure S15A**).

The other two G iminos, G5 and G16, show strong NOE contacts to C29 and C9 amino protons, respectively, suggesting that G5:C29 and G16:C9 Watson-Crick base pairs are formed (**Figure S15A)**. Looking at **Figure S15A**, the G5-H1 additionally makes a strong NOE contact with G30-H1, while G16-H1 displays strong NOE to G10-H1. This arrangement can be seen in a G4 structure containing two stacked G-tetrads with different tetrad polarity (heteropolar), making G30-H1 located directly above G5-H1, likewise for G16-H1 and G10-H1. Overall, the CBA0mod is proposed to have a quadruplex-triplex hybrid fold, where the triplex domain is located below the bottom GCGC tetrad, followed by the middle tetrad with the polarity order (from donor to acceptor) of G6 → G10 → G15 → G30, and the upper tetrad with the polarity order of G7 → G11 → G14 → G31 (**Figure S15C)**.

Having established the bound codeine proton resonances before, many NOE contacts between DNA and codeine can be followed (**Table S5, Figure S10-S16)**, especially to T4, G5, C9, A17, A18, T27, G28, and C29. Thus, the codeine seems to be located at the quadruplex-triplex junction. Featuring the T-shaped codeine, the codeine aromatic ring (H1, H2, and Me18) seems to make many NOE contacts to T4, G5, A18, and C29, particularly the contacts from H1 and H2 to both T4-H3 and G5-H1 (**Figure S16)**, implying that the aromatic ring is sandwiched between the A18:T4 and G5:C29 base pairs. The bridge containing H15a, H15b, H16a, and H16b seems to be facing the triplex domain, as can be seen from the contacts from those protons to T4 and A18, but not to the GCGC tetrad (**Figure S11, S12A & S14).** On the opposite side, H9, H10a, and ambiguously H10b (due to isochronous resonance with H14 and MeH17) are close to G5 and seem to be facing the GCGC tetrad **(Figure S16)**. Unfortunately, NOE contacts from the vinylic protons H7 and H8 are difficult to follow as both proton resonances fall close to the water signal. However, weak contacts can still be observed from H8 to C9 amino protons (not shown).

**Table S4.** Chemical shift list of codeine-bound CBA0mod aptamer in 20 mM sodium phosphate pH 7.0 + 90 mM NaCl at 25$^{o}$C.

| | H1/H3 | H8/H6 | H1’ | H2’/” | H3’ | H2 (dA)/H5(dC) MeH7(dT) | Aminos (dC H4a&b) | C8/C6 | C2(dA)/ C5(dC) |
|---|---|---|---|---|---|---|---|---|---|
| T1 | n.d. | 7.72 | 6.20 | 2.40/2.71 | 4.84 | 1.96 | - | 139.88 | - |
| C2 | - | 7.74 | 6.17 | 2.33/2.63 | 4.91 | 5.89 | 8.92/7.02 | 143.86 | 98.99 |
| C3 | - | 7.60 | 6.09 | 2.06/2.62 | 4.93 | 5.57 | 9.16/6.74 | 143.46 | 99.38 |
| T4 | 14.04 | 7.55 | 6.02 | 2.61/1.83 | 4.96 | 1.82 | - | 139.26 | - |
| G5 | 13.28 | 7.18 | 5.96 | 3.43/2.93 | 5.02 | - | - | 141.37 | - |
| G6 | 11.71 | 8.05 | 5.96 | 2.76/2.84 | 5.13 | - | - | 138.36 | - |
| G7 | 11.56 | 7.90 | 6.54 | 2.77/2.69 | 5.16 | - | - | 138.29 | - |
| T8 | n.d. | 7.90 | 6.52 | 2.44/2.68 | 5.11 | 2.00 | - | 139.92 | - |
| C9 | - | 7.70 | 5.96 | 1.82/2.65 | 5.01 | 5.94 | 8.74/9.07 | 142.94 | 100.32 |
| G10 | 12.15 | 7.98 | 5.56 | 2.76/2.68 | 5.17 | - | - | 138.92 | - |
| G11 | 11.53 | 7.98 | 6.15 | 2.55/2.84 | 4.91 | - | - | 138.24 | - |
| T12 | n.d. | 6.96 | 5.19 | 1.40/1.99 | 4.44 | 1.73 | - | 137.66 | - |
| A13 | - | 7.85 | 6.10 | 2.25/2.46 | 4.58 | 7.13 | - | 141.78 | 154.44 |
| G14 | 11.40 | 7.01 | 6.08 | 3.77/3.09 | 4.95 | - | - | 141.01 | - |
| G15 | 11.27 | 7.34 | 5.86 | 3.23/2.57 | 4.98 | - | - | 141.11 | - |
| G16 | 13.01 | 5.46 | 5.37 | -0.54/1.38 | 4.18 | - | - | 134.47 | - |
| A17 | - | 7.71 | 5.89 | 2.72/2.45 | 5.05 | 6.65 | - | 140.00 | 155.44 |
| A18 | - | 8.13 | 6.10 | 2.76/2.94 | 4.83 | 7.50 | - | 141.21 | 153.44 |
| G19 | 13.11 | 7.22 | 5.67 | 2.45/2.76 | 4.99 | - | - | 137.01 | - |
| G20 | 13.09 | 7.56 | 5.69 | 2.62/2.56 | 4.95 | - | - | 137.38 | - |
| A21 | - | 7.92 | 6.40 | 2.64/2.42 | 4.55 | 8.09 | - | 139.51 | 155.21 |
| T22 | n.d. | 7.56 | 6.13 | 1.83/2.11 | 4.77 | 1.74 | - | 139.36 | - |
| T23 | n.d. | 7.05 | 5.67 | 1.25/1.44 | 4.56 | 1.25 | - | 138.30 | - |
| A24 | - | 8.14 | 5.71 | 2.77/2.77 | 4.92 | 7.76 | - | 141.28 | 155.00 |
| G25 | 12.69 | 7.90 | 5.12 | 2.66/2.57 | 4.94 | - | - | 137.98 | - |
| G26 | 12.59 | 8.02 | 6.05 | 2.78/2.70 | 5.08 | - | - | 138.24 | - |
| T27 | 13.71 | 7.10 | 6.00 | 1.88/2.20 | 4.90 | 1.40 | - | 137.52 | - |
| G28 | n.d. | 7.98 | 5.55 | 2.43/2.56 | 5.01 | - | - | 139.39 | - |
| C29 | - | 7.93 | 6.07 | 2.42/2.81 | 5.06 | 6.27 | 8.00/8.32 | 142.75 | 101.4 |
| G30 | 10.98 | 8.25 | 6.19 | 2.65/2.90 | 5.07 | - | - | 138.20 | - |
| G31 | 10.79 | 7.74 | 6.38 | 2.65/2.78 | 5.10 | - | - | 138.15 | - |
| T32 | n.d. | 7.68 | 6.30 | 2.37/2.51 | 4.89 | 1.92 | - | 140.03 | - |
| A33 | - | 7.83 | 6.04 | 2.33/2.45 | 4.55 | 7.70 | - | 140.65 | 154.16 |

n.d. = not determined; values written in red color are the unusually upfield-shifted G16-H8 and H2’.

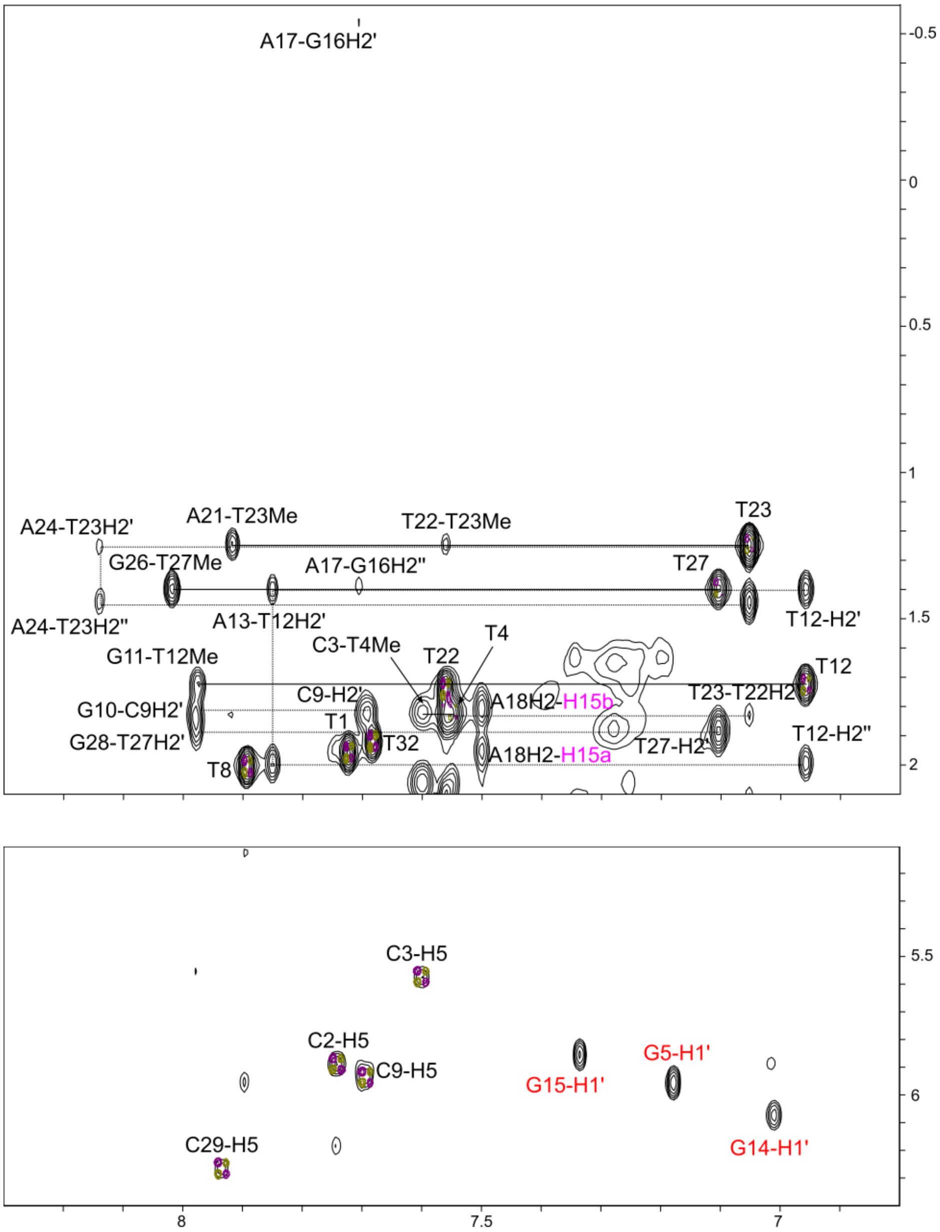


**Figure S11.** (Above) Superposition of NOESY (250 ms mixing time, only negative peaks in black are shown) and DQF-COSY spectra showing the H8/H6-T methyl ($\omega_2$-$\omega_1$) spectral region and (below) superposition of NOESY (60 ms mixing time) and DQF-COSY spectra highlighting the H8/H6-H1’ ($\omega_2$-$\omega_1$) and also cytosine H6-H5 ($\omega_2$-$\omega_1$) spectral region of CBA0mod + 1 eq. codeine (1.8 mM strand concentration). Residues adopting *syn* conformation are written in red. For the DQF-COSY spectrum, positive and negative phase peaks are colored in purple and gold, respectively. Experiments were done with a 1.8 mM strand concentration at 298 K in 110Na with a 90% buffer/10% $D_2O$ solvent system + 0.44% ($^v/_v$) 5 mM DSS-$d_6$ (pH was adjusted to 6.96).

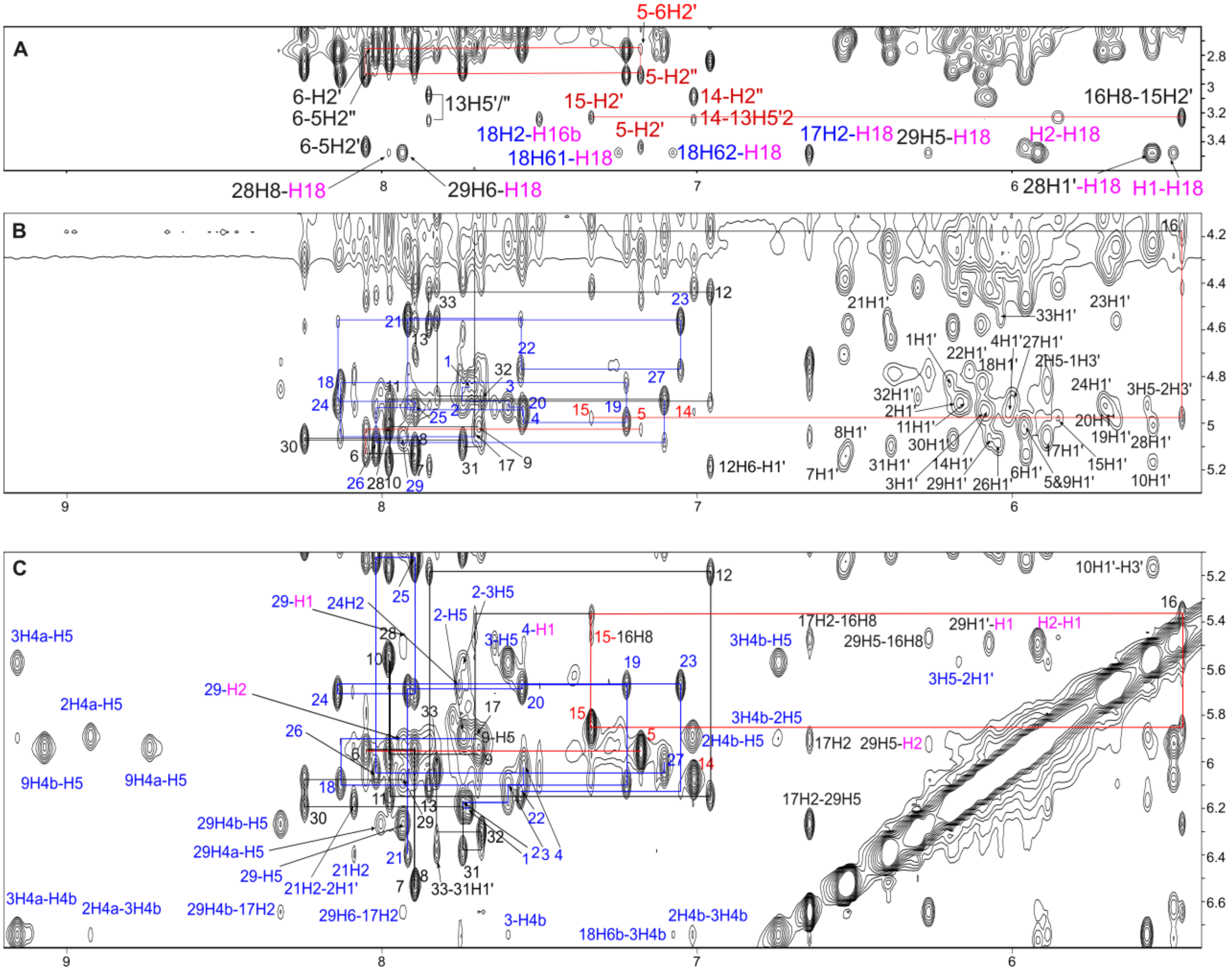


**Figure S12.** Spectral assignment of CBA0mod+ 1 eq. codeine (1.8 mM strand concentration). NOESY spectrum (250 ms mixing time) highlighting the (A) H8/H6-H2’ ($\omega_2$-$\omega_1$) spectral region for *syn* G14 and *syn* G5, as well as the A13 H8-H5’/” region, (B) H8/H6-H3’ ($\omega_2$-$\omega_1$) and (C) H8-H1’ ($\omega_2$-$\omega_1$) spectral regions. Residues adopting *syn* conformation (G5, G14, and G15) are written in red. Other residues are in anti. Residues that are involved within the 5’-overhang (T1-T4) and the third loop (A18 to G28), which forms a triplex domain, are annotated in blue. The blue line follows the NOE walk for the residues that are involved in the triplex domain formation. In particular, red boxes are used to highlight *syn-anti* steps. The rest of the NOE walk is indicated with black lines. Ligand resonances are written in magenta. All spectra were recorded at 298 K in 110Na with a 90% buffer/10% $D_2O$ solvent system + 0.44% ($^v/_v$) 5 mM DSS-$d_6$.

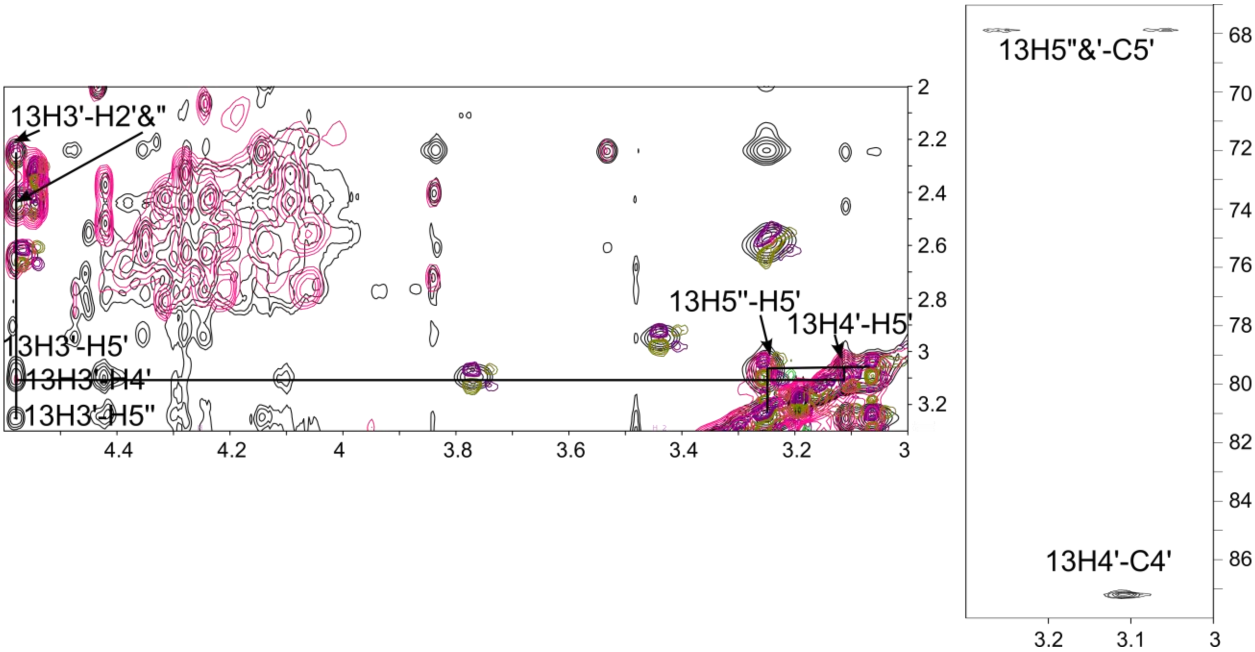


**Figure S13. (**Left**)** Superposition of NOESY (200 ms mixing time, + phase = black, - phase peaks are not shown for clarity), DQF-COSY (+ phase = purple, - phase = gold) and Clean-TOCSY (+ phase = pink, - phase = green) to show the assignment of A13 H4’ and H5” of codeine-bound CBA0mod. (Right) A portion of the HSQC spectrum showing the carbon assignment of A13 C4’ and C5’ to confirm the assignment of the sugar protons. All spectra were recorded employing 1.8 mM strand concentration at 298 K in 110Na with a 100% $D_2O$ solvent system + 0.44% ($^v/_v$) 5 mM DSS-$d_6$ unless otherwise stated. The HSQC experiment was done in a 90% buffer/10% $D_2O$ solvent system.

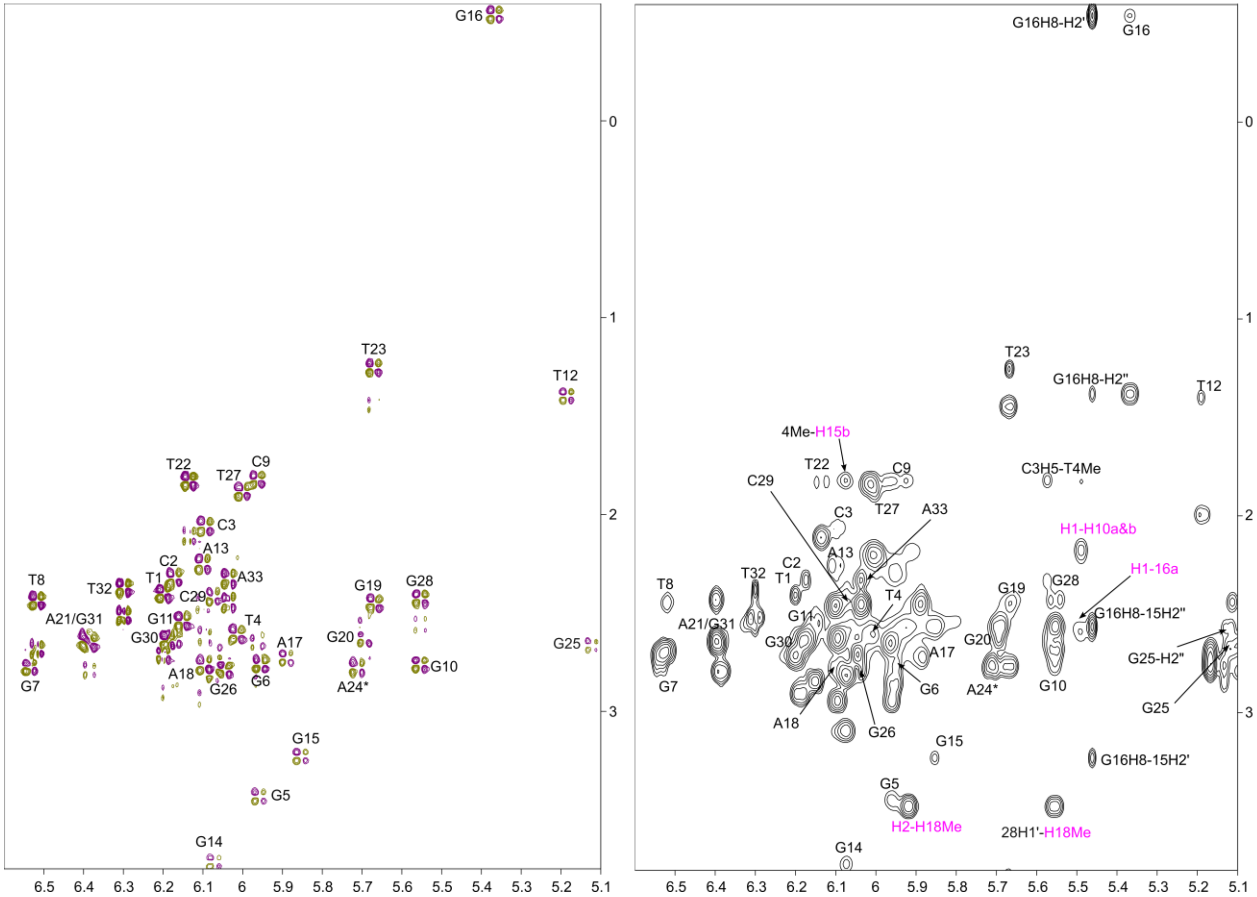


**Figure S14.** (Left) DQF-COSY and (Right) NOESY (60 ms mixing time) spectra of CBA0mod+ 1 eq. codeine (1.8 mM strand concentration) highlighting the H1’-H2’/” spectral region ($\omega_2$-$\omega_1$). Except as explicitly annotated, written labels are for H1’-H2’ cross peaks. Ligand resonances are written in magenta. Experiments were done at 298 K in 110Na with a 90% buffer/10% $D_2O$ solvent system + 0.44% ($^v/_v$) 5 mM DSS-$d_6$.

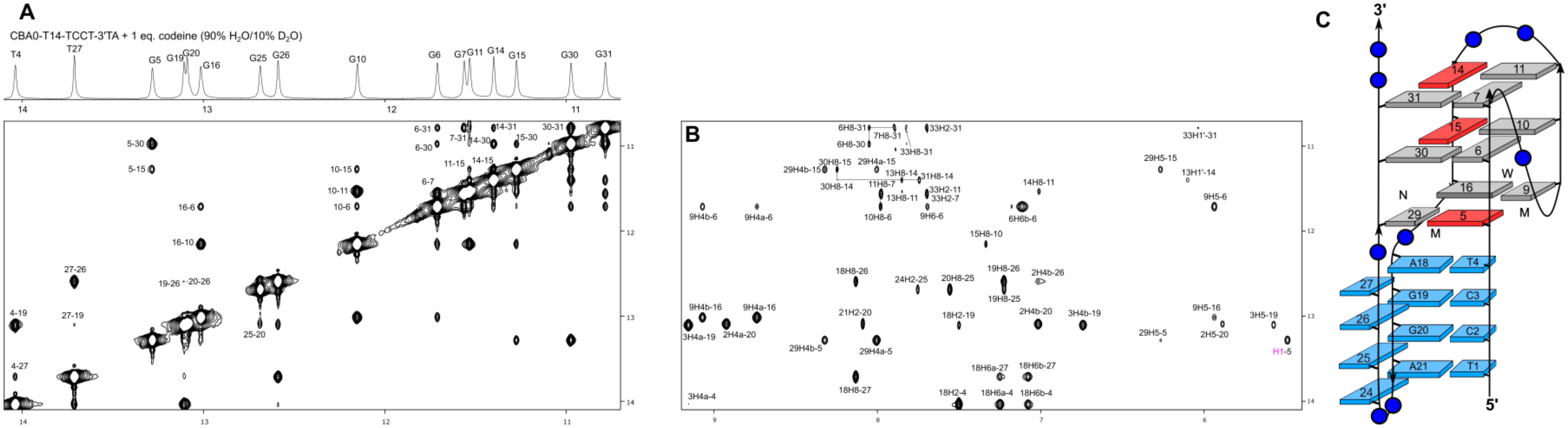


**Figure S15.** (A) Overlay of CBA0mod+ 1 eq. codeine 1D $^1H$ spectrum above a portion of the NOESY spectrum (250 ms mixing time) highlighting the imino-imino proton spectral region ($\omega_2$-$\omega_1$). (B) A portion of the NOESY spectrum (250 ms mixing time) highlighting the H8/H6-H1/H3 (aromatic-imino protons) ($\omega_2$-$\omega_1$) spectral region, and (C) the proposed schematic structure of the folding adopted by the codeine aptamer CBA0mod. Ligand resonances (H1, the aromatic proton of the codeine, in **Figure S13B**) are annotated in magenta. In the schematic, grey and red boxes denote *anti-* and *syn*-deoxyguanosine (dG), while the blue boxes indicate the residues involved in the triplex formation. W, M, N = wide, medium, narrow grooves, respectively. Experiments were performed with a 1.8 mM strand concentration at 298 K in 110Na with a 90% buffer/10% $D_2O$ solvent system + 0.44% ($^v/_v$) 5 mM DSS-$d_6$.

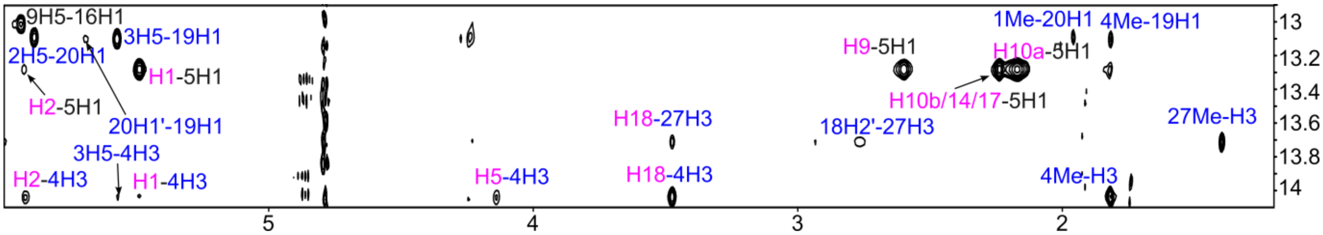


**Figure S16.** A portion of CBA0mod+ 1 eq. codeine NOESY spectrum (250 ms) highlighting the codeine (written in magenta)-DNA NOE contacts. DNA proton resonances for the quadruplex and triplex domains are colored in black and blue, respectively. Experiments were done with a 1.8 mM strand concentration at 298 K in 110Na with a 90% buffer/10% $D_2O$ solvent system + 0.44% ($^v/_v$) 5 mM DSS-$d_6$.

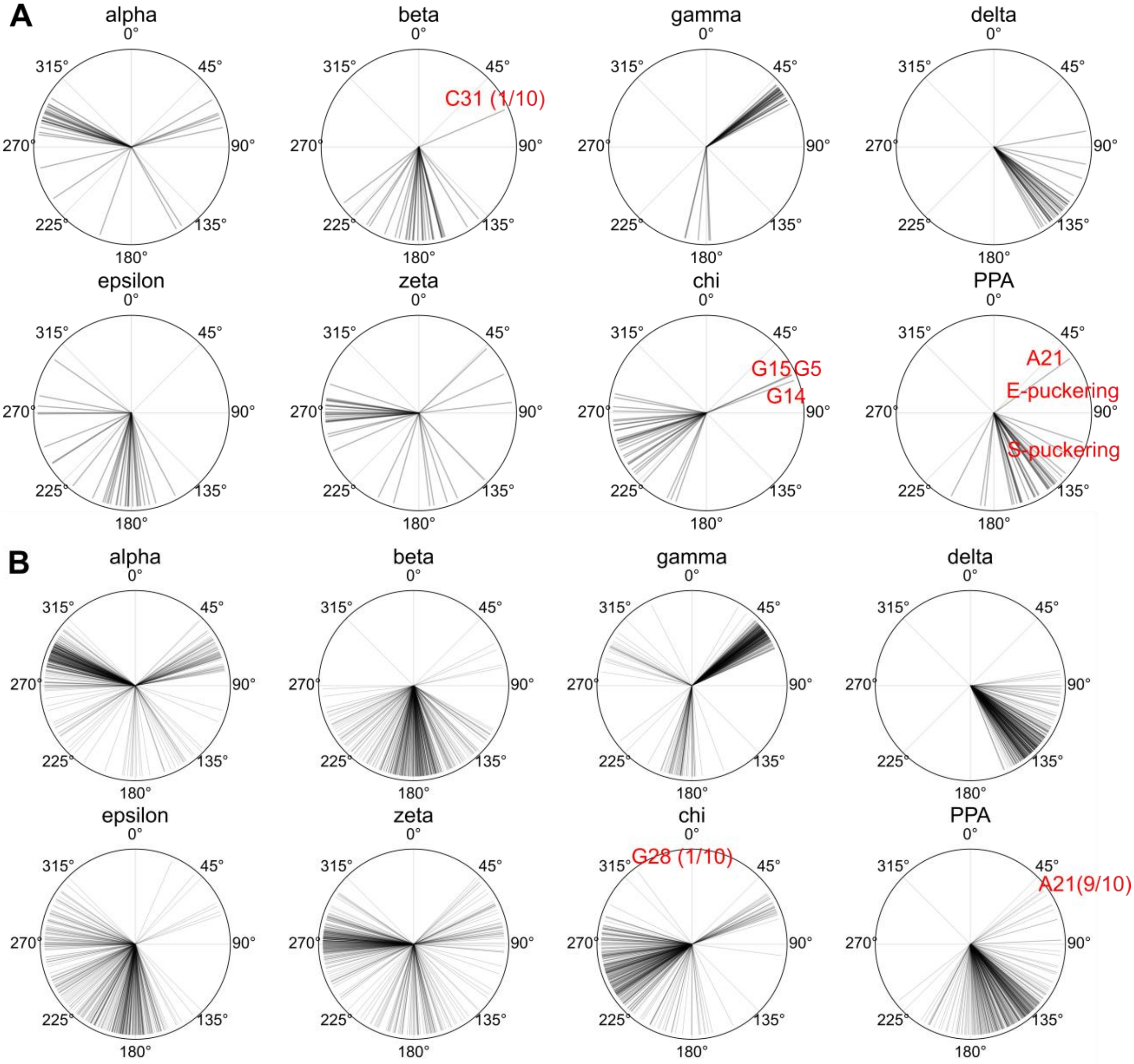


**Figure S17.** Conformational wheel describing the exocyclic and glycosidic torsion angles, as well as the pseudorotation phase angle (PPA) of the CBA0mod (A) lowest-energy structure and (B) structural ensemble of ten lowest-energy structures. In (A), *syn* G5, G14, and G15 glycosidic torsion angles are highlighted, along with the outlier for the A21 sugar pucker that is found to adopt east puckering. Outliers in the glycosidic torsion angle chi (G28 adopts a high *anti* angle in one out of 10 structures) and the pseudorotation phase angle (A21 sugar adopting northeast to east puckering in 9 out of 10 structures) are noted.

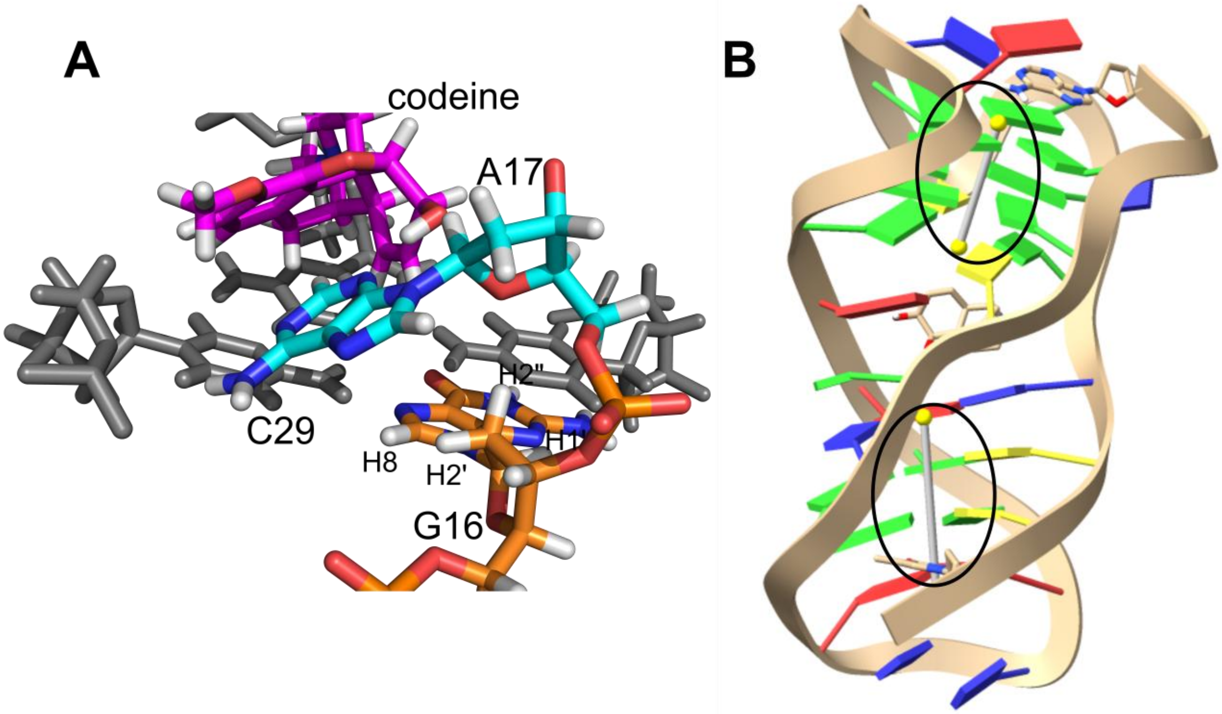


**Figure S18.** Visualization of the lowest-energy CBA0mod structure showing the relative orientation (A) G16 and A17 residues as well as (B) the quadruplex and triplex domains. The base planes of G16 and A17, as well as the principal axes of the quadruplex and triplex domains, were determined by connecting the centers of the tetrad and triplex base-stacking planes in ChimeraX and are shown to indicate the non-coaxial arrangement of the two domains.

Note:
G16 plane: plane/centroid [27.28355556 29.32644444 35.65977778] with normal [0.20904866 0.07250042 -0.975214 ]
A17 plane: (plane/centroid [32.40644444 27.45577778 33.52211111] with normal [-0.81083774 -0.07743058 0.58012642]
Calculate the angle between two normal vectors to obtain the G16 to A17 tilt angle.

T1:A21:A24 center of mass: (43.18, 32.23, 20.81)
C2:G20:G25 center of mass: (41.02, 31.67, 23.36)
C3:G19:G26 center of mass: (38.99, 31.12, 25.81)
T4:A18:T27 center of mass: (36.93, 30.66, 29.12)
G5:G9:G16:G29 center of mass: (29.19, 33.35, 35.62)
G6:G10:G15:G30 center of mass: (28.22, 33.74, 39.18)
G7:G11:G14:G31 center of mass: (26.28, 34.38, 42.78)
Define direction vectors for each central ‘line’ from each domain and calculate the angle between the two vectors

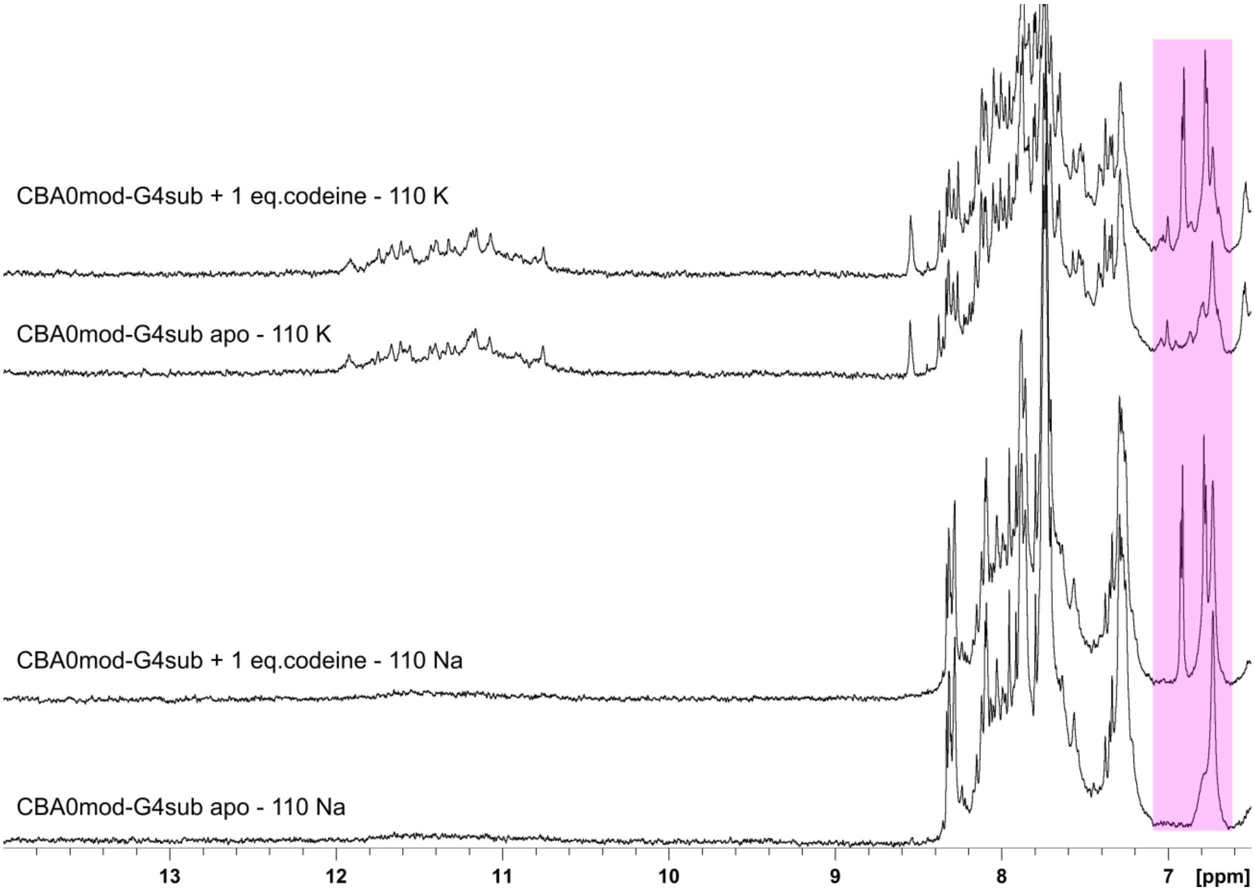


**Figure S19.** 1D $^1H$ NMR spectra of the CBA0mod-G4sub variant, both free and 1 eq.-added codeine, for an attempt in which the GCGC tetrad was substituted with a G-tetrad through C to G mutations. Spectra were recorded with a 0.1 mM strand concentration at 298 K in either 110K or 110Na buffer with a 90% buffer/10% $D_2O$ solvent system + 0.44% ($^v/_v$) 5 mM DSS-$d_6$. The purple box highlights the spectral region where the two aromatic hydrogen atom resonances of unbound codeine (H1 & H2) can be observed.

**Table S5.** NMR restraints and structural statistics for CBA0mod aptamer and pG4-StrepNBC

| Systems | CBA0mod:codeine | pG4-strepNBC |
| --- | --- | --- |
| **NOE distance restraints** | | |
| Intra-residual-DNA | 144 | 85 |
| Inter-residual/ | 283 | 153 |
| exchangeable | 115 | 76 |
| Intermolecular DNA and codeine | 41 | n.a. |
| **Other restraints** | | |
| Hydrogen bonds | 78 | 44 |
| Dihedral angles | 65 | 39 |
| Planarity | 49 | 30 |
| Chirality | 165 | 100 |
| **Structural statistics** | | |
| **Pairwise heavy atom RMSD value (A°)** | | |
| All residues | 2.12 ± 0.53 | 1.28 ± 0.30 |
| Tetrad core (G-quartets and GCGC quartet) | 0.87 ± 0.25 | 0.71 ± 0.15 |
| Triplex domain | 1.28 ± 0.52 | - |
| **NOE violations:** | | |
| Number of NOE violations (>0.2 Å) | 0 | 0 |
| Maximum violation (Å) | 0.193 | 0.151 |
| Mean NOE violation (Å) | 0.003 ± 0.0004 | 0.003 ± 0.0008 |
| **Deviations from idealized geometry** | | |
| Bond lengths (A°) | 0.01±0.0001 | 0.01±0.0001 |
| Bond angles (degree) | 2.31±0.02 | 2.29±0.03 |

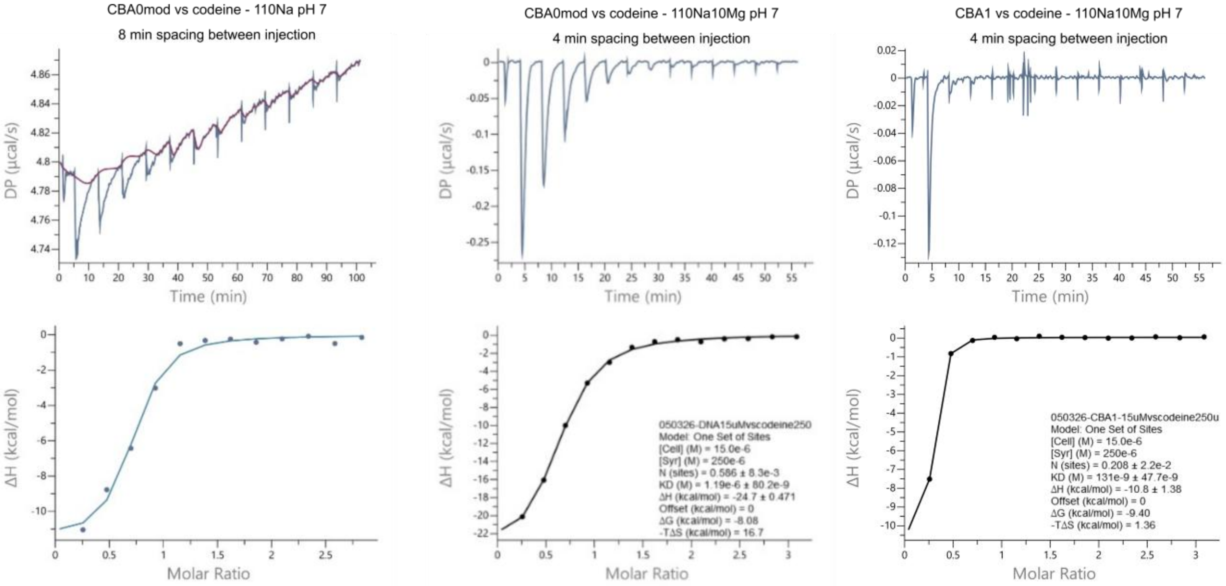


**Figure S20.** Exemplary ITC thermogram of CBA0mod and CBA1 titrated with codeine at 25 $^{o}C$ in either 110Na (20 mM sodium phosphate buffer + 90 mM NaCl, pH 7.0) or 110Na10Mg (20 mM sodium phosphate buffer + 90 mM NaCl + 10 mM $MgCl_2$, pH 7.0) buffer conditions. Upper and lower panels show the heat released for each injection step and the normalized heat versus molar ratio. Blank correction was not applied to the ITC data obtained in 110 Na buffer. Curves were fitted with a one set of binding sites model.

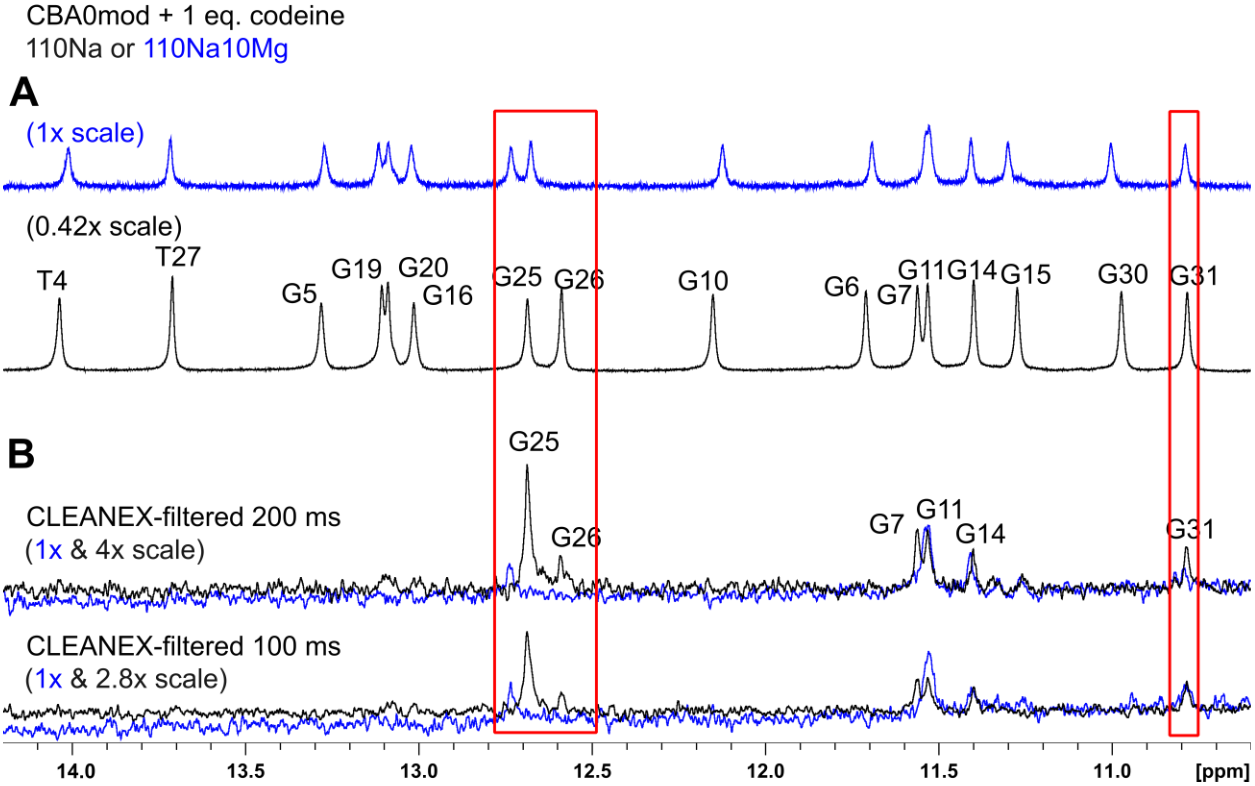


**Figure S21.** (A) 1D $^1H$ NMR and (B) CLEANEX-filtered 1D $^1H$ spectra (100 and 200 ms mixing time) of CBA0mod in either 110Na buffer, pH 7.0 (1.8 mM strand concentration) or 110Na10Mg buffer, pH 7.0 (0.25 mM strand concentration) with a 90% buffer/10% $D_2O$ solvent system + 0.44% ($^v/_v$) 5 mM DSS-$d_6$. Spectra were recorded at 298 K. Black and blue colours were used for spectra recorded in 110Na and 110Na10Mg buffer, respectively. Spectra scaling was done accordingly to give a similar comparison of peak height using G14 height as reference. Red boxes highlight the reduction in G25, G26 (two residues in the triplex domain), and G31 imino proton intensities when comparing CLEANEX data done in 110Na and 110Na10Mg buffer. The number of scans for the CLEANEX experiments is 64 and 1k, respectively, for samples in 110Na and 110Na10Mg.

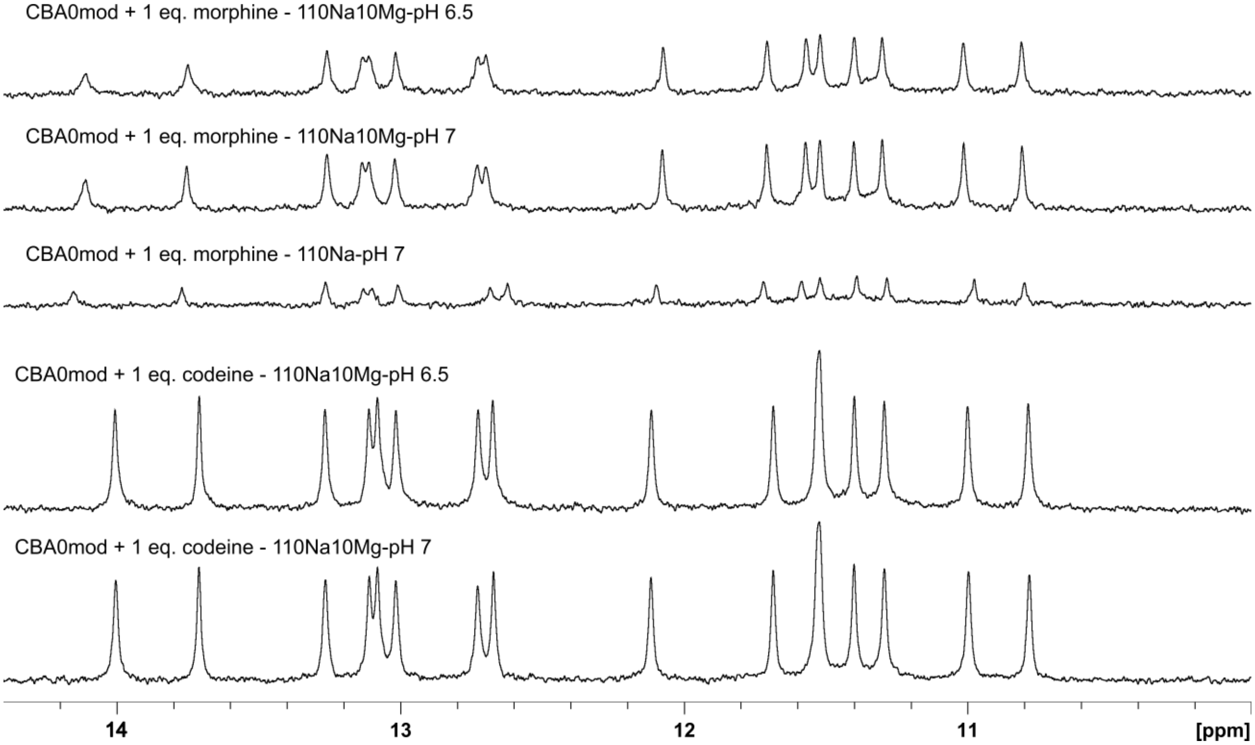


**Figure S22.** 1D $^1H$ NMR spectra of 1 eq. morphine- or codeine-added CBA0mod in different buffer conditions. Experiments were done with a strand concentration of 0.15 mM at 298 K in either 110Na or 110Na10Mg buffer with a 90% buffer/10% $D_2O$ solvent system + 0.44% ($^v/_v$) 5 mM DSS-$d_6$ (pH 7.0). HCl was added to lower the pH to 6.5.

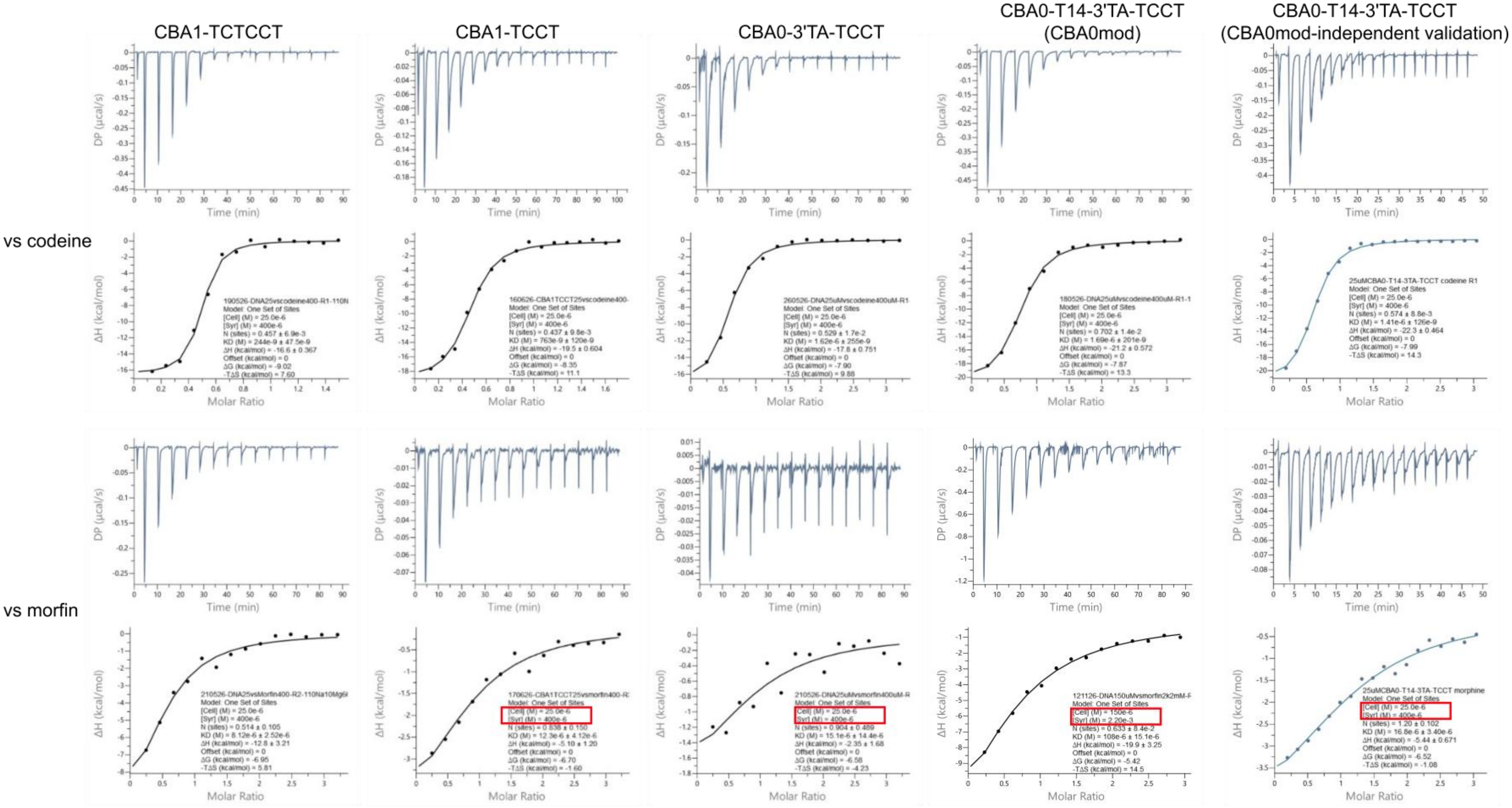


**Figure S23.** Representative ITC thermograms of either codeine or morphine titration towards 4 codeine aptamer variants. Experiments were done at 25 $^{o}C$ in the 110Na10Mg buffer condition (20 mM sodium phosphate buffer + 90 mM NaCl + 10 mM $MgCl_2$, pH 6.6). Upper and lower panels show the heat released for each injection step and the blank-corrected normalized heat versus molar ratio. Curves were fitted with a one set of binding sites model. Red boxes around the fitting data for several codeine aptamer variants against morphine highlight the concentration used in the experiment. For morphine titration against codeine aptamers with TCCT variants, data from 25 µM [cell] (receptor) concentration were excluded from analysis, as the relatively weak affinity (high $K_D$) compared with the receptor concentration resulted in insufficient reliability for the fitting.

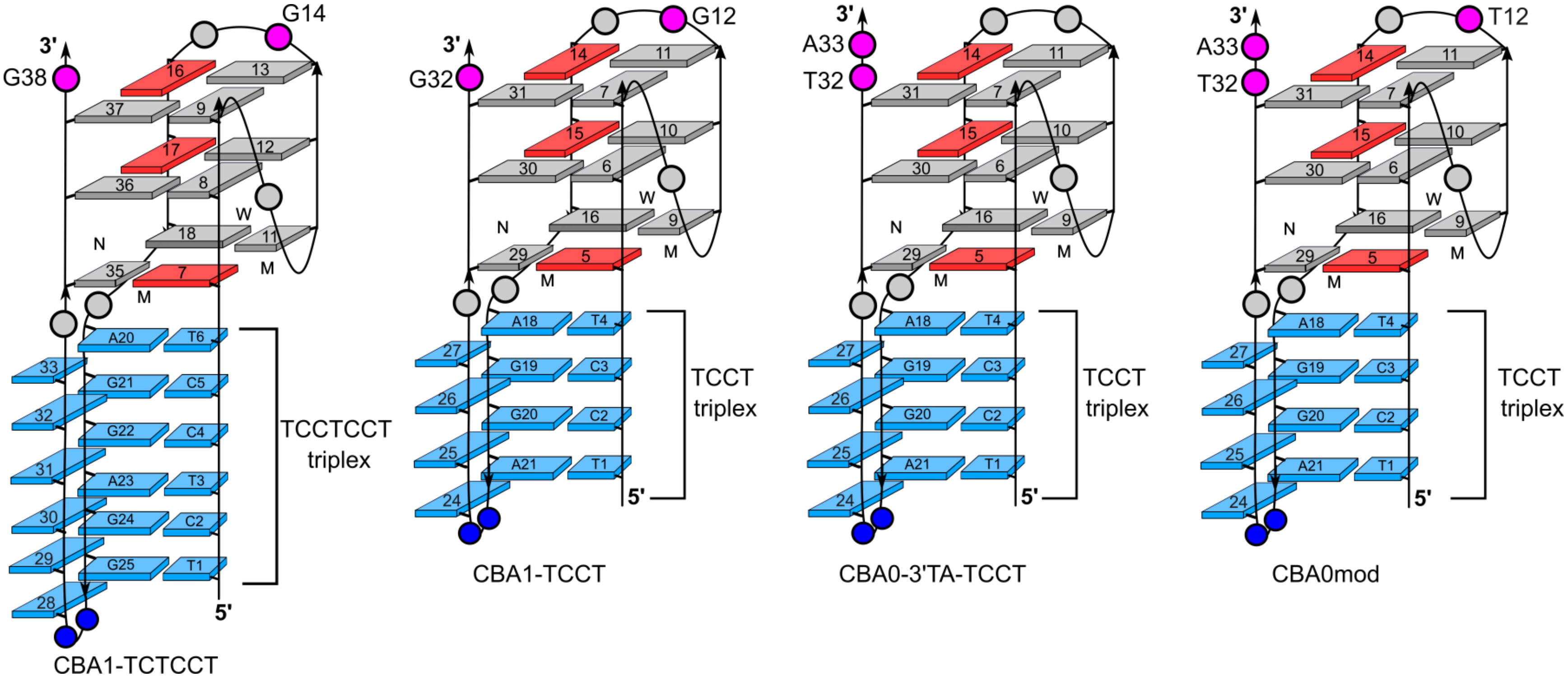


**Figure S24.** Proposed schematics for the secondary structures of CBA aptamer variants used in the ITC experiments based on the established structure of CBA0mod. The argument is based on the similarity of the 1D $^1H$ imino proton profiles. Triplex domains are colored in blue. The red and grey boxes in the tetrahelical domains denote residues having *syn* and *anti* glycosidic torsion angles, respectively. The intervening sequences are labeled with grey and magenta circles, with the latter signifying the sites of sequence modifications during the development of CBA aptamer variants.

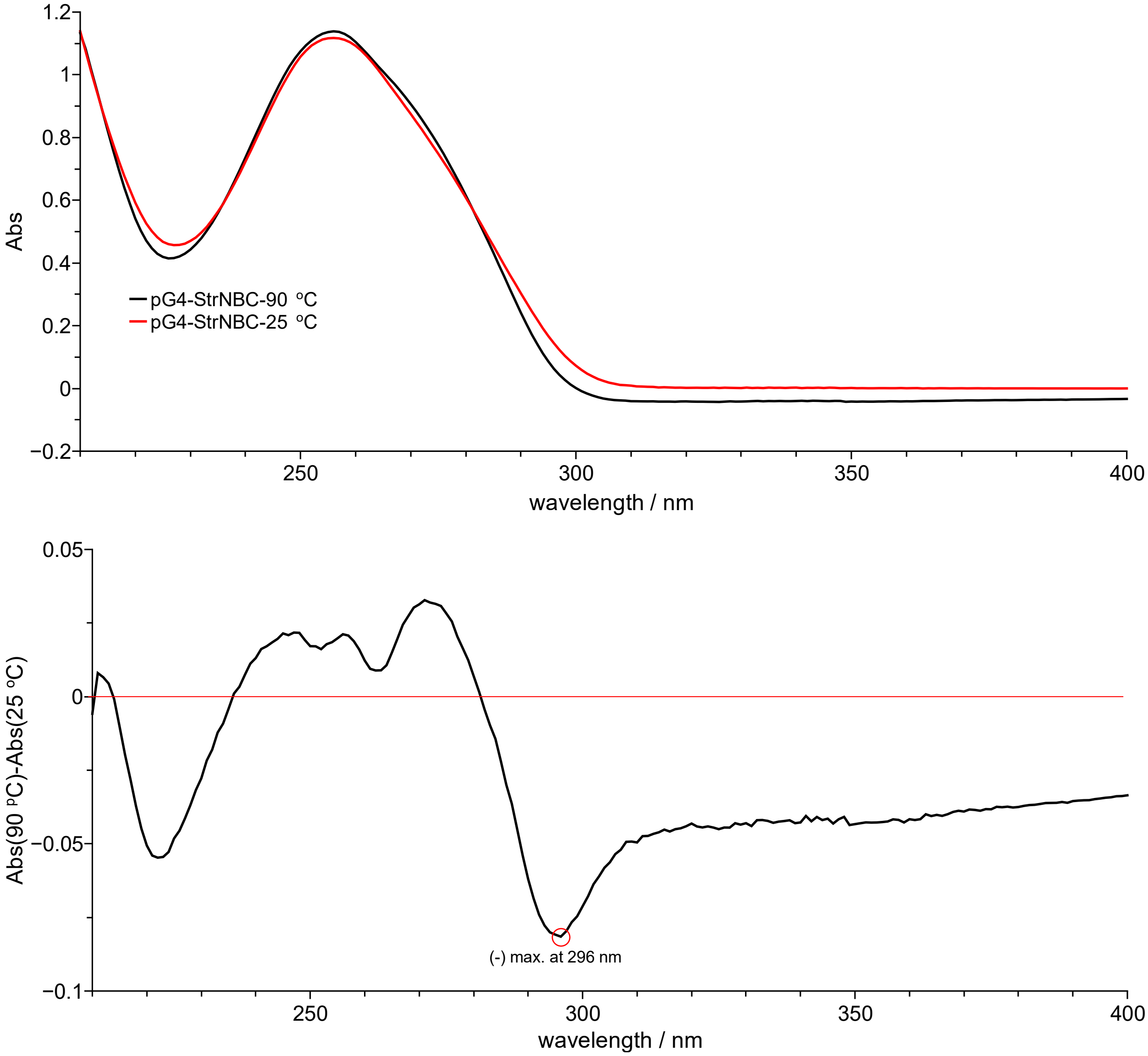


**Figure S25.** (Above) Blank-corrected absorption spectra of StrNBC at 25°C and 90°C. (B) Thermal difference spectra of StrNBC. Experiments were done with a strand concentration of 5 µM in 20 mM sodium phosphate buffer + 90 mM NaCl, pH 7.0.

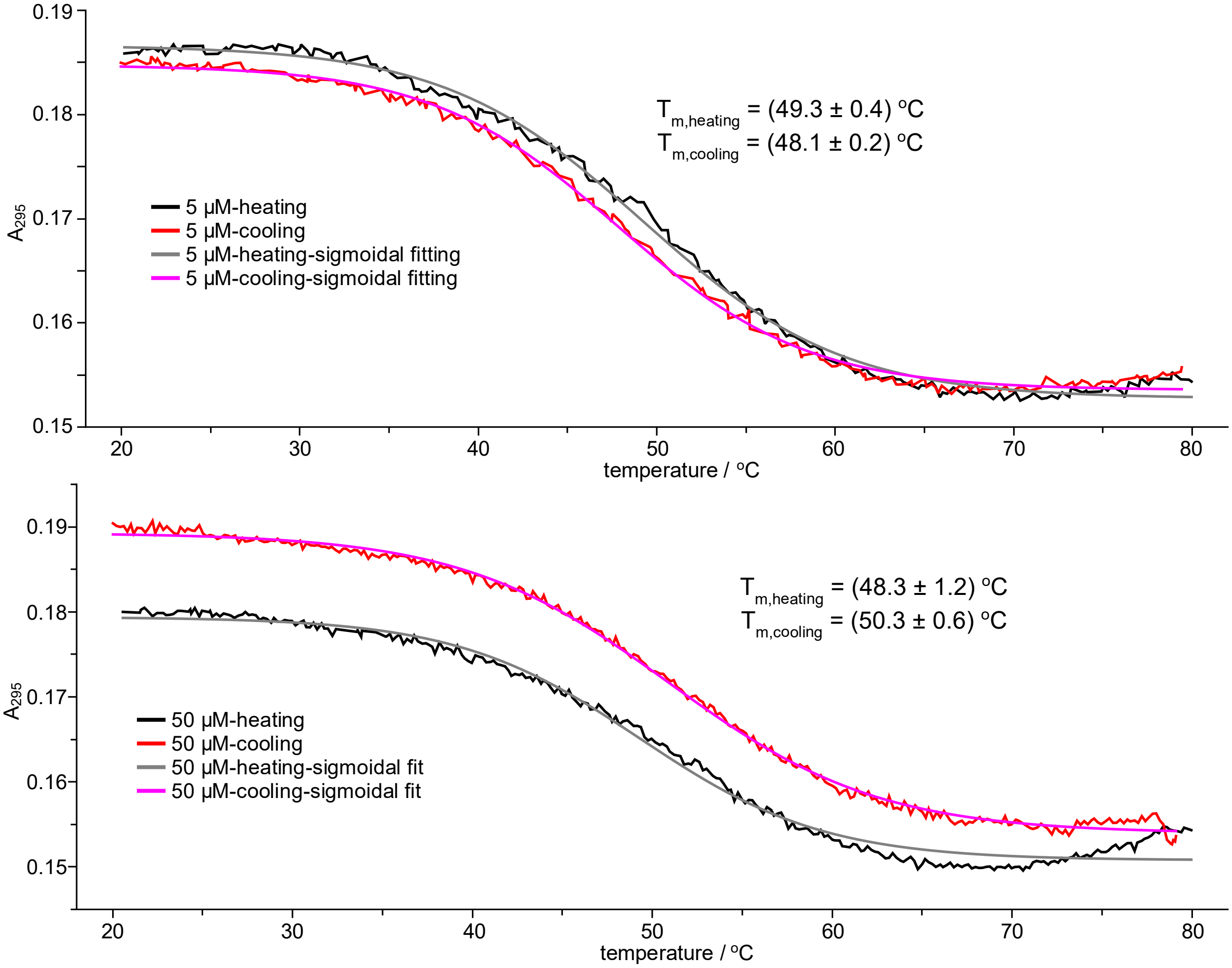


**Figure S26.** Representative raw StrNBC UV melting curves and the fitted melting curve. Experiments were done in 20 mM sodium phosphate buffer + 90 mM NaCl, pH 7.0, with either 5 or 50 µM DNA strand concentration. Averaged melting temperatures and standard deviation values were from three independent measurements.

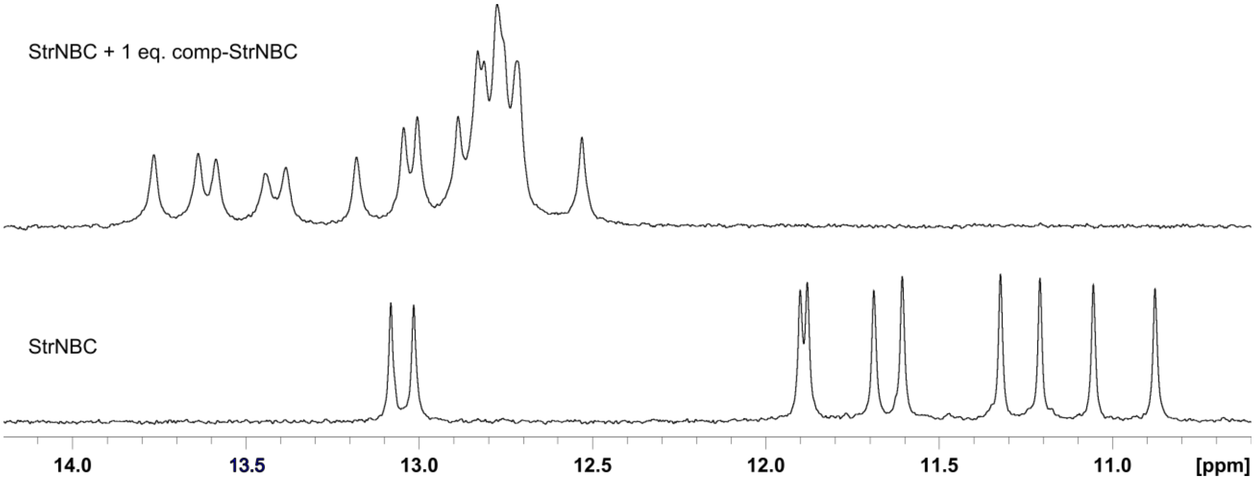


**Figure S27.** 1D $^{1}H$ NMR spectra of StrNBC (0.2 mM strand concentration), either free or added with the complementary sequence of StrNBC (comp-StrNBC). Spectra were recorded at 298 K in a 110Na buffer system with a 90% buffer/10% $D_2O$ solvent system + 0.44% ($^{v}/_{v}$) 5 mM DSS-$d_6$ (pH 7.0).

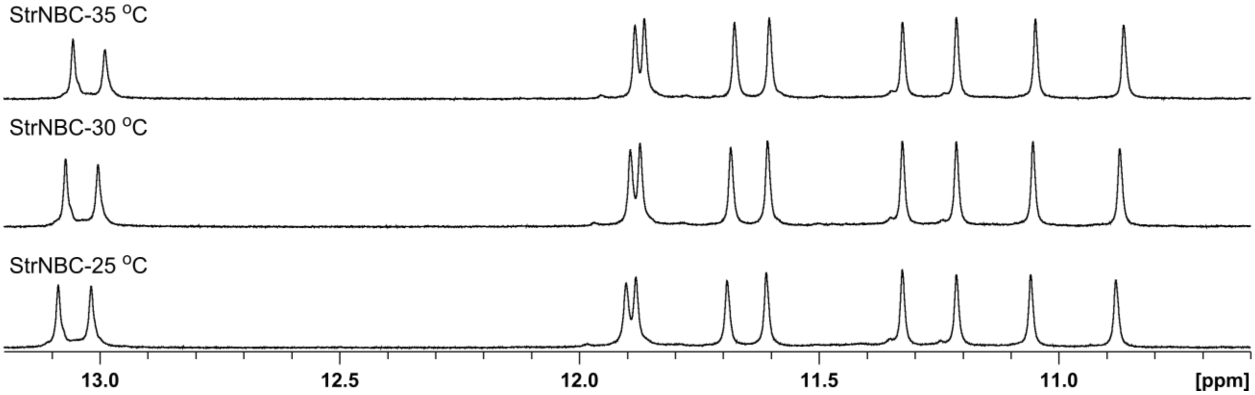


**Figure S28.** 1D $^1H$ NMR spectra of StrNBC recorded at three different temperatures. Experiments were done with a 2.3 mM strand concentration in a 110Na buffer system with a 90% buffer/10% $D_2O$ solvent system + 0.44% ($^v/_v$) 5 mM DSS-$d_6$. pH was adjusted to 6.85

#### Spectral assignment of StrNBC

StrNBC: 5’-C GGG T CGG TCA GGG TA CGG A-3’

A similar strategy to that used in CBA0mod assignment was employed to assign StrNBC NMR spectra in natural abundance. Again, as a starting point, DQF-COSY and NOESY at a low mixing time (60 ms mixing time) revealed the presence of 3 thymine H6-methyl protons and 4 cytosine H6-H5 correlations and 3 other strong NOE cross-peaks (**Figure S29).** From the combination of HSQC and HMBC, they can again be identified as dGs adopting a *syn* glycosidic conformation (**Figure 6**, later assigned to G2, G12, and G13**).**

An uninterrupted NOE walk with a pattern of A-C-G-G-A established the assignment of the last 5-nts run, likely perceived to be one A residue from the loop, the $4^{th}$ column comprising a CGG walk, and the 3’-A overhang (**Figure S30 C & D**). Another continuous NOE walk starting from a C (determined to be C6) can be followed up to A11, establishing the $2^{nd}$ column comprising of another CGG walk and the lateral loop TCA. Again, an H8 of a *syn* dG (determined to be G12) shows a NOE contact to A11 H4’ H5’, and H5” (**Figure S29)**, a pattern also seen in the lateral loop arrangement of CBA0mod. Here, a reverse NOE walk typical for *syn-syn* steps can be followed for G12 and G13, followed by further continuous NOE contacts to T15, establishing the “third” G-column comprising *syn* G12, *syn* G13, and *anti* G14.

From the principle of exclusion, a G2 to G4 NOE walk can thus be followed. A square pattern typical for *syn-anti* step can be deduced for G2 and G3, thereby again establishing the first G-column consisting of *syn* G2, *anti* G3, and *anti* G4. Apparently, there is no NOE contact connecting G2 and C1 as the last residue to be assigned (**Figure S30D).**

With the help of the HMBC experiment, the H1 of each guanine residue can be suggested, as 11 out of 12 peaks can be observed for the H1-C5 correlation (**Figure 6).** From the principle of exclusion, the unobserved pair can simply be assigned to the G2-H1. Again, when looking at the chemical shift distribution, there seem to be 8 G imino proton signals having a chemical shift distribution within the Hoogsteen hydrogen-bonded imino region and 2 other G-H1 having a typical chemical shift range for Watson-Crick base pairing (**Figure S30B**). Thus, the formation of two stacked G-tetrads with the same tetrad polarity (homopolar) can be suggested. Two out of 4 sets of NOE walks (e.g., G18-H1 to G3-H8; G19-H1 to G3-H8; G19-H1 to G4-H8) can be observed (**Figure S30E**). The homopolarity nature of the two stacked G-tetrads is also confirmed from the H1-H1 NOE connectivity (strong NOE cross-peaks for G3-H1 to G4-H1, G12-H1 to G13-H1, G18-H1 to G19-H1). G7 and G8 relations cannot be observed unambiguously as the chemical shifts of these two iminos are too close to be resolved under these conditions (**Figure S30B)**

The other two G iminos, G2 and G14, show strong NOE contacts to C17 and C6 amino protons, respectively, suggesting that G2:C17 and G14:C6 Watson-Crick base pairs are formed (**Figure S30E**). Nonetheless, C6 and C17 H5 also display NOE contacts to G2 and G14 H8, respectively, again suggesting that the G2:C17 and G14:C6 pairs are also in the same plane, thus making a GCGC tetrad. Similar to the CBA0mod assignment, G2-H1 and G14-H1 also display strong NOEs to G18-H1 and G7-H1 of the middle tetrad, respectively, suggesting the heteropolarity nature of the tetrad stacking (**Figure S30B)**. It is further supported by the observation of cytosine amino protons contact to the guanines in the middle tetrad (C6 amino protons to G3-H1, C17 amino protons to G13-H1, **Figure S30E**).

In summary, StrNBC can be suggested to fold into another pseudo G-quadruplex fold similar to that of the CBA0mod quadruplex domain (see definition of pseudo G-quadruplex in the main text). The tetrad core of the StrNBC is composed of a bottom GCGC tetrad, followed by the middle tetrad with the polarity order (from donor to acceptor) of G3 → G7 → G13 → G18, and the upper tetrad with the polarity order of G4 → G8 → G12 → G19 (**Figure S30E)**.

After stereospecific assignment of H2’ and H2” via a low-mixing-time (60 ms) NOESY experiment, a DQF-COSY experiment was used to determine the puckering of the sugars. Residues 1 to 19 can be determined to predominantly adopt south puckering, again from the observation of stronger H1’-H2’ COSY cross-peaks than the H1’-H2” peaks. The sugar pucker of residue 20 (3’A) was left unassigned, as the intensities between the two cross-peaks are similar, likely reflecting south-north interconversion with similar population of both conformations **(Figure S31)**. Finally, with a 200 ms CLEANEX filter, only the G2, G4, and G14 imino proton signals are observed. Both G2 and G14 are indeed located at the bottom tetrad and are more exposed to the bulk water than the middle tetrad counterpart. Meanwhile, G4 is located at the upper tetrad together with G8, G12, and G19. The difference in the rate of exchange with water may also suggest the formation of a capping structure by the $2^{nd}$ lateral loop (TCA) and/or the 3’-overhang, reducing access of water to the labile protons of these residues (**Figure 6)**.

**Table S6.** Chemical shift list of StrNBC in 20 mM sodium phosphate pH 7.0 + 90 mM NaCl at 30 $^{o}C$.

| | H1/H3 | H8/H6 | H1’ | H2’/” | H3’ | H2 (dA)/H5(dC) MeH7(dT) | Aminos (dC H4a&b) | C8/C6 | C2 (dA) /C5(dC) |
|---|---|---|---|---|---|---|---|---|---|
| C1 | - | 7.41 | 6.02 | 1.91/2.36 | 4.59 | 5.48 | n.d. | 143.90 | 98.27 |
| G2 | 13.07 | 7.11 | 5.96 | 3.30/2.84 | 4.88 | - | - | 140.56 | - |
| G3 | 11.69 | 8.01 | 6.13 | 2.76/3.01 | 5.12 | - | - | 137.82 | - |
| G4 | 11.33 | 7.97 | 6.62 | 2.80/2.73 | 5.18 | - | - | 138.33 | - |
| T5 | n.d. | 7.90 | 6.54 | 2.48/2.71 | 5.16 | 2.02 | - | 139.92 | - |
| C6 | - | 7.84 | 6.20 | 2.10/2.90 | 5.08 | 6.09 | 8.62/9.29 | 142.41 | 101.26 |
| G7 | 11.88 | 8.02 | 5.66 | 2.48/2.53 | 5.07 | - | - | 139.06 | - |
| G8 | 11.89 | 8.04 | 6.15 | 2.70/2.82 | 5.08 | - | - | 138.14 | - |
| T9 | n.d. | 7.51 | 6.05 | 2.14/2.44 | 4.70 | 1.84 | - | 138.82 | - |
| C10 | - | 7.52 | 6.11 | 1.86/2.31 | 4.67 | 5.78 | n.d. | 143.36 | 98.64 |
| A11 | - | 7.81 | 5.80 | 1.97/2.53 | 4.74 | 6.95 | - | 141.43 | 152.97 |
| G12 | 11.21 | 7.27 | 6.05 | 3.80/3.32 | 4.86 | - | - | 140.83 | - |
| G13 | 11.61 | 7.51 | 5.89 | 3.29/2.77 | 5.08 | - | - | 141.38 | - |
| G14 | 13.00 | 7.28 | 5.87 | 2.54/2.18 | 5.07 | - | - | 137.18 | - |
| T15 | n.d. | 7.69 | 5.94 | 1.85/2.28 | 4.86 | 1.89 | - | 139.08 | - |
| A16 | - | 7.77 | 6.02 | 2.75/2.64 | 5.00 | 7.50 | - | 141.14 | 154.61 |
| C17 | - | 7.63 | 6.06 | 2.42/2.75 | 4.88 | 5.54 | 8.23/8.3 | 142.49 | 100.38 |
| G18 | 10.87 | 7.88 | 6.17 | 2.53/2.87 | 4.86 | - | - | 137.39 | - |
| G19 | 11.06 | 7.46 | 6.20 | 2.41/2.64 | 4.89 | - | - | 138.30 | - |
| A20 | - | 8.28 | 6.38 | 2.75/2.53 | 4.72 | 7.91 | - | 142.28 | 155.03 |

n.d. = not determined

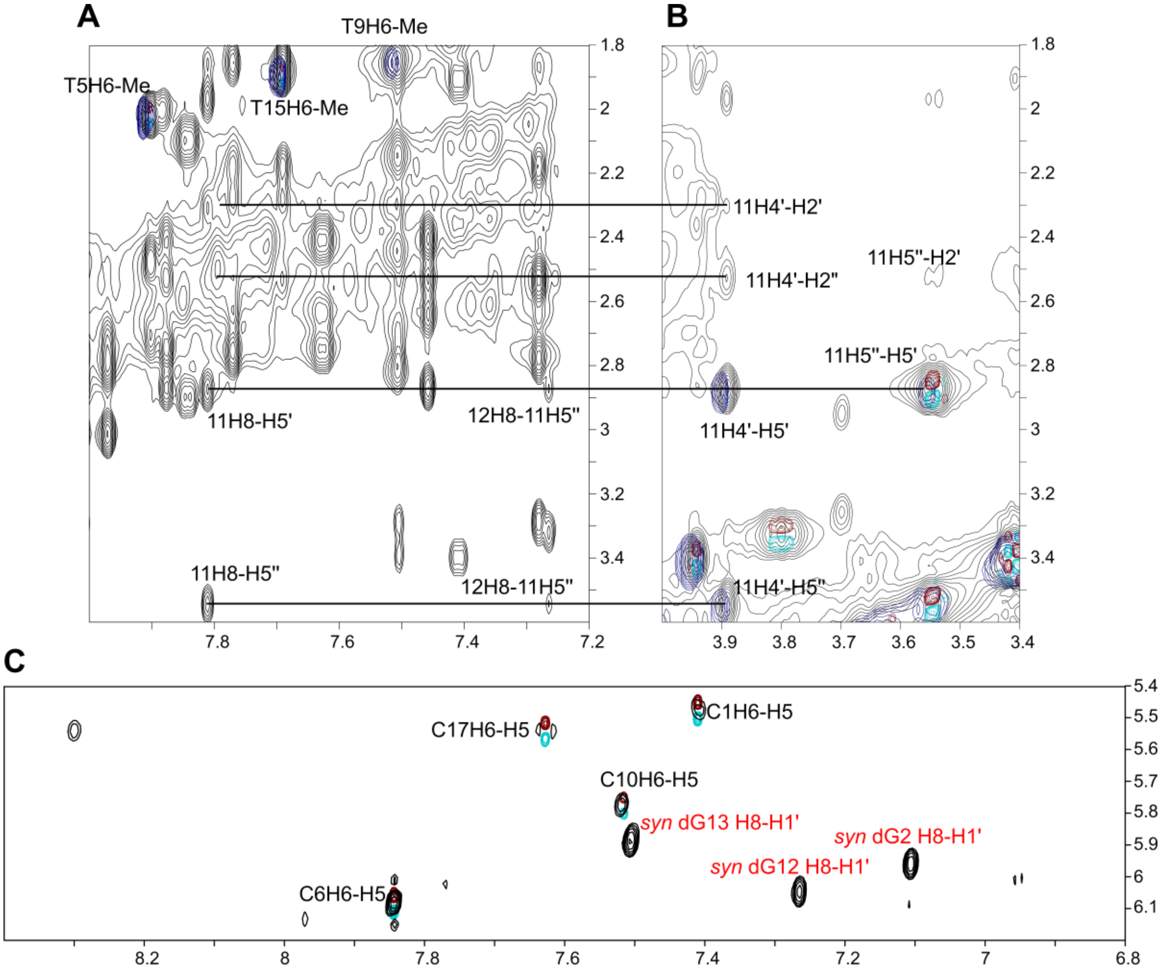


**Figure S29.** (A&B) Superposition of NOESY (250 ms mixing time, + phase = black, negative phase peaks are omitted for clarity), DQF-COSY (+ phase = brown. – phase = cyan), and TOCSY (80 ms mixing time, + phase = blue, - phase = red) spectra of StrNBC showing the (A) H8/H6-H2’/” ($\omega_2$-$\omega_1$) and (B) H4’/H5’/” – H2’/” ($\omega_2$-$\omega1$) spectral regions focusing on the assignment of the methyl group of three thymines and A11 H5’/”. (C) Superposition of NOESY (60 ms mixing time) and DQF-COSY spectra of StrNBC highlighting the H8/H6-H1’ ($\omega_2$-$\omega_1$) and also cytosine H6-H5 ($\omega_2$-$\omega_1$) spectral region. All experiments were recorded with 2.3 mM strand concentration (pH adjusted to 6.85) at 303 K in 110 Na with a 90% buffer/10% $D_2O$ solvent system + 0.44% ($^v/_v$) 5 mM DSS-$d_6$

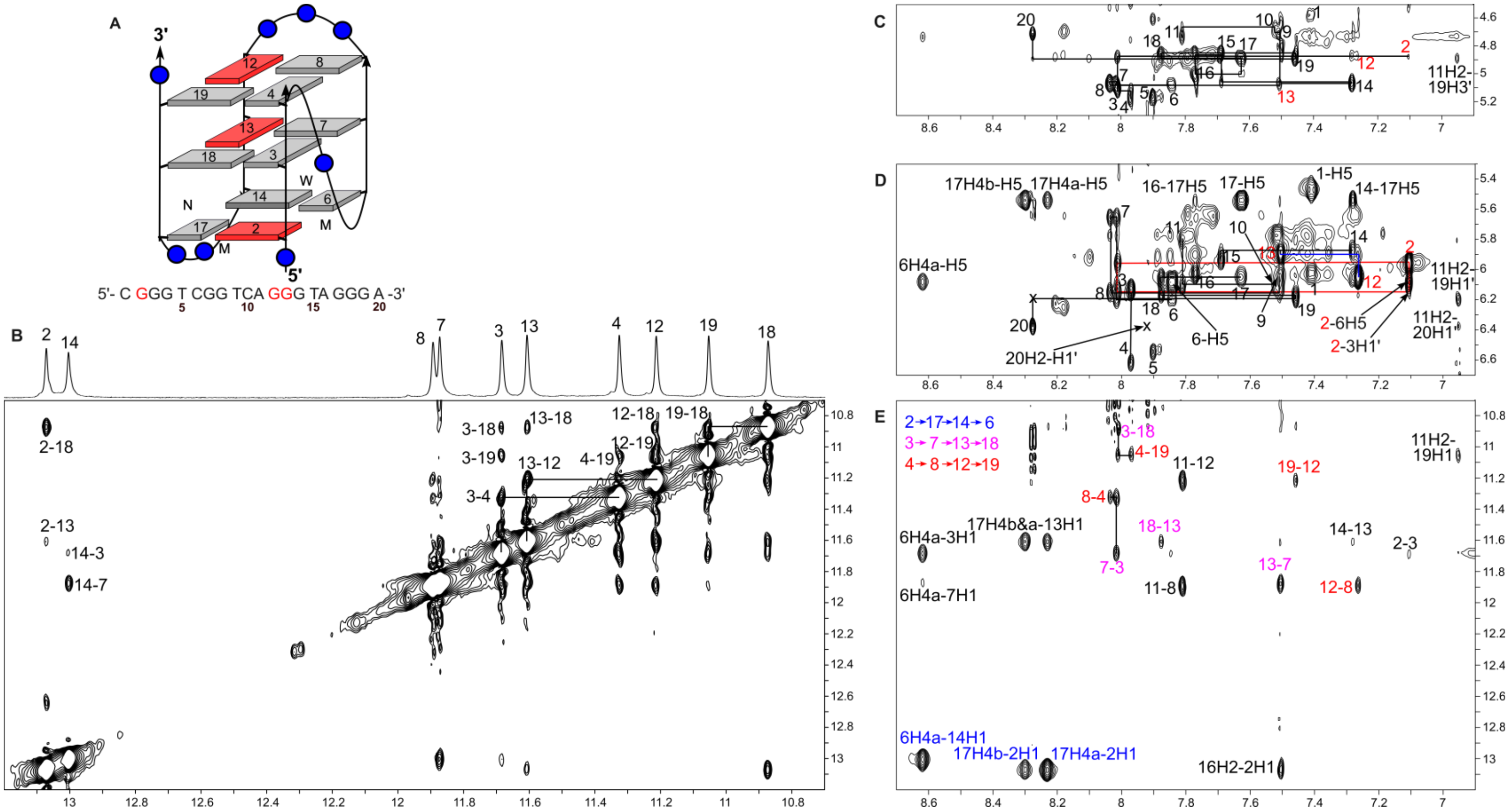


**Figure S30.** Spectral assignment of StrNBC (2.3 mM strand concentration). (A) Schematic representation of the folding adopted by StrNBC. Grey and red boxes denote *anti-* and *syn*-dG, while the blue circles indicate the flanking and intervening sequences. W, M, N = wide, medium, narrow grooves, respectively. (B) Overlay of StrNBC 1D $^1H$ spectrum above a portion of the NOESY spectrum (250 ms mixing time) highlighting the imino-imino proton spectral region ($\omega_2$-$\omega_1$). (C-E) Portions of the NOESY spectrum (250 ms mixing time) highlighting the (C) H8/H6-H3' ($\omega_2$-$\omega_1$) and (D) H8-H1' ($\omega_2$-$\omega_1$), and (E) H8-H1 (aromatic-imino protons) spectral regions. In (C & D), residues adopting *syn* conformation (G2, G12, and G13) are written in red. Other residues are in anti. In (D), the red box and blue line are used to highlight *syn-anti* and *syn-syn* steps, respectively. The rest of the NOE walk is indicated with black lines. In (E), residues are color-coded according to their respective tetrad layers. All experiments were recorded at 303 K in 110 Na with a 90% buffer/10% $D_2O$ solvent system + 0.44% ($^v/_v$) 5 mM DSS-$d_6$.

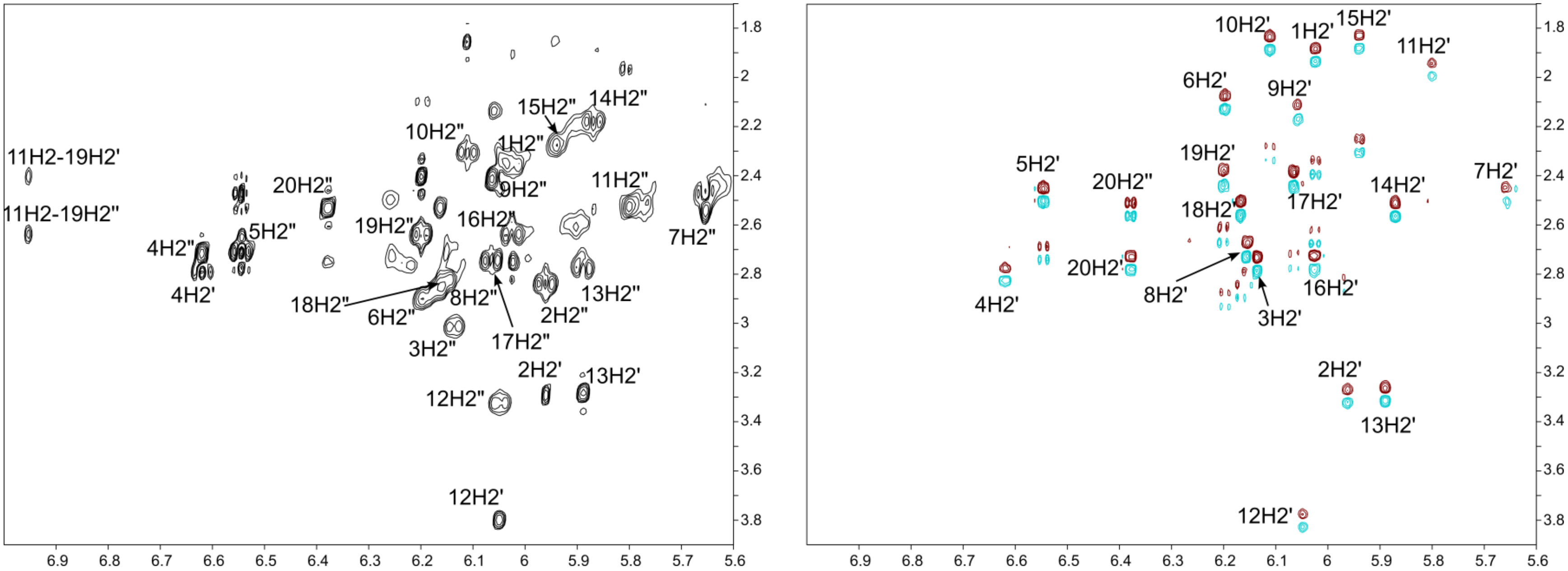


**Figure S31.** (Left) NOESY (60 ms mixing time) and (Right) DQF-COSY of StrNBC (2.3 mM strand concentration) highlighting the H1’-H2’/” spectral region ($\omega_2$-$\omega_1$). Except as explicitly annotated, written labels are for H1’-H2’’ cross-peaks in the NOESY spectrum and H1’-H2’ cross-peaks in the DQF-COSY spectrum. Ligand resonances are written in magenta. Experiments were done at 303 K in 110Na with a 90% buffer/10% $D_2O$ solvent system + 0.44% ($^v/_v$) 5 mM DSS-$d_6$.

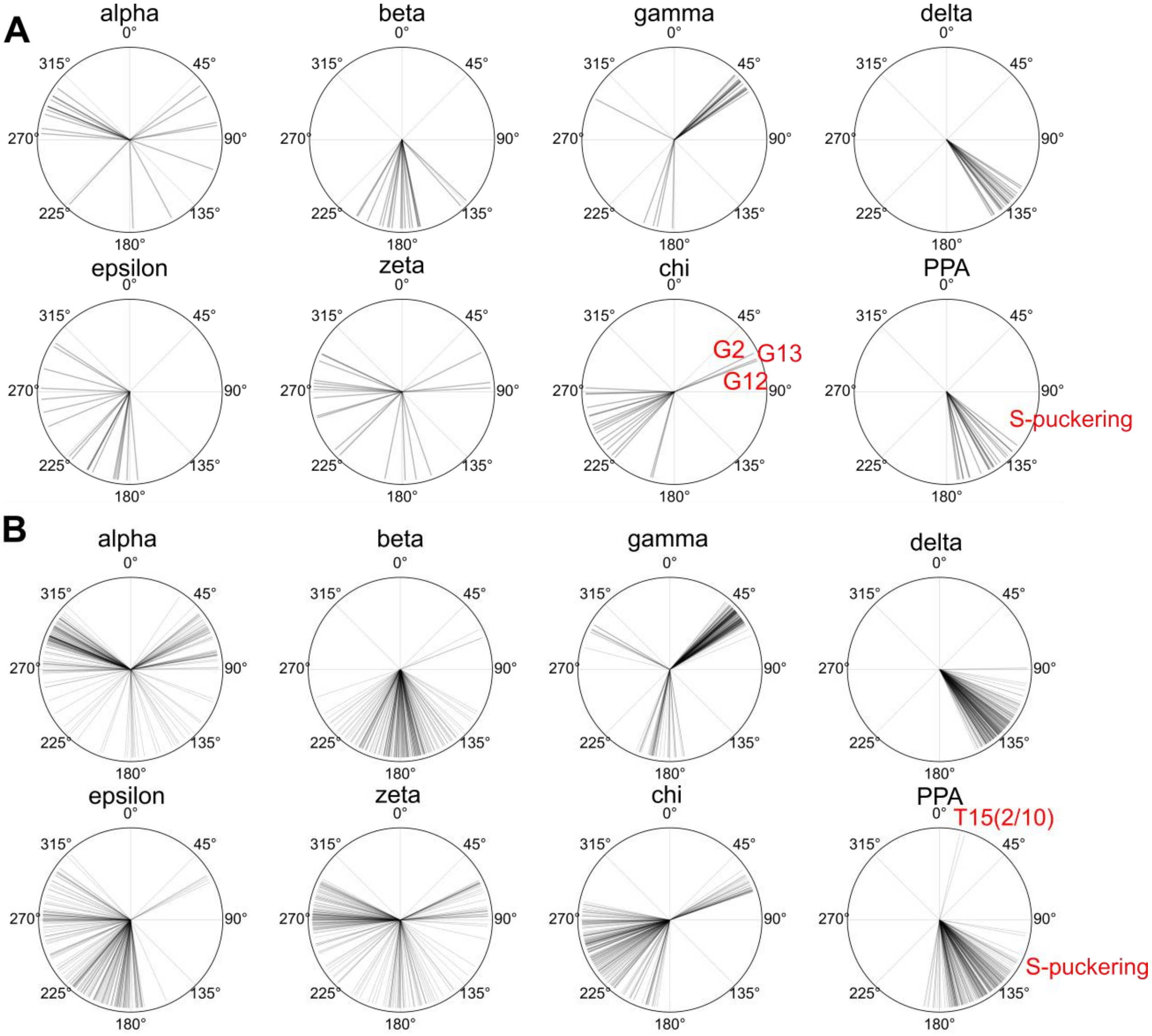


**Figure S32.** Conformational wheel describing the exocyclic and glycosidic torsion angles, as well as the pseudorotation phase angle (PPA) of the StrNBC (A) lowest-energy structure and (B) structural ensemble of ten lowest-energy structures. In (A), *Syn* G2, G12, and G13 glycosidic torsion angles are highlighted. In (B), outliers for the sugar puckering (T15 in north in 2/10 structures) are annotated.

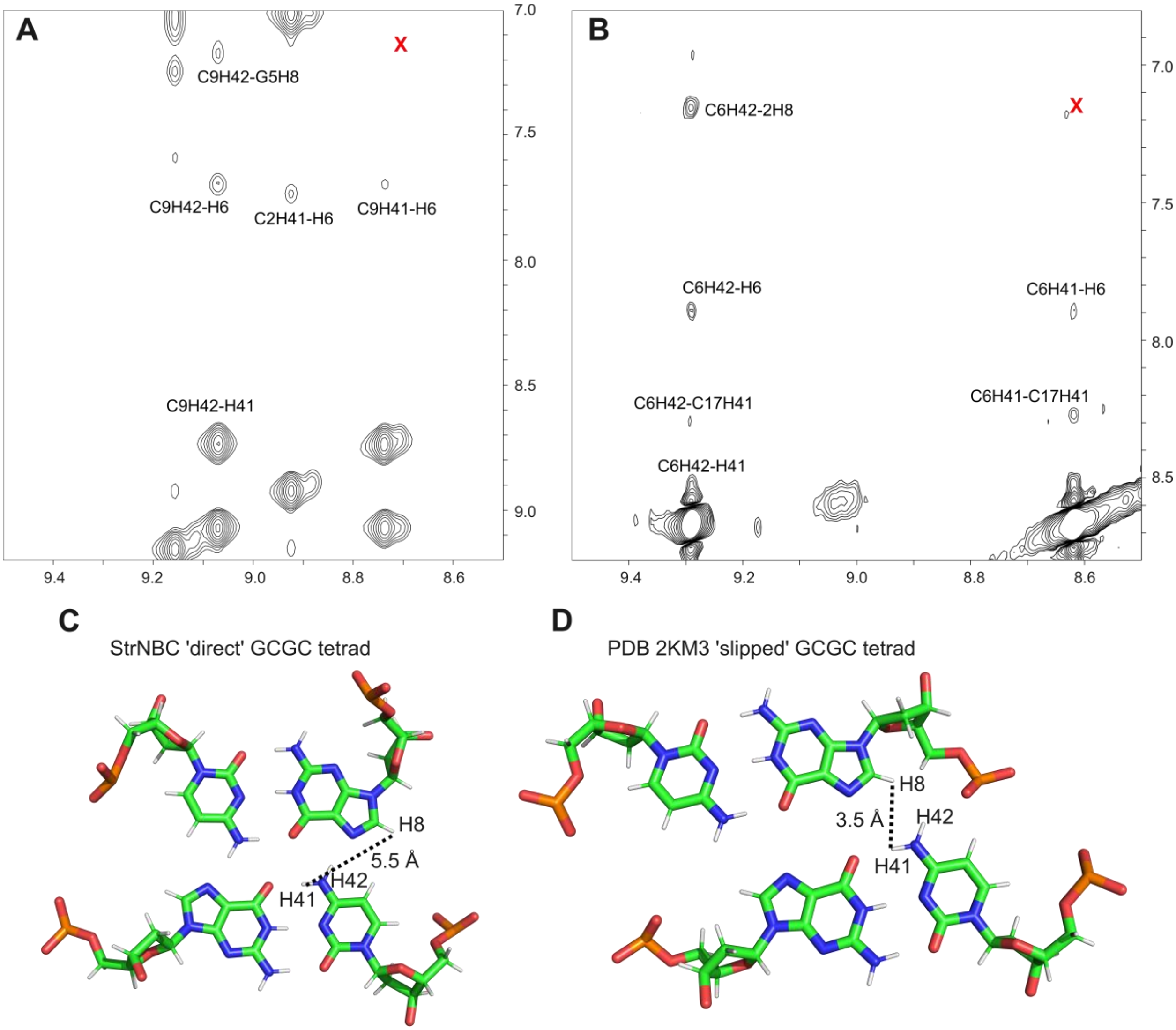


**Figure S33.** Portions of NOESY spectrum for (A) CBA0mod (250 ms mixing time, 1.8 mM strand concentration, 298 K) and (B) StrNBC (150 ms mixing time, 2.3 mM strand concentration, 303 K), highlighting NOE contacts between the C amino protons to the G-H8 within the G:C:G:C tetrad. Cross marks denote the absence (at this threshold level) of NOE cross peaks between unpaired G-H8 and C-H41, signifying the ‘direct’ G:C:G:C tetrad and not the slipped G:C:G:C tetrad alignment. (C & D) Direct (taken from our StrNBC NMR structure) and ‘slipped’ G:C:G:C tetrad (taken from PDB 2KM3) geometries (23). Distances between the unpaired C-H41 and G-H8 in the two alignments are highlighted.

#### Unbiased MD analysis for CBA0mod lowest-energy structure

To assess the structural persistence of the CBA0mod aptamer in complex with codeine, an unrestrained all-atom 1 µs MD simulation was performed. RMSD and RMSF were used to follow the structural evolution along the trajectory. The all-atom RMSD of the DNA-ligand complex, calculated relative to the structure immediately after equilibration, fluctuated around 2-2.5 Å, with a maximum of approximately ~3.5 Å (**Figure S34A)**. The RMSF profile suggests that the flexibility is concentrated primarily in the first triplex base pair (T:A-A), 3’-overhang (3’TA), and the loop regions, especially the propeller and the TT loop within the triplex domain (**Figure S34B)**. This is consistent with overall structural persistence throughout the trajectory. Additionally, only one violation exceeding 0.5 Å was observed in the final minimized structure relative to the NMR restraints, indicating good agreement with the experimental restraints (**Figure S34C)**. Both $Na^+$ ions initially placed in the central cavity remained there during the simulation. However, their retention over the 1-µs simulation does not establish thermodynamic stability, as the escape of these ions may be limited by an energy barrier that was not overcome within the sampled timescale (**Figure S35)**.

In general, all residues adopt the glycosidic torsion angle pattern observed in NMR. G5, G14, and G15 are found consistently to be in *syn* throughout the trajectory. Notably, T8, the residue in the propeller loop, and T32 in the 3’-overhang, exhibited greater dynamics and transiently sampled *syn* conformations (**Figure S36)**. These transitions should be interpreted cautiously, as accurately capturing conformational dynamics of flexible regions may remain challenging even with the current force field. Additionally, the deoxyribose rings predominantly adopted south puckering, in line with the expected conformational preference observed in NMR. Transient transitions toward north puckering were also observed, particularly for adenine residues A13, A17, A21, and A33 (**Figure S37)**.

Using distance and angle criteria to identify hydrogen bonds, most hydrogen-bonding interactions associated with the NMR-observed base pairs were retained throughout the trajectory. These include the two G-tetrads, G:C:G:C tetrad, and the triplex domain. Of note, the 5’-terminal T1:A21 base pair did not satisfy these criteria, implying increased flexibility and fraying, as also suggested by the NMR spectral assignment (**Figure S38)**. Indeed, 5’-T1 can also be found under A21 to further minimize the system by creating π-π stacking interactions (**Figure S34C, final frame).** The codeine-DNA hydrogen bonds observed in the NMR structure (G28 amino – codeine O1 and codeine-OH – A17N3) were also predominantly maintained, although intermittent breaking and reformation were observed (**Figure S39)**. Overall, these analyses support the structural persistence of the NMR-derived CBA0mod:codeine model while highlighting local dynamics, especially in the loops and terminus regions.

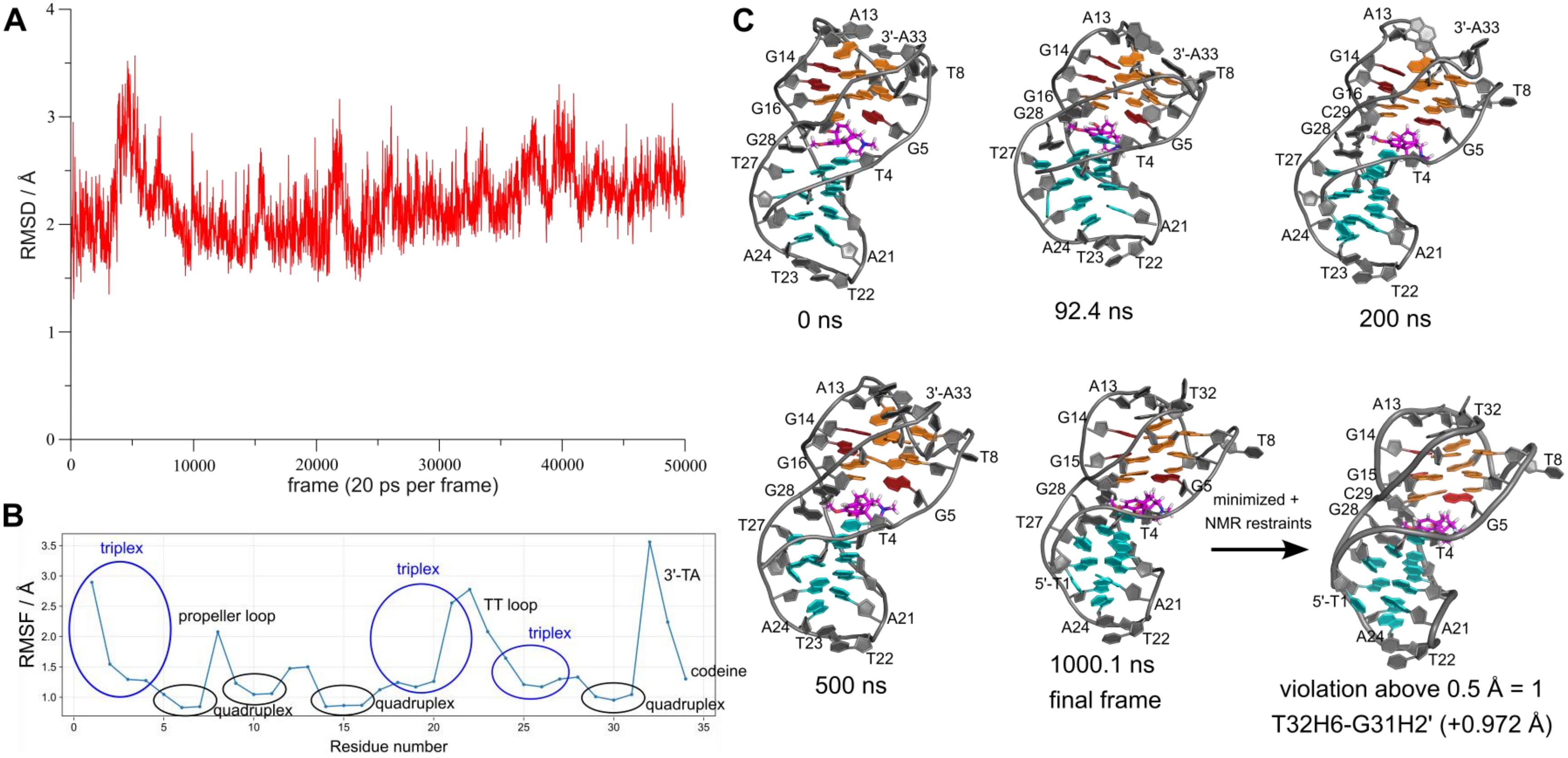


**Figure S34.** MD simulation of the lowest-energy CBA0mod:codeine complex structure. (A) All-atom root mean square deviation (RMSD, 10-step sampling, only DNA and ligand) versus simulation time (frame) using the initial state as the point of reference. (B) All-atom root mean square fluctuation (RMSF) of individual residues over the trajectory. (C) Selected models taken from several frames, with an additional model with minimization steps (500 steps of steepest descent and 500 steps of conjugate gradient algorithms with NMR distance restraints) from the unrestrained MD simulations. One distance violation above 0.5 Å is found and written.

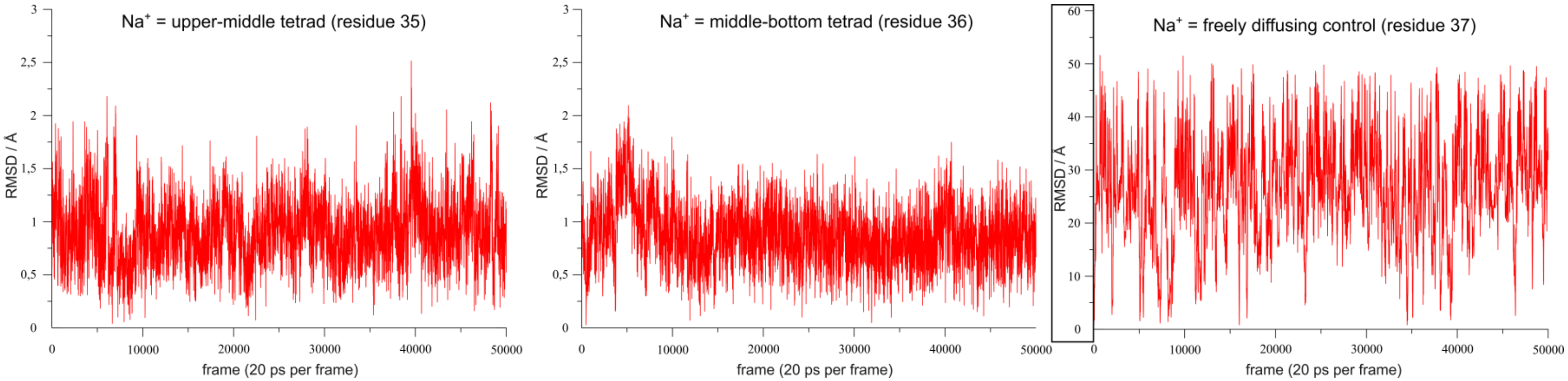


**Figure S35.** Positional RMSD of sodium ions (10-frame interval) versus simulation time (frame) using the initial state as the point of reference from the MD simulation of the lowest-energy CBA0mod:codeine complex structure. Analyses were focused on the two $Na^+$ ions that were initially placed in the central cavity between adjacent tetrads, and a third freely diffusing $Na^+$ ion as a control.

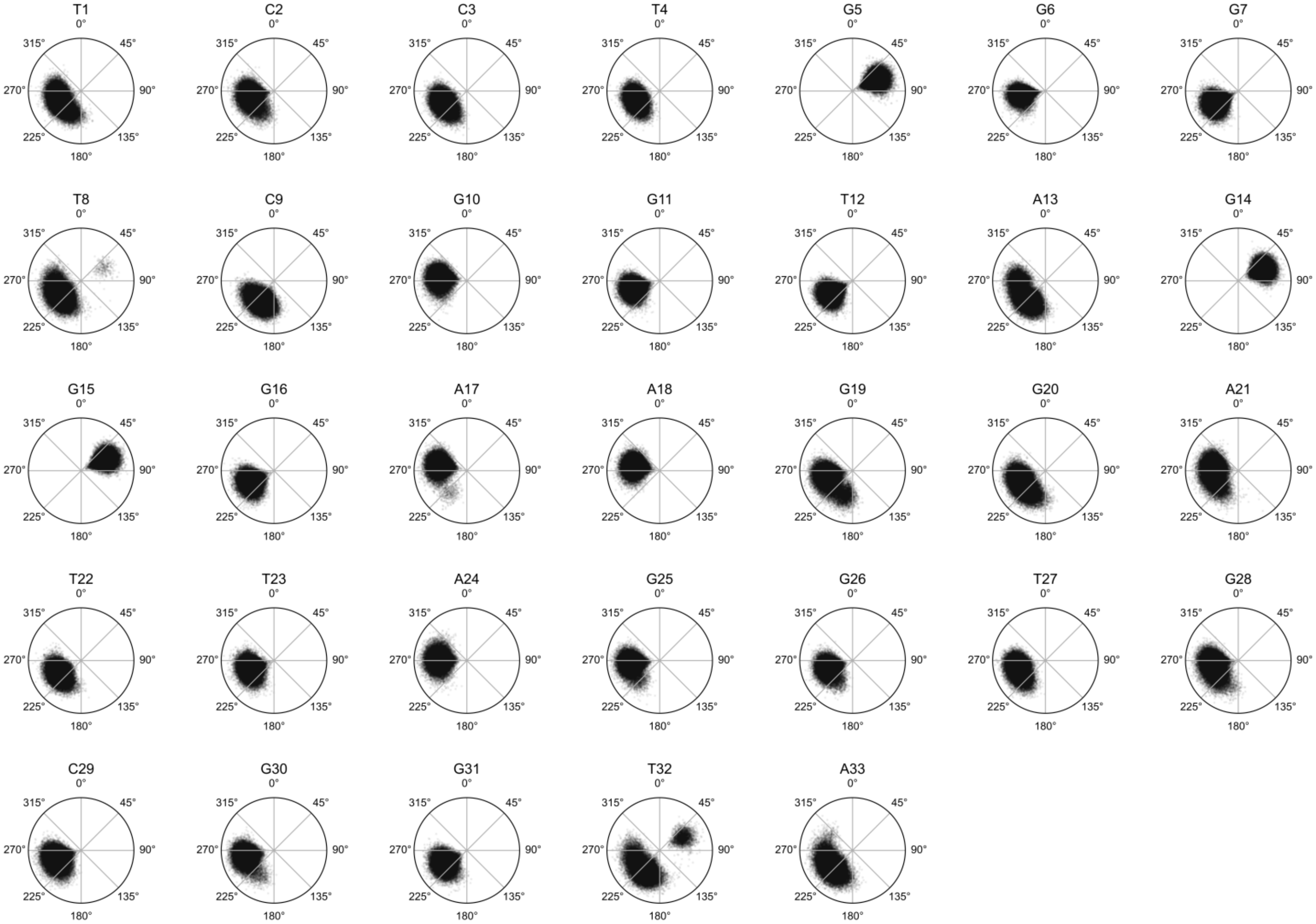


**Figure S36.** Distribution of the glycosidic torsion angles of each residue of the DNA over the MD trajectory from a 1 µs MD simulation for the CBA0mod:codeine lowest-energy structure.

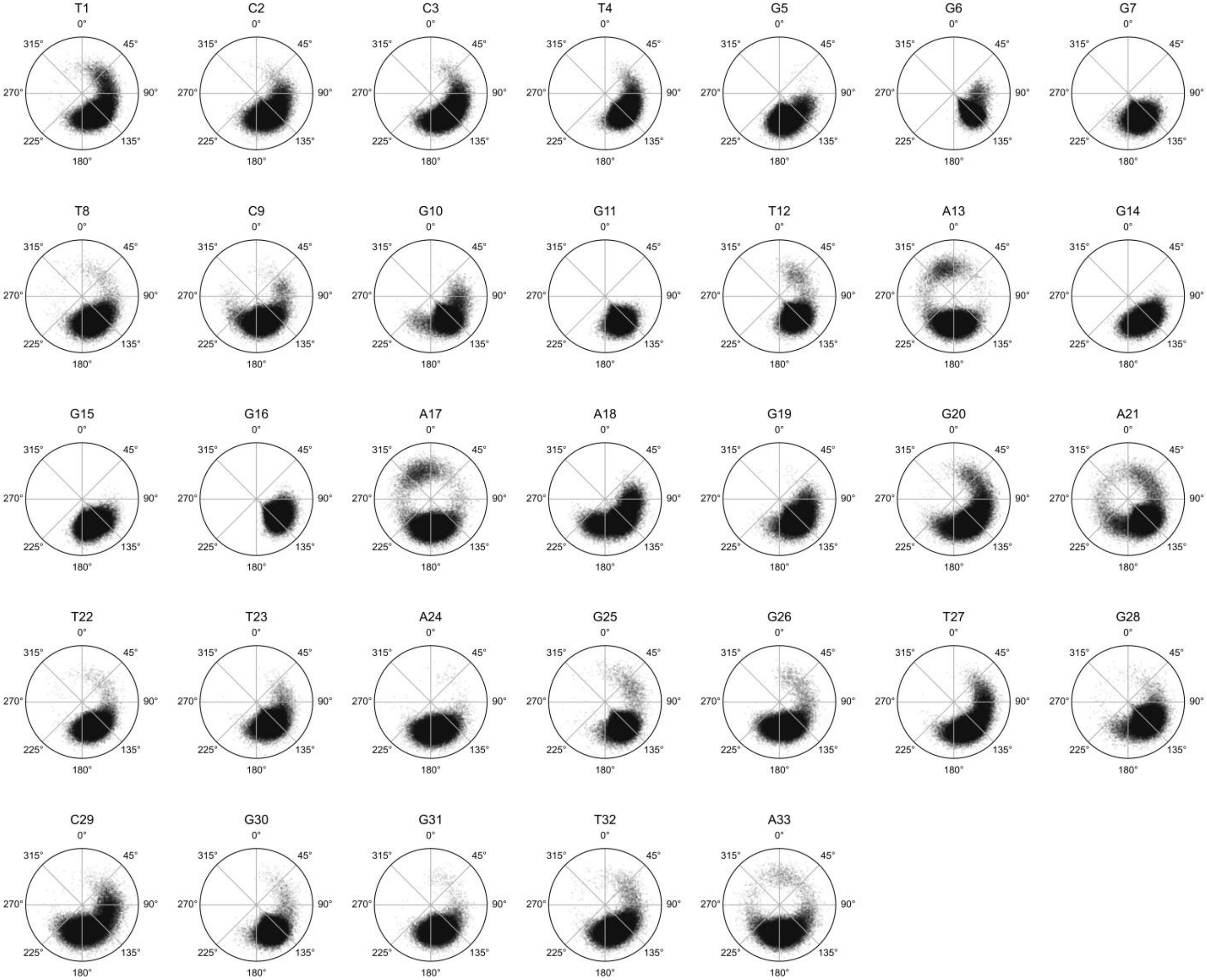


**Figure S37.** Distribution of the pseudorotation phase angle of each residue of the DNA to describe the sugar pucker of the deoxyribose over the MD trajectory from a 1 µs MD simulation for the CBA0mod:codeine lowest-energy structure.

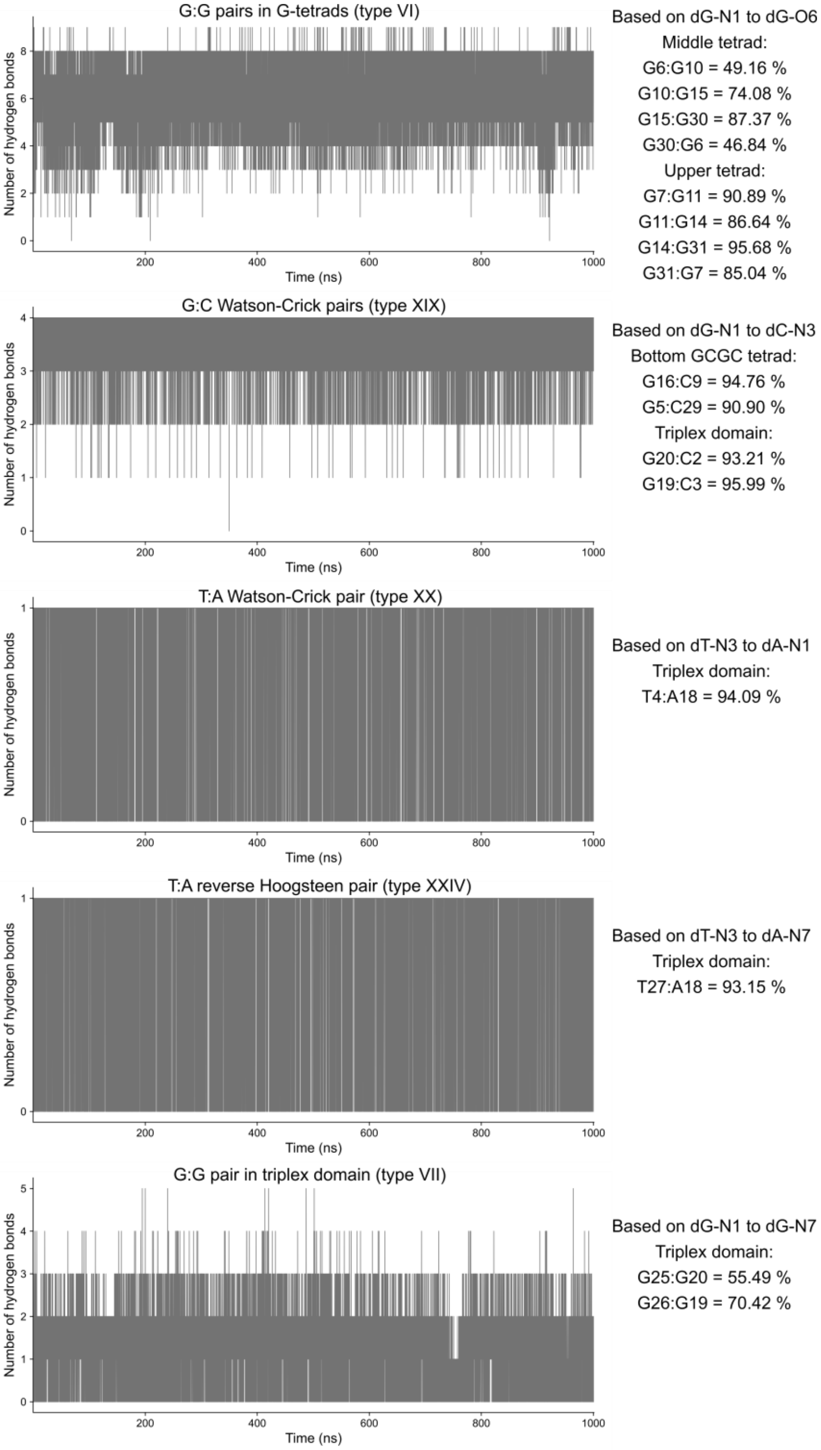


**Figure S38.** Time evolution and the number and occupancy rate of base pairs during the 1 µs MD simulation of the CBA0mod:codeine complex lowest-energy NMR structure. Except for the hydrogen-bond analysis cutoff involving the G-tetrad (3.5 Å and 40 °), the hydrogen-bond distance and angle cutoffs were 3.5 Å and 30 °. Due to the nature of the cutoff, transient interactions involving neighboring residues may also be detected. Occupancy percentages, therefore, are reported only for the principal base pairs in the NMR structure.

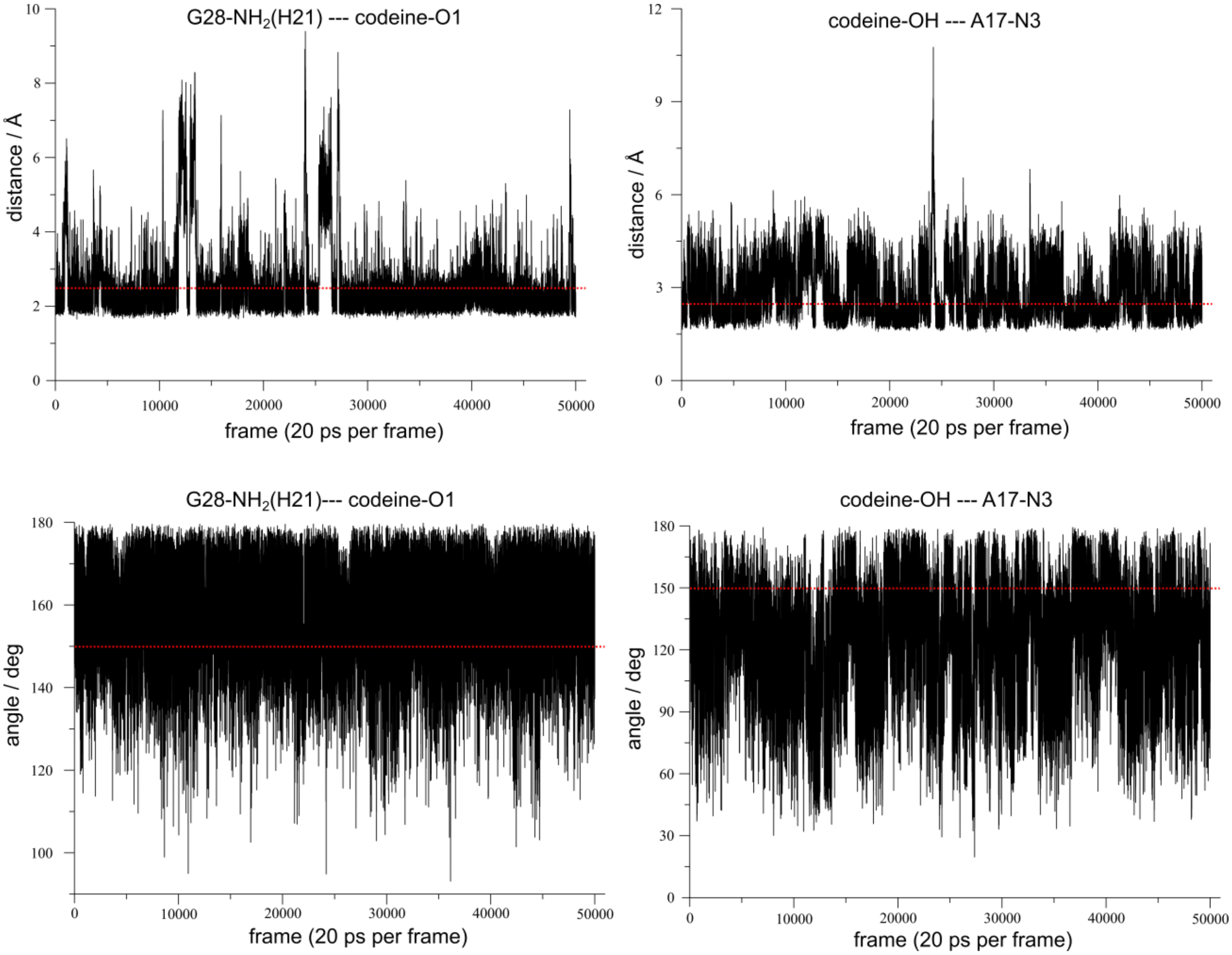


**Figure S39.** Codeine-DNA hydrogen bond analysis during the 1 μs MD simulation, showing the time evolution of hydrogen-bond distances and donor-H-acceptor angles. Cutoffs for distance and angle (2.5 Å and 150 °) are highlighted with red lines.

#### Unbiased MD simulation of the lowest-energy NMR structure of StrNBC

Similarly, an unrestrained all-atom 1 µs MD simulation was performed to assess the structural persistence of StrNBC. RMSD and RMSF were used to follow the structural evolution along the trajectory. The RMSD of StrNBC, calculated relative to the structure immediately after equilibration, fluctuated around 3 Å (**Figure S40A)**. The RMSF profile similarly suggests higher flexibility at the 5’-C1, T15 of the final lateral loop, and the 3’-A20. Otherwise, the RMSF values for the tetrad core are below 1 Å (**Figure S40B)**, indicating the structural persistence of the quadruplex. Indeed, 6 violations above 0.5 Å were observed in the final minimized structure relative to the NMR restraints (**Figure S40C)**, all involving loop residues. These deviations can be attributed to the structural flexibility of the loop regions. When looking at the minimized structure of the final frame, C10 in the TCA lateral loop is positioned within the groove rather than in a stacked arrangement as observed in the starting structure. T15, which is also stacked beneath the tetrad in the NMR structure, is displaced out of the tetrad plane. Similarly, 3’-terminal A20 is also positioned within the groove rather than above the 3’-tetrad (**Figure S40C)**. As in the CBA0mod MD simulation, the positioning RMSD analysis indicates that both $Na^+$ ions initially placed in the central cavity retained their positions during the simulation (**Figure S41)**.

Generally, most residues displayed glycosidic torsion-angle behavior consistent with the NMR-derived assignments, with G2, G7, and G8 in the tetrad core found consistently to be in *syn* throughout the trajectory. Transient *syn* conformations were sampled by the terminal 5’-C1, A11 of the lateral loop, and 3’-A20 (**Figure S42**). Notably, *syn* conformations were sampled more frequently by A20 than suggested by its NMR-derived assignment. Again, the deoxyribose rings predominantly adopted south puckering, in line with the expected conformational preference observed in NMR. Interestingly, residues in the TCA lateral loop (T9 and A11) also seemed to sample east puckering. Nonetheless, transient transitions toward north puckering were also observed (**Figure S43),** as in the CBA0mod MD simulation.

Finally, most hydrogen-bonding interactions associated with the NMR-observed base pairs in the quadruplex domain (the two G-tetrads and the G:C:G:C tetrad) were retained throughout the trajectory (**Figure S44**). Despite greater flexibility of the loop and terminal regions, the overall structure and especially the quadruplex core maintained their overall structural organization over the 1 µs simulation.

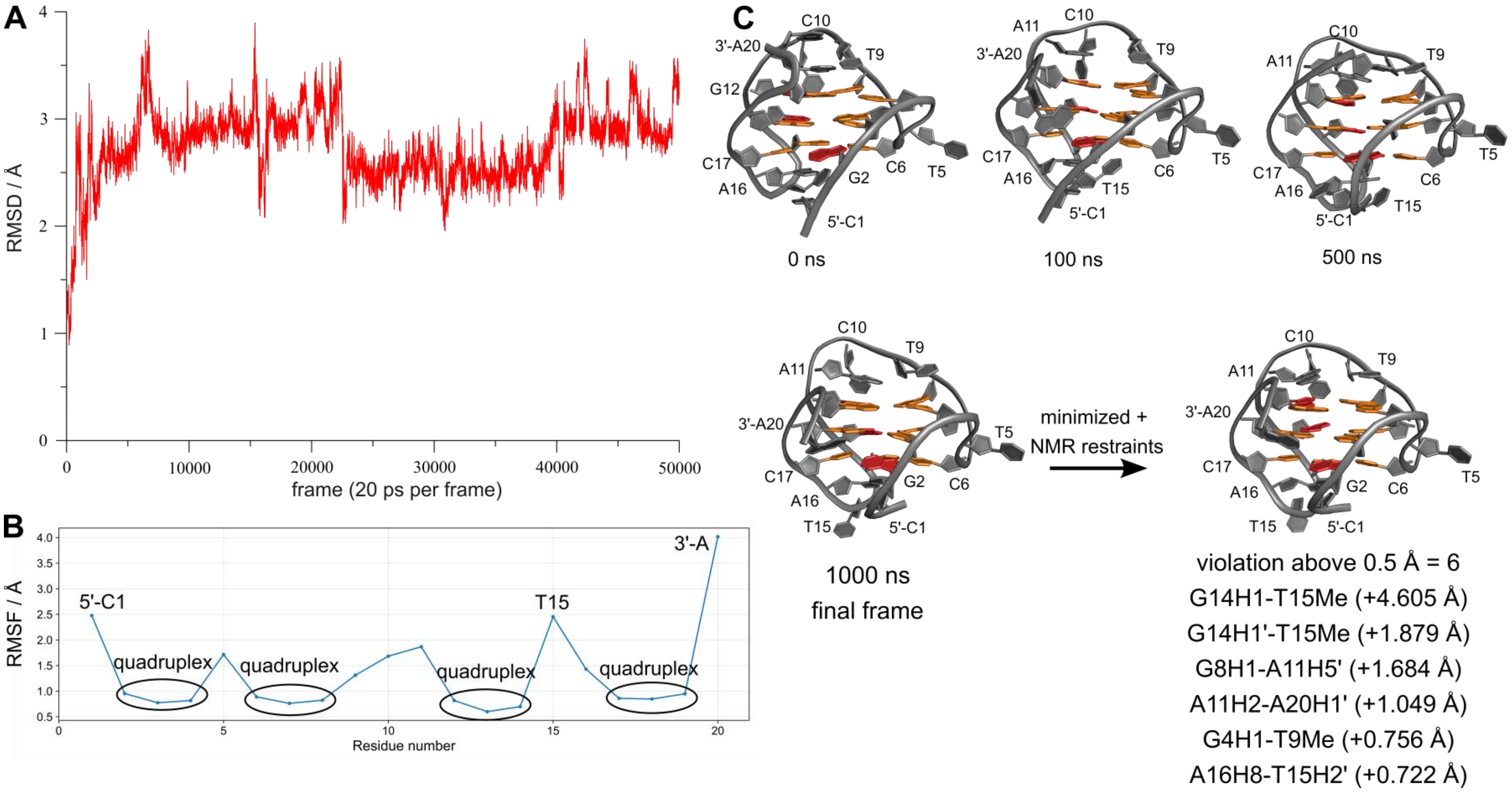


**Figure S40.** MD simulation of the lowest-energy StrNBC, pG4-H1 NMR structure. (A) All-atom root mean square deviation (RMSD, 10-step sampling, only DNA and ligand) versus simulation time (frame) using the initial state as the point of reference. (B) All-atom root mean square fluctuation (RMSF) of individual residues over the trajectory. (C) Selected models taken from several frames, with an additional model with minimization steps (500 steps of steepest descent and 500 steps of conjugate gradient algorithms with NMR distance restraints) from the unrestrained MD simulations. One distance violation above 0.5 Å is written.

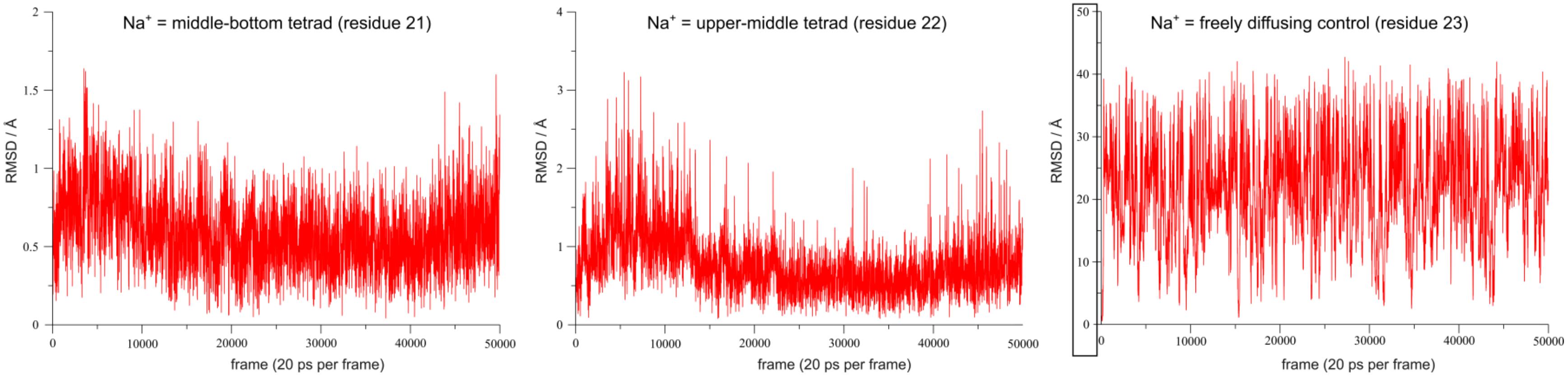


**Figure S41.** Positional RMSD of sodium ions (10-frame interval) versus simulation time (frame) using the initial state as the point of reference from the MD simulation of the lowest-energy StrNBC complex structure. Analyses were focused on the two $Na^+$ ions that were initially placed in the central cavity between adjacent tetrads, and a third freely diffusing $Na^+$ ion as a control

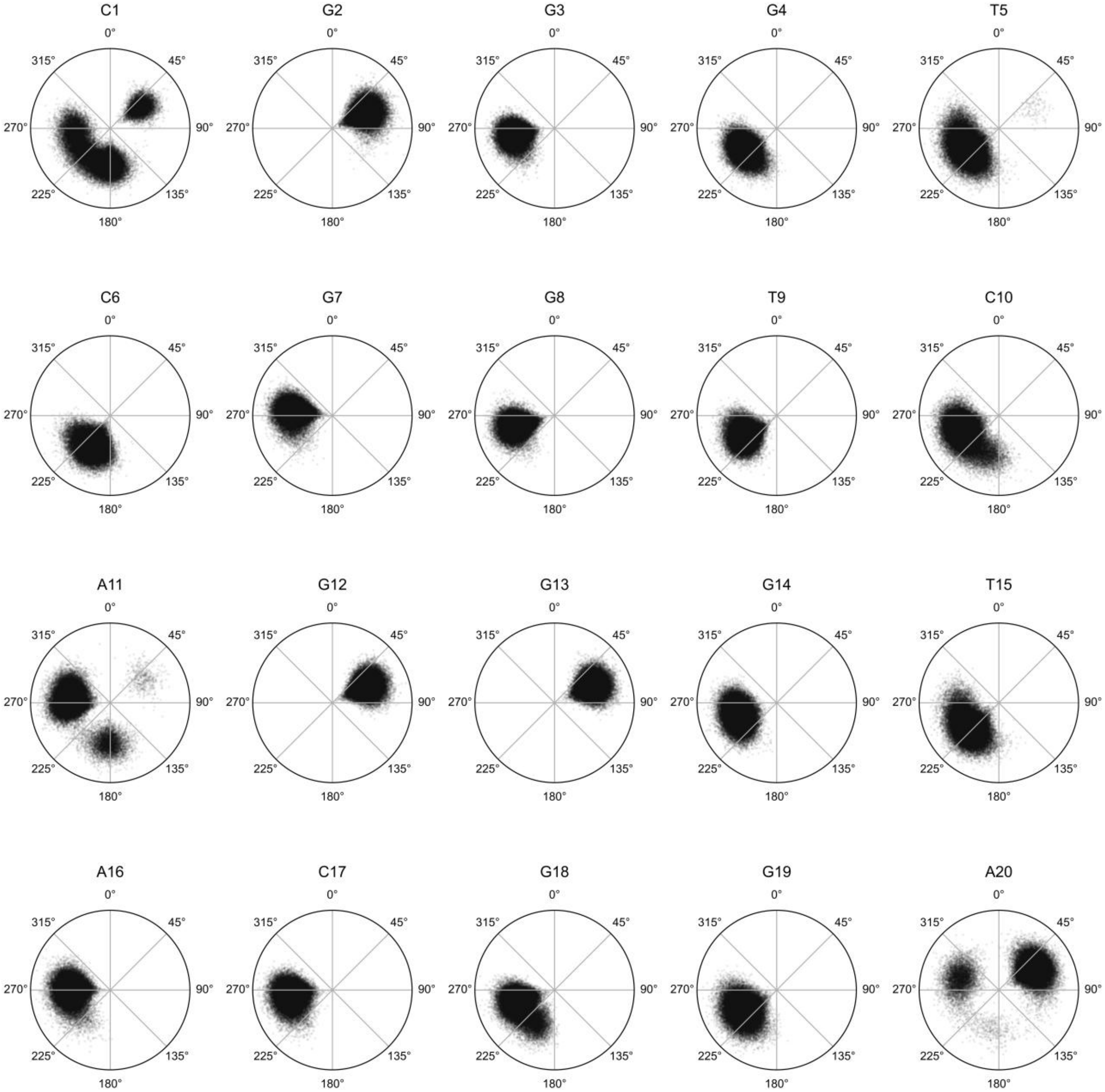


**Figure S42.** Distribution of the glycosidic torsion angles of each residue of the DNA over the MD trajectory from a 1 μs MD simulation for the StrNBC lowest-energy structure.

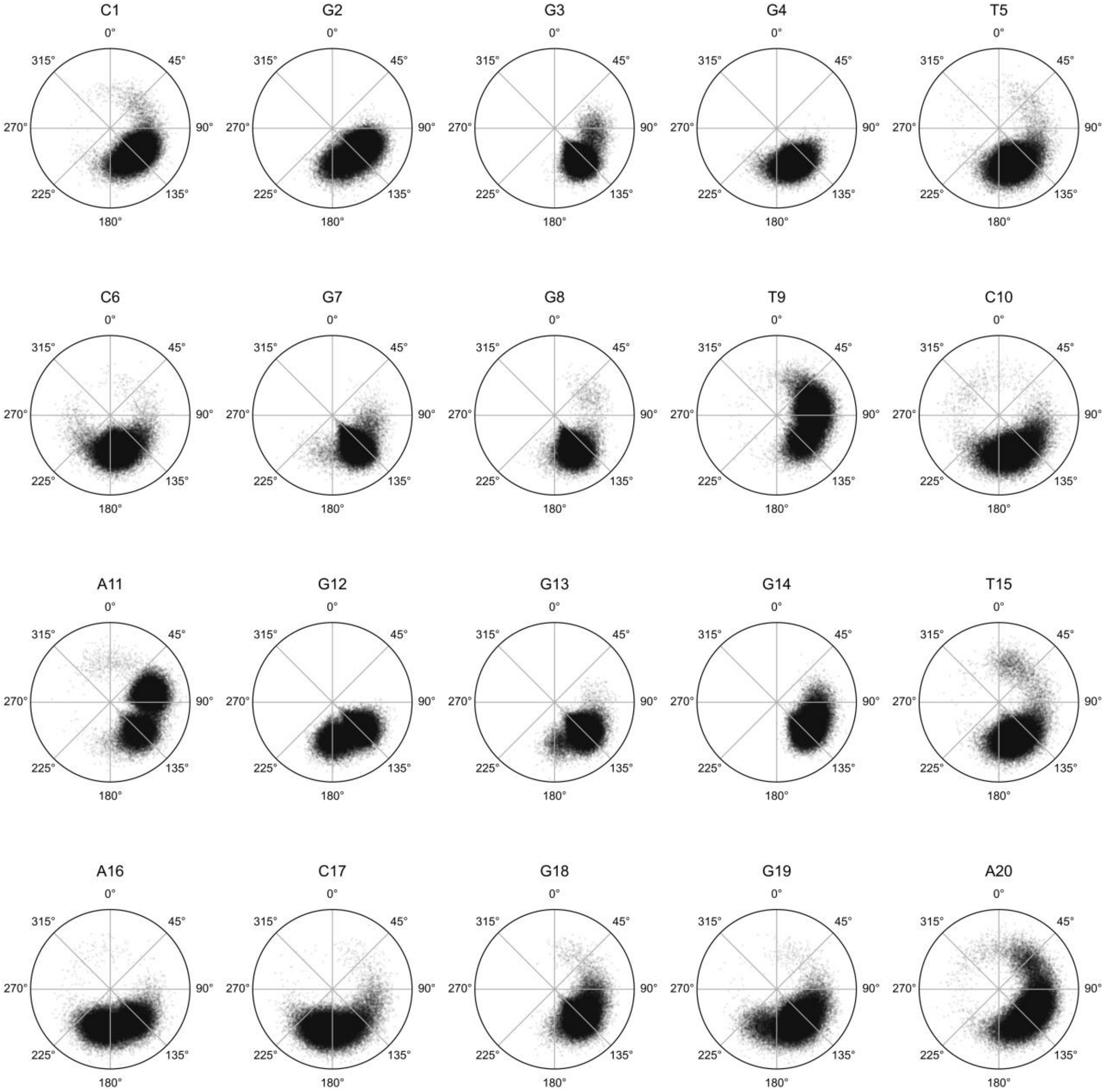


**Figure S43.** Distribution of the pseudorotation phase angle of each residue of the DNA to describe the sugar pucker of the deoxyribose over the MD trajectory from a 1 µs MD simulation for the StrNBC lowest-energy structure.

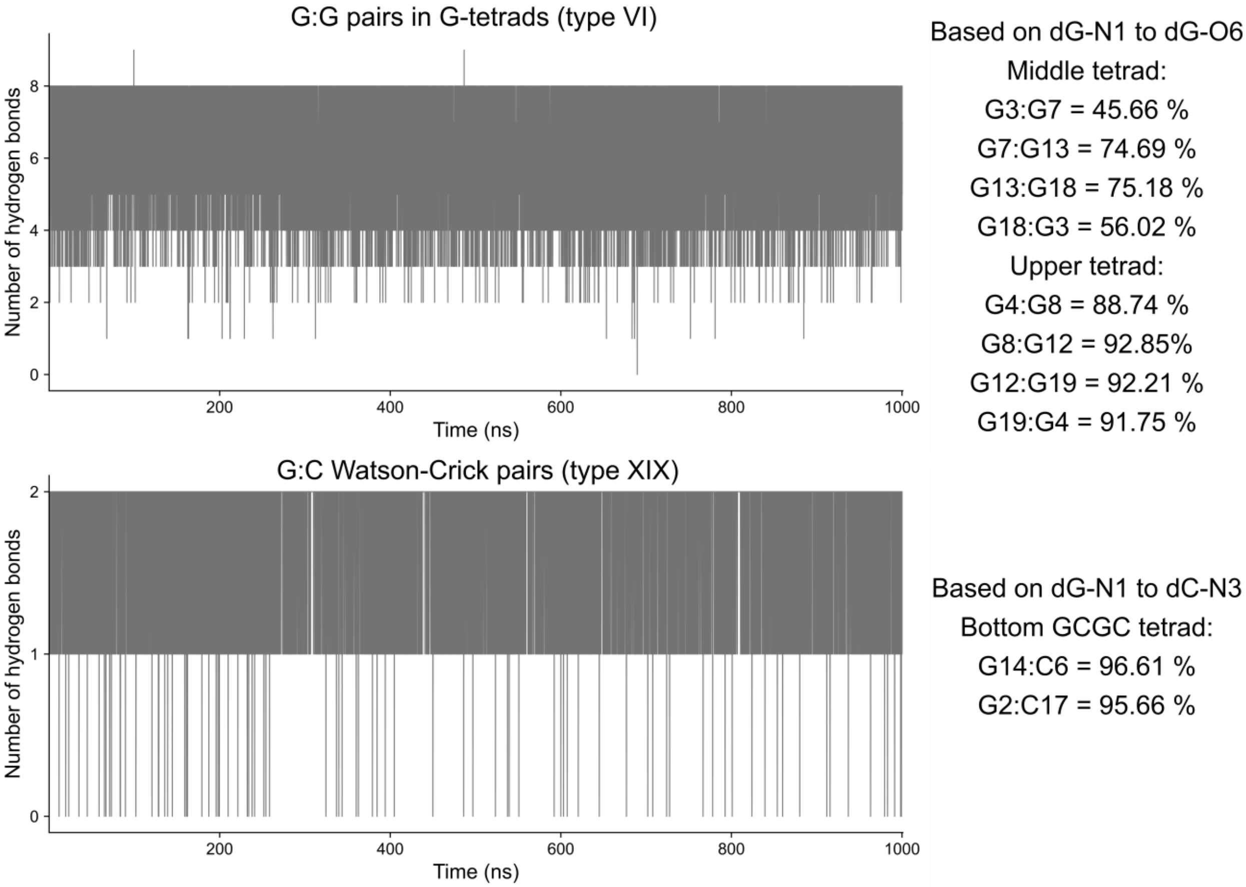


**Figure S44.** Time evolution and the number and occupancy rate of base pairs during the 1 µs MD simulation of the StrNBC lowest-energy NMR structure. The hydrogen-bond analysis cutoff involving the G-tetrad (3.5 Å and 40 °), while the distance and angle cutoffs for the G:C Watson-Crick base pairs were set to 3.5 Å and 30 °. Due to the nature of the cutoff, transient interactions involving neighboring residues may also be detected. Occupancy percentages, therefore, are reported only for the principal base pairs in the NMR structure.

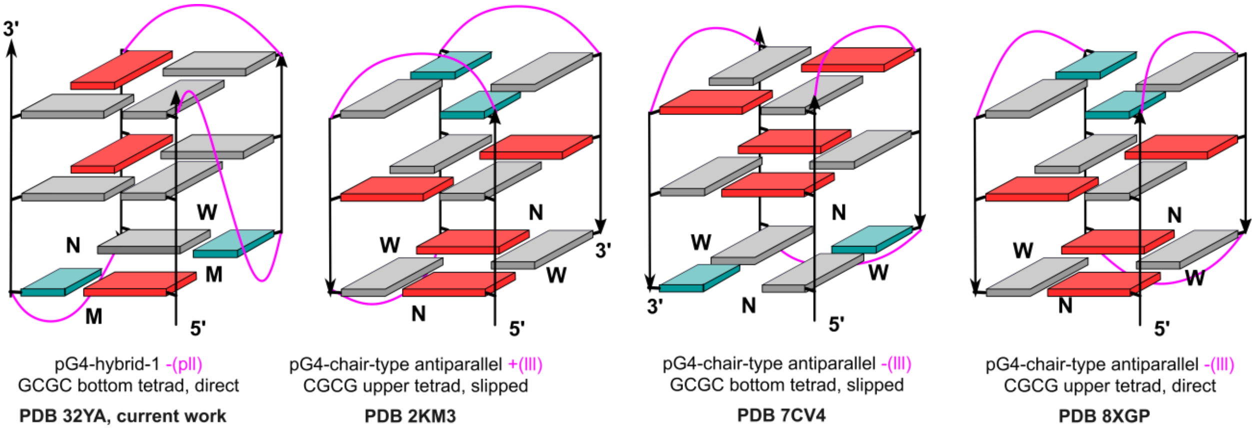


**Figure S45.** Schematic overview of currently reported monomolecular pseudo-G4 structures with distinct loop progression and tetrad arrangements. Loops are depicted in magenta line. Grey, red, and blue boxes denote *anti*-dG, *syn*-dG, and dC residues (23–25). W, M, and N signify wide, medium, and narrow grooves of the G-tetrad. Here, ‘direct’ and ‘slipped’ G:C:G:C tetrad arrangements are not differentiated in the depiction but are mentioned. + and – denote clockwise and counterclockwise loop progression. Thus –(pll) means a loop progression of propeller, lateral, and lateral loops in the counterclockwise direction, whereas +(lll) means all lateral loops progressing in the clockwise direction.

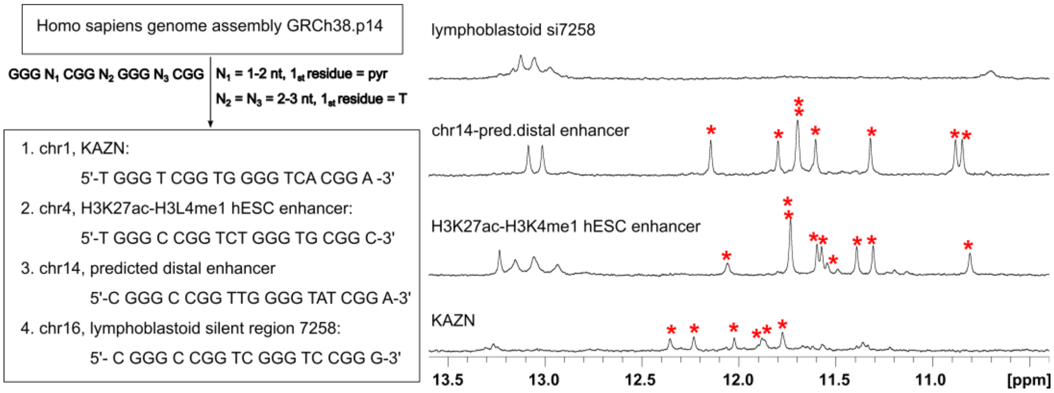


**Figure S46.** Flowchart of the search protocols used to derive the putative pG4-H1 forming sequences in the human genome and 1D 1D $^1H$ NMR spectra focusing on the imino proton spectral region of the 4 selected sequences (0.2 mM strand concentration) dissolved in 20 mM NaPi buffer + 90 mM NaCl pH 7.0 with 10% $D_2O$ at 30 $^oC$.

#### Logic to do a search for a putative pG4-H1-forming sequence

(i) GGG $N_1$ CGG $N_2$ GGG $N_3$ CGG, where $N_1$ was restricted to 1-2 nt, with the first residue being only A, T, or C, while $N_2$ and $N_3$ were restricted to 2-3 nt, where the first residue of the loop is prohibited from being a G to reduce G4 folding propensity. These criteria yield 254 genomic matches.

(ii) GGG $N_1$ CGG $N_2$ GGG $N_3$ CGG with a stricter loop requirement where $N_1$ was restricted to 1-2 nt with the first residue limited to pyrimidines (T or C) while $N_2$ and $N_3$ were restricted to 2-3 nt with T enforced as the first residue of the loops. Under these constraints, 4 genomic hits were identified. Including 1-nt 5’ and 3’ overhangs, the sequences can be seen in **Figure S46**.

#### NMR analysis

As CD and TDS measurements alone are insufficient to distinguish pG4 folding from that of the canonical G4, 1D $^1H$ NMR experiments were used as a rapid screen to evaluate the formation of pG4-compatible structures. Among the 4 tested sequences, only one sequence (a predicted distal enhancer in chr14) showed a decisive characteristic pG4-H1 imino proton fingerprint, consisting of 8 imino proton resonances in the non-canonical region and two peaks at around ~13 ppm corresponding to Watson-Crick base pairs (**Figure S46**). The KAZN sequence produced weak and broadened imino proton resonances. The H3K27ac/H3K4me1-marked enhancer sequences, however, exhibited multiple sets of imino proton resonances, including 4 Watson-Crick imino signals together with approximately 8-9 iminos in the non-canonical region, suggesting the coexistence of competing folded species (**Figure S46**). Although the formation of a pG4-like structure cannot be excluded, the spectra are not sufficiently resolved to permit an unambiguous conclusion. Finally, the si7258 sequence lacked detectable non-canonical imino proton resonances and showed predominantly Watson-Crick imino signals, indicating the absence of a stable pG4-like structure under the tested condition.

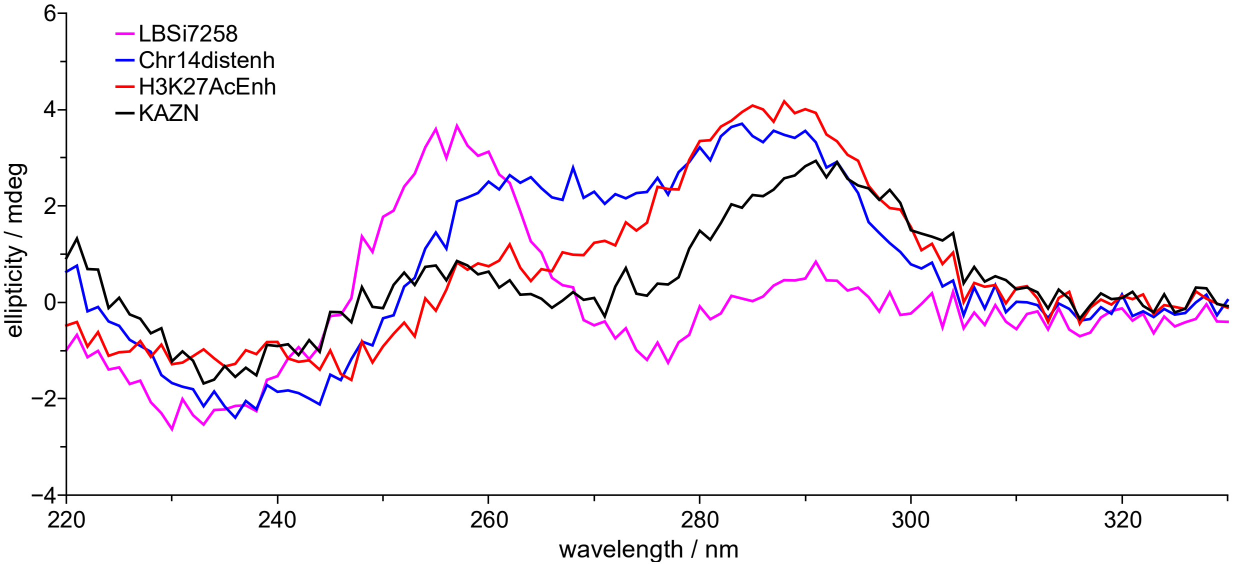


**Figure S47.** CD spectra of the four pG4-H1 candidate sequences selected from the human genome (20 µM strand concentration) at 25 $^{o}C$ in 20 mM sodium phosphate buffer + 90 mM NaCl, pH 7.0.

#### Analyses of the CD spectra

The chr14 distal enhancer displays the characteristic CD profile resembling a (3+1) hybrid G4 topology (**Figure S47**), whereas the KAZN and H3K27ac/H3K4me1-marked enhancer sequences show less diagnostic spectra, retaining the positive band near 295 nm and negative band around 240 nm but exhibiting only a weak positive signal at 260 nm, consistent with conformational heterogeneity. In contrast, the CD spectrum of si7258 is different from the expected pG4-H1 profile, showing a dominant positive band at 257 nm (**Figure S47**).

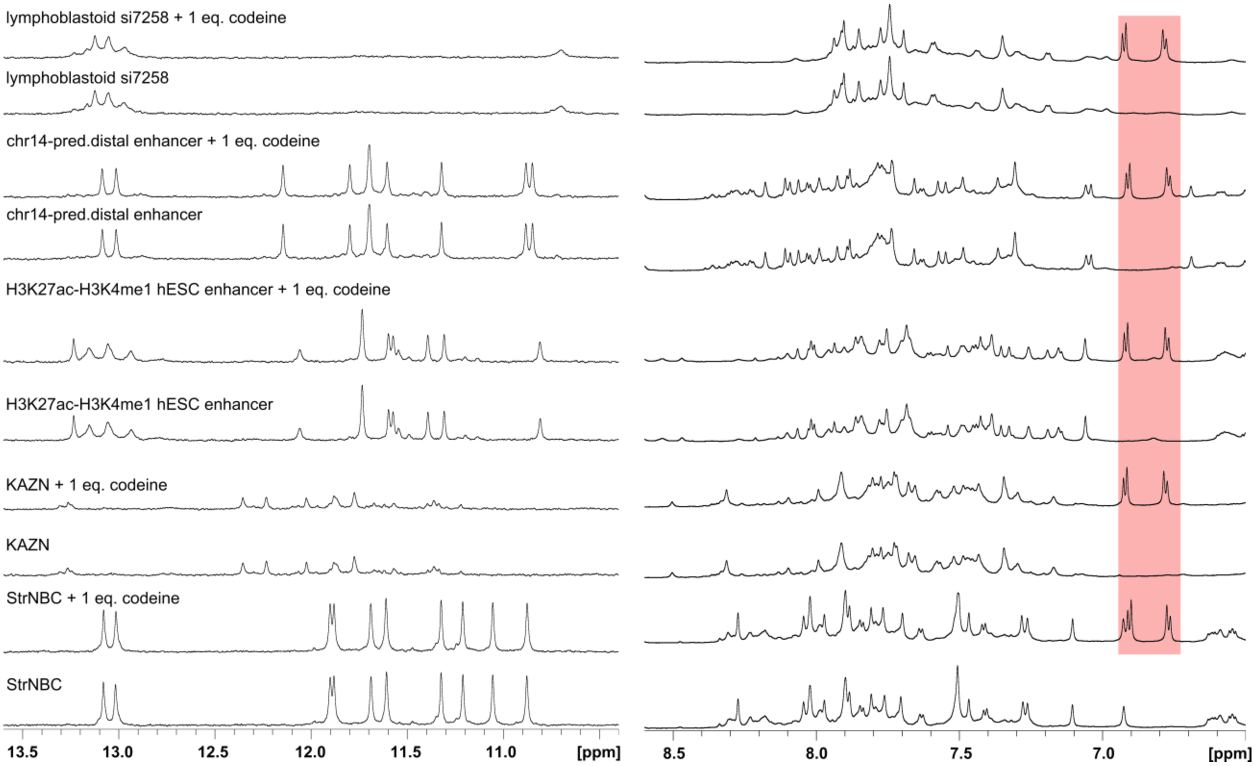


**Figure S48.** 1D $^1H$ NMR spectra of StrNBC and the putative pG4-H1 forming sequences selected from the human genome (0.2 mM strand concentration) in the absence and with 1 eq. addition of codeine, highlighting the imino proton spectral region. Red box signifies the observation of the unbound codeine aromatic proton resonances. Spectra were recorded at 298 K in a 110Na buffer system with a 90% buffer/10% $D_2O$ solvent system + 0.44% ($^v/_v$) 5 mM DSS-$d_6$.
